# Systems immunology reveals cellular and molecular remodeling of the circulating interactome in inflammatory bowel disease

**DOI:** 10.64898/2026.12.24.776661

**Authors:** Jorge Canas, Yuxi Zhou, Jiayu Ye, Theresa Boye, Jacqueline Hoang, Raoul S. Sojwal, Touran Fardeen, Ole Haagen Nielsen, Sidhartha R. Sinha, Stephan Rogalla, Francis Farraye, Yuting Huang, Dilhana Badurdeen, Kathryn Peterson, John Gubatan

## Abstract

Circulating interactome profiling offers a systems view of inflammatory bowel disease. We profiled cell–cell and ligand–receptor relationships across 634,360 single-cell blood transcriptomes from 244 participants: 87 with ulcerative colitis (UC), 127 with Crohn’s disease (CD) and 30 controls. Downstream transcription-factor and gene-network analyses linked interactome scores to regulatory programs. Both diagnoses showed lower selected myeloid-linked scores, higher B-to-T scores and higher monocyte-to-B ST6GAL1–CD22 scores. Active versus noninflamed UC showed higher monocyte S100A8–CD36, S100A12–CD36 and S100A8–TLR4 scores, whereas active CD showed lower monocyte-to-NK IL15–IL2RB and higher monocyte-to-T HMGB1–CXCR4 scores. Inflammation during treatment (non-response) implicated recruitment with anti-TNF, regulatory responsiveness with vedolizumab, and adhesion and inhibitory recognition with ustekinumab. Cellular associations involved E2F4/SP1/MYC footprints and RNA-processing genes, whereas molecular associations involved HIF1A/FOXO footprints, TXNIP and GADD45A. Models added diagnostic information beyond demographics and composition for cellular CD and molecular UC/CD comparisons. These findings prioritize mechanistic hypotheses and circulating signatures for prospective evaluation.

**Graphical abstract:** 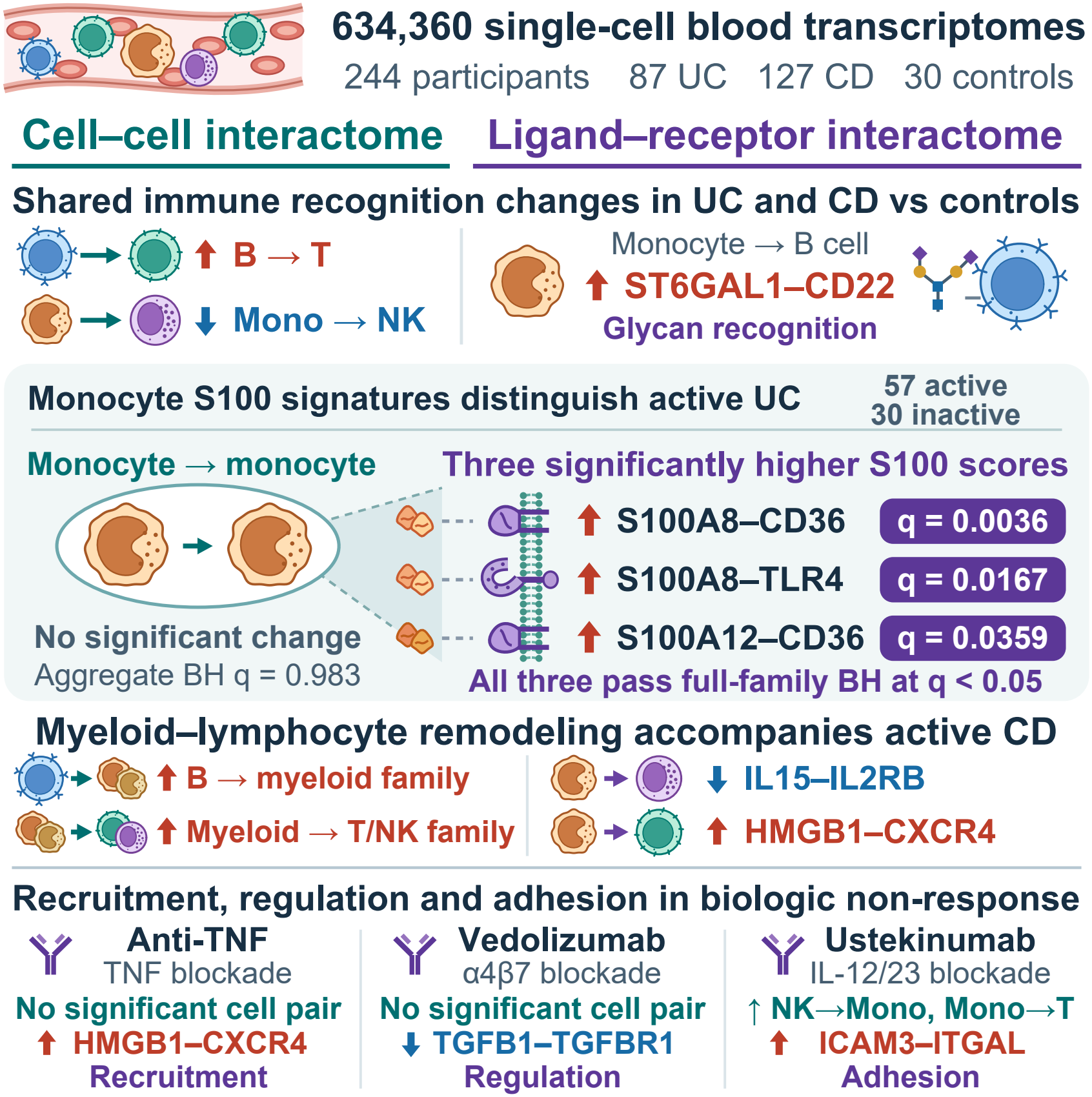

**Highlights:**

- Cell–cell and ligand–receptor interactomes reveal systemic immune remodeling in IBD
- Molecular interactomes implicate recognition, sensing and recruitment in IBD
- Interactome–regulatory associations connect immune relationships to gene networks
- Cellular CD and molecular UC/CD models add information beyond composition

**In brief:** Canas, Zhou et al. profile cell–cell and ligand–receptor interactomes to reveal systemic immune remodeling across inflammatory bowel disease diagnosis, inflammation and biologic therapy non-response. Integrating interactome relationships with downstream regulatory networks and patient-level modeling provides a systems view of circulating immunity and prioritizes mechanistic hypotheses and candidate blood-based signatures.

## Introduction

Systemic immune dysregulation in inflammatory bowel disease (IBD) involves how immune populations recognize, recruit and regulate one another. Single-cell transcriptomics has resolved changes in cell abundance, activation states and intracellular programs, but those measurements alone do not establish how relationships among populations vary across clinical states. A systems immunology approach connects population relationships with their molecular components and the transcriptional states of receiving cells. For circulating immunity, the unresolved question is whether diagnosis, active inflammation and persistent inflammation during biologic treatment are accompanied by selective changes in these relationships and whether the resulting representations contain clinically informative variation.

Transcriptome-based interactome analysis provides complementary ways to examine this organization. Cell–cell scores summarize expression-based interaction potential between sender and receiver populations. Ligand–receptor scores retain specific molecular identities within each population pair, allowing recognition, recruitment, adhesion and regulatory contexts to be examined separately. Cellular aggregates and molecular contexts are related representations of the same expression measurements. They offer different resolutions rather than independent biological layers. Computational frameworks support comparisons of inferred communication across samples and integration with intracellular regulatory information.^1,2^ The remaining biological challenge is to determine which clinical associations are apparent at each resolution and how they relate to receiver states. Transcript-derived scores and regulatory associations can prioritize mechanistic hypotheses, while functional signaling requires direct experimental assessment.

We hypothesized that IBD clinical states are associated with selective changes in population-pair scores and their constituent molecular contexts, and that selected scores covary with receiver transcriptional programs. Diagnosis asks which relationships distinguish established disease from controls. Within-disease inflammation asks which vary with current activity. Biologic therapy non-response asks which accompany persistent inflammation during treatment. We evaluated these questions separately in cell–cell and ligand–receptor space, then used patient-level models to assess clinical information beyond demographics and broad composition. This framework integrates complementary measurements without treating predictive performance as validation of an inferred mechanism.

We analyzed 634,360 single-cell peripheral blood transcriptomes from 244 participants, including 87 with ulcerative colitis, 127 with Crohn’s disease and 30 non-IBD controls. We combined patient-level interaction comparisons, receiver regulatory analyses and machine learning across diagnosis, inflammatory activity and individual or pooled biologic exposure. Biologic therapy non-response denotes the contemporaneous inflammatory phenotype during treatment. The study examines how cellular relationships and molecular contexts jointly inform systemic immune remodeling, with mechanistic hypotheses and candidate circulating signatures as outputs for subsequent testing.

## Results

### A patient-level framework links cellular relationships to molecular contexts

We analyzed 634,360 single-cell peripheral blood transcriptomes from 244 participants, including 87 with UC, 127 with CD and 30 non-IBD controls. Eight comparisons addressed diagnosis, inflammatory activity within each disease and biologic non-response, defined here as inflammation during individual or pooled treatment exposure. Cell–cell scores aggregated eligible molecular components within a sender–receiver population pair. Ligand–receptor scores retained the exact sender, receiver, ligand and receptor. These are related representations of the same transcriptomic measurements, rather than independent measurements of communication. Patients were the unit of inference, with comparison-specific eligibility and Benjamini–Hochberg (BH) adjustment across each complete family of eligible tests (q≤0.05). Cohort characteristics and primary cellular and molecular results are reported in Supplementary Figure S1 and Supplementary Tables S1–S4.

### Cell–cell interaction space

#### Diagnosis and inflammation identify selective myeloid and lymphocyte relationships

Both diagnoses showed predominantly lower myeloid-linked scores alongside selected higher B-to-T scores (Figure 1 and Supplementary Figure S2). Full-family BH identified 18 of 36 cellular routes in UC and 13 of 49 in CD. Monocyte-to-monocyte scores were lower in both diseases, including a CD score-scale effect of −0.170 (q=6.21×10⁻¹⁰, n=157). Fourteen UC and 12 CD discoveries retained same-direction BH support in raw and corrected RNA, termed paired support. This agreement indicates processing stability within the cohort. The pattern identifies selective changes in expression-based population relationships, without measuring global immune activation or communication flux.

**Figure 1.**
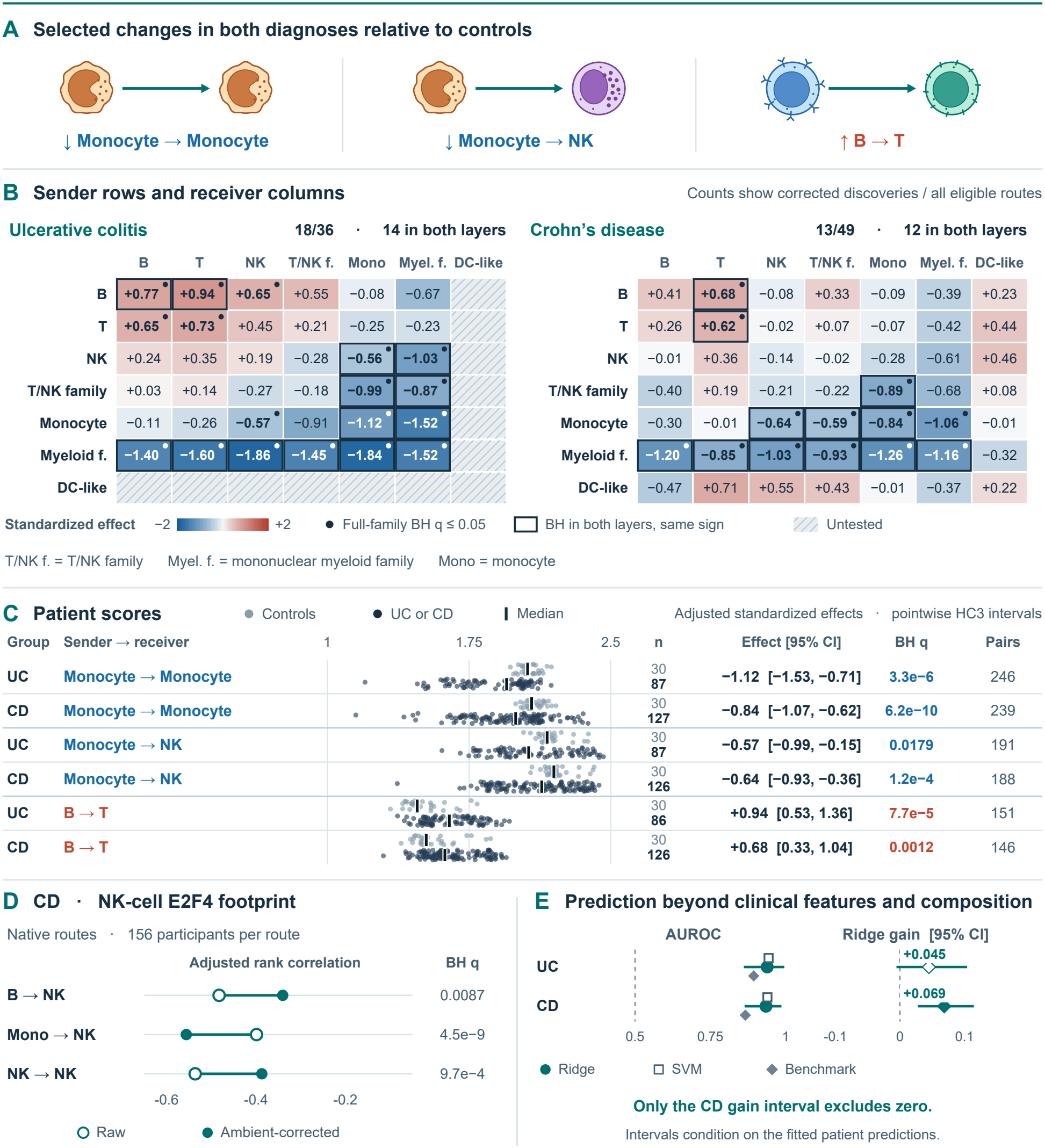
**Opposing changes in myeloid and B–T interaction scores in IBD** UC and CD share higher B-to-T and lower monocyte-to-NK interaction scores relative to controls. **(A)** Monocyte-to-monocyte and monocyte-to-NK scores decrease and B-to-T scores increase in both diagnoses. **(B)** Cellular scores differ from controls for 18 of 36 routes in UC and 13 of 49 in CD. Of these, 14 and 12, respectively, have paired support. **(C)** Patient distributions and adjusted effects with HC3 95% confidence intervals for the three routes in (A). **(D)** B-, monocyte- and NK-to-NK scores correlate inversely with the NK-cell E2F4 footprint in the CD comparison (n = 156 per route). Lines connect raw (open) and corrected (filled) estimates. **(E)** Nested classification performance and ridge ΔAUROC relative to the clinical and composition benchmark. See also Figures S3, S6 and S9.

**Figure 2.**
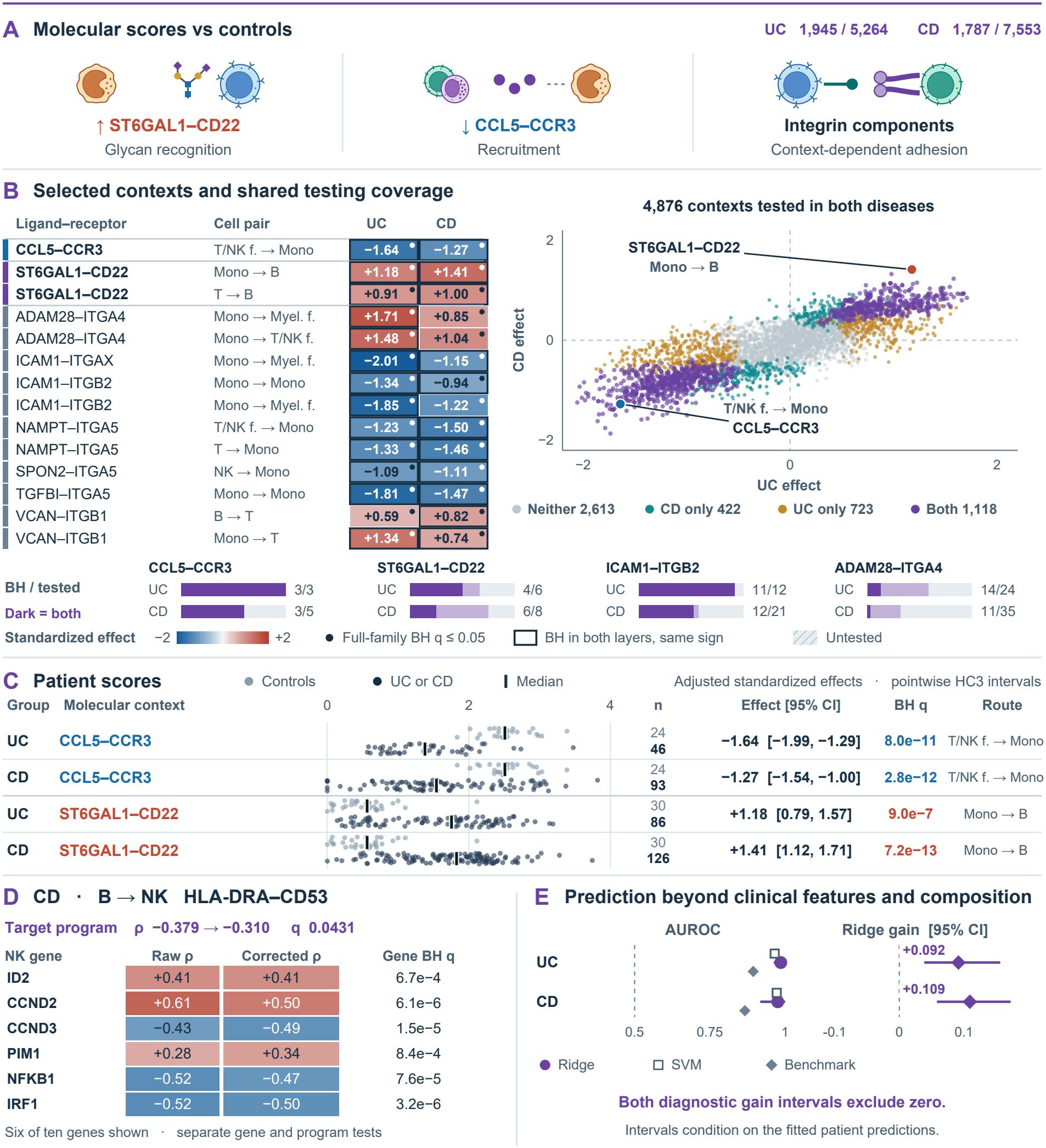
**Glycan recognition and chemokine recruitment in IBD** Shared molecular signatures in UC and CD implicate glycan recognition and chemokine recruitment. **(A)** Selected contexts for glycan recognition, chemokine recruitment and adhesion. ST6GAL1–CD22 represents a glycan-associated context. Binding was not measured. **(B)** Heatmap of 14 selected contexts and effects for 4,876 contexts tested in both diagnoses. Of these, 1,118 meet the BH threshold in both. Bars show the fractions of eligible contexts with paired (dark), corrected-only (pale) or no corrected (gray) support. **(C)** Patient scores and adjusted effects for T/NK-family→monocyte CCL5–CCR3 and monocyte→B ST6GAL1–CD22. **(D)** B→NK HLA-DRA–CD53 scores correlate with a target program in the CD comparison (n = 156, corrected ρ = −0.310, q = 0.0431). Six of ten supported receiver genes illustrate contrasting directions. **(E)** Molecular classification and ridge ΔAUROC. See also Figures S4, S7 and S10.

Inflammatory activity implicated two myeloid–lymphocyte relationships within CD (Figure 3). B-to-mononuclear-myeloid and mononuclear-myeloid-to-T/NK-family scores were higher in active disease, with standardized adjusted effects of 0.689 (95% CI 0.262–1.117, q=0.0471, n=85) and 0.833 (0.393–1.273, q=0.0161, n=76), respectively. Both retained paired support. No cellular route passed corrected BH in UC inflammation. The two CD findings retain their broad-family annotation scope and do not establish a serial signaling pathway or a difference between UC and CD effects.

**Figure 3.**
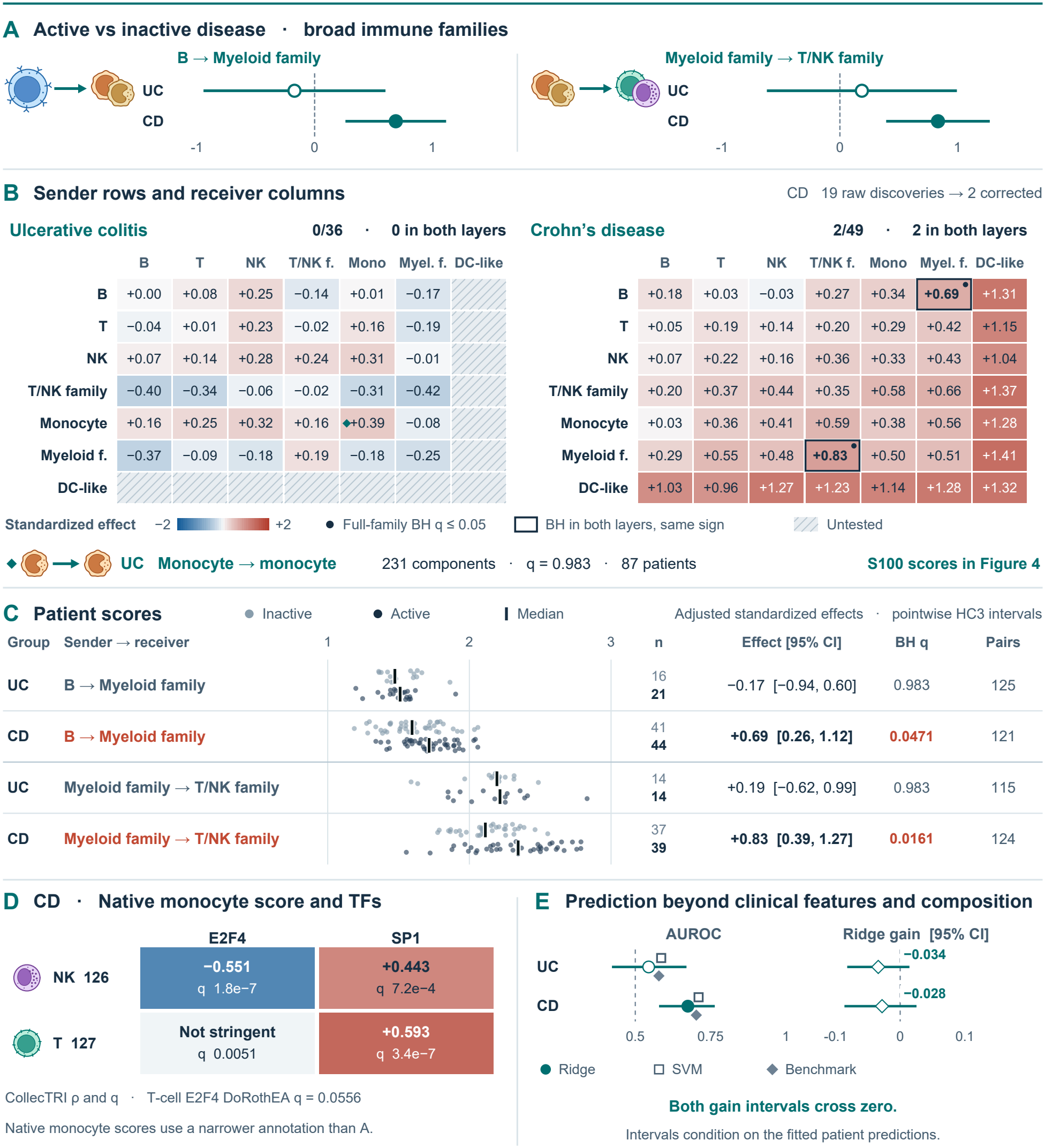
**Myeloid–lymphocyte remodeling in active Crohn’s disease** Active Crohn’s disease is associated with higher myeloid–lymphocyte interaction scores. **(A)** Adjusted effects with HC3 95% confidence intervals for two distinct myeloid–lymphocyte routes. Filled points indicate corrected BH support. **(B)** Two of 49 routes in CD and none of 36 in UC meet the threshold. The diamond marks the 231-component UC monocyte aggregate (n = 87, q = 0.983). **(C)** Active CD shows higher B→myeloid-family (n = 85, q = 0.0471) and myeloid-family→T/NK-family scores (n = 76, q = 0.0161). **(D)** Monocyte-sender scores show stringent associations with NK-cell E2F4 and SP1 (n = 126) and T-cell SP1 (n = 127). Gray marks insufficient cross-resource support for T-cell E2F4. **(E)** Neither disease shows a ridge gain interval entirely above zero. See also Figures S6 and S9.

During ustekinumab exposure, 13 of 36 cellular routes were higher in inflamed patients, including monocyte-to-T and NK-to-monocyte relationships. Eleven retained paired support (Supplementary Figure S11). Anti-TNF, vedolizumab and pooled exposure had no corrected cellular discoveries. Ambient correction reduced CD-inflammation discoveries from 19 to two and pooled-exposure discoveries from two to zero, making the corrected results central to interpretation. These findings identify associations within exposure strata rather than treatment-induced changes. Absence of a significant aggregate score does not establish unchanged molecular components.

#### Cellular scores covary with lymphocyte regulatory programs

Having localized clinical variation to selected cellular relationships, we asked whether cellular scores also covaried with transcriptional variation in receiving populations. The separate native MultiNicheNet panel yielded 33 stringent route–transcription factor (TF) associations across nine regulators, supported in both RNA layers, after quality adjustment and across two regulon resources (Supplementary Figure S3 and Supplementary Table S5). In CD diagnosis, B-to-NK, monocyte-to-NK and NK-to-NK scores correlated negatively with the NK-cell E2F4 footprint (Figure 1D). In CD inflammation, monocyte-to-NK scores correlated negatively with E2F4 and positively with SP1, while monocyte-to-T scores correlated positively with SP1 (Figure 3D). These native monocyte routes differ from the broad-family clinical discoveries and cannot be assigned as their mediators.

Pooled biologic exposure connected a cellular relationship with receiver RNA-processing machinery. Native monocyte-to-T scores correlated negatively with the T-cell MYC footprint (adjusted rank correlation −0.375, q=0.00414, n=158) and accompanied expression of HNRNPA1, HNRNPA2B1, DDX5, RBM8A and RBM39 (Supplementary Figure S11C). The genes retained paired route–gene support and membership in enriched RNA-processing terms, with MYC–gene connections supplied by curated priors. Across the native cellular analysis, no stringent association also met the two-resource clinical TF-change criterion. The findings therefore describe regulatory covariation rather than demonstrated TF activation. Native receiver coupling was untested in UC inflammation, anti-TNF and vedolizumab because no candidates qualified.

#### Cellular features add diagnostic information in CD

Regulatory covariation addresses biological context. We next asked whether cellular features carried clinical information beyond demographics and broad composition, using nested patient-level validation. CD discrimination improved by 0.069 in area under the receiver operating characteristic curve (AUROC) (descriptive 95% interval 0.028–0.114), while the UC increment remained uncertain at 0.045 (−0.005 to 0.104) (Figure 1E). Both combined diagnostic models passed overall prediction BH. That test evaluates predictability separately from the incremental intervals, which are conditional on fitted predictions. Cellular models also passed overall prediction BH for CD inflammation, anti-TNF, ustekinumab and pooled exposure. Among these comparisons, only ustekinumab had an incremental interval excluding zero, but its 38-patient cohort and low benchmark AUROC limited interpretation (Supplementary Figure S6 and Supplementary Table S8).

Unsupervised analysis identified two corrected cellular clusters, but agreement with raw-RNA partitions was limited and no clinical cluster association passed BH in either layer (Supplementary Figure S6 and Supplementary Table S9). Cellular features thus carried selected clinical information without establishing stable circulating endotypes.

### Ligand–receptor interaction space

#### Diagnosis implicates molecular recognition, recruitment and adhesion

We next retained individual ligand–receptor identities to localize molecular associations within population relationships and in comparisons without significant cellular aggregates. Full-family BH identified 1,945 of 5,264 contexts in UC diagnosis and 1,787 of 7,553 in CD diagnosis, with paired support for 1,324 and 901, respectively (Figure 2 and Supplementary Figure S5). Higher monocyte-to-B ST6GAL1–CD22 scores occurred alongside lower T/NK-family-to-monocyte CCL5–CCR3 scores and monocyte ICAM1–ITGB2 differences. These examples nominate recognition, recruitment and adhesion hypotheses. ST6GAL1–CD22 is an enzyme/glycan-associated prior, and integrin-component scores do not establish an assembled complex. The biological themes are descriptive rather than pathway-enrichment results.

#### Inflammation implicates monocyte sensing and cytokine support

Molecular analysis localized UC inflammation to three higher monocyte-to-monocyte contexts while the corresponding monocyte-to-monocyte score did not pass BH (231 components, q=0.983, n=87, Figure 3B). S100A8–CD36, S100A8–TLR4 and S100A12–CD36 all retained paired support, with corrected q values of 0.00359, 0.0167 and 0.0359, respectively (Figure 4B–C). S100A8–TLR4 nominates endogenous danger sensing, while the CD36 entries remain separate resource-supported hypotheses. These associations emerged from direct patient-level testing with full-family BH, despite no qualifying native MultiNicheNet candidates. They do not establish autocrine signaling.

**Figure 4.**
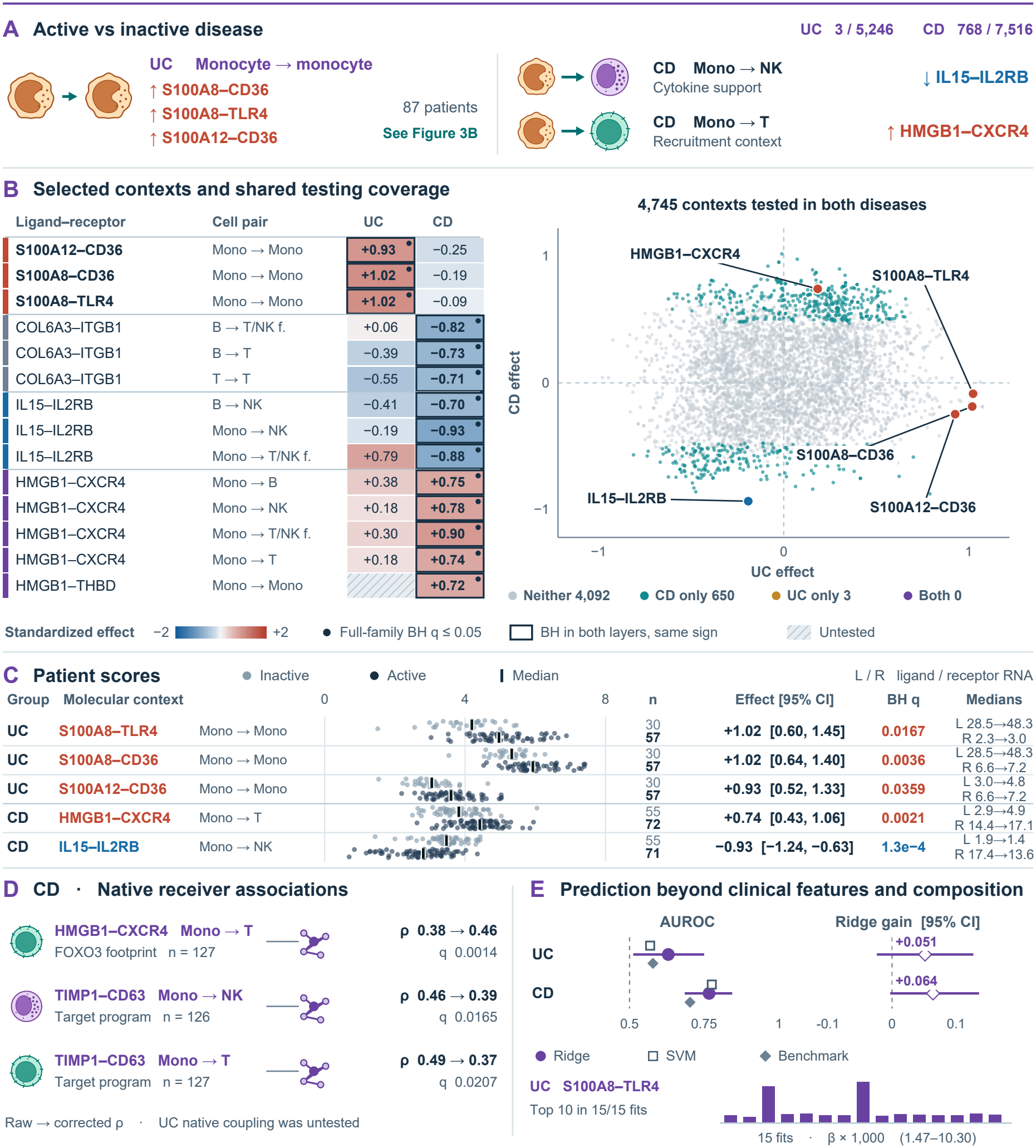
**S100 sensing in active UC and cytokine remodeling in active CD** Active UC implicates monocyte S100 sensing, while active CD implicates cytokine support and recruitment. **(A)** Active UC shows higher monocyte S100 scores. Selected CD examples include lower IL15–IL2RB and higher HMGB1–CXCR4 scores. **(B)** Heatmap of 14 contexts and comparison of 4,745 jointly tested effects. Complete families yielded 3/5,246 discoveries in UC and 768/7,516 in CD. **(C)** Patient scores for three UC and two CD contexts. L and R indicate median ligand and receptor RNA, respectively, by group. **(D)** In CD, HMGB1–CXCR4 scores covary with T-cell FOXO3 (n = 127). TIMP1–CD63 scores covary with NK- and T-cell target programs (n = 126 and 127). These analyses used separate BH families. **(E)** Classification, ridge gains and S100A8–TLR4 coefficients (×1,000) from 15 overlapping training fits. See also Figures S4, S7 and S10.

CD inflammation involved 768 of 7,516 molecular contexts, with 484 retaining paired support. Lower monocyte-to-NK IL15–IL2RB scores (q=0.000126) and higher monocyte-to-T HMGB1–CXCR4 scores nominated cytokine-support and recruitment-associated hypotheses (Figure 4C). Functional interpretation requires intact IL-15 receptor/trans-presentation machinery and, for HMGB1-mediated recruitment, CXCL12 and an appropriate extracellular protein context. These requirements were not measured by the transcript-derived scores. The different UC and CD discovery patterns do not establish a disease-by-inflammation interaction.

#### Molecular associations accompany inflammation across biologic exposures

We then asked which molecular contexts accompanied the study’s non-response phenotype during biologic treatment. Full-family BH identified 20 contexts during anti-TNF exposure, 39 during vedolizumab, 174 during ustekinumab and 293 during pooled exposure (Figure 5A). Anti-TNF, vedolizumab and pooled exposure therefore had molecular discoveries despite no significant corrected cellular routes. These counts represent exact sender–receiver–ligand–receptor contexts, not independent mechanisms.

**Figure 5.**
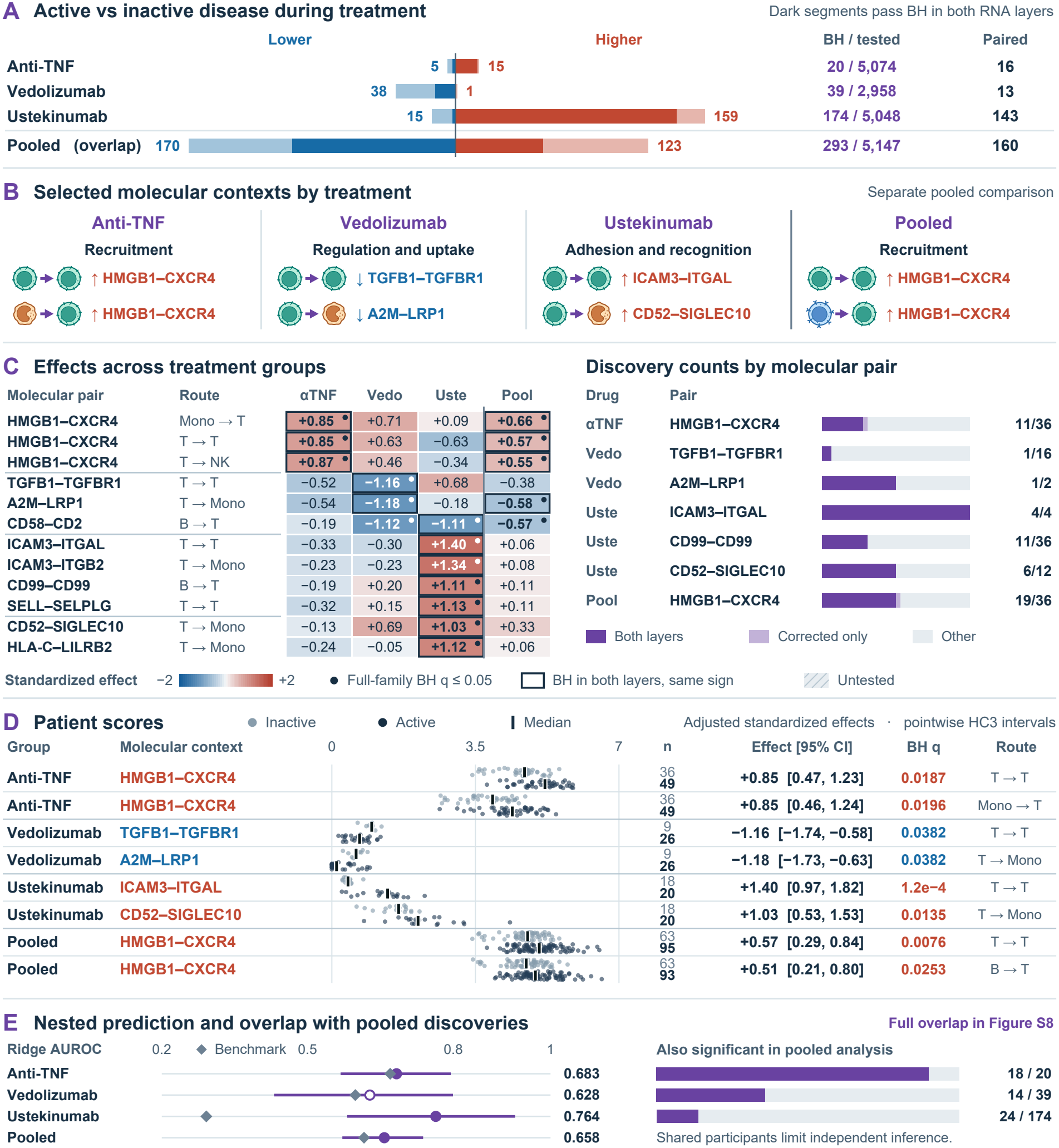
**Recruitment, regulation and adhesion in biologic non-response** Biologic non-response is associated with molecular signatures of recruitment, regulation and adhesion. **(A)** Inflamed versus noninflamed participants differed in 20/5,074 anti-TNF, 39/2,958 vedolizumab, 174/5,048 ustekinumab and 293/5,147 pooled contexts. Dark segments indicate paired support. **(B)** Selected contexts illustrate recruitment, regulation, adhesion and recognition during treatment. **(C)** Adjusted effects for 12 selected contexts. Bars summarize discoveries among all eligible cell pairs for seven selected molecular comparisons. **(D)** Patient scores for two examples per group. Black ticks mark medians. All eight examples have paired support. Adjusted effects include HC3 95% confidence intervals. **(E)** Ridge AUROC and overlap with pooled discoveries. Shared contexts had concordant directions. The small ustekinumab cohort (n = 38) and low benchmark AUROC limit interpretation. See also Figures S7, S8 and S11.

Anti-TNF findings centered on higher HMGB1–CXCR4 scores across 11 contexts, ten with paired support. The monocyte-to-T example had a standardized adjusted effect of 0.85 (95% CI 0.46–1.24, q=0.0196). A T-to-T context also retained paired support and was matched to its receiver analysis (Figures 5B–D and 6B). These findings nominate recruitment-associated molecular variation during anti-TNF exposure.

Vedolizumab findings were predominantly lower in inflamed patients. T-to-monocyte A2M–LRP1 had a standardized adjusted effect of −1.18 (95% CI −1.73 to −0.63, q=0.0382), and T-to-T TGFB1–TGFBR1 was also lower with paired support (Figure 5B–D). These contexts motivate hypotheses involving protein handling and immune regulation. Their clinical score differences remain distinct from the secondary receiver associations described below.

Ustekinumab findings combined higher ICAM3–ITGAL, CD99–CD99 and CD52–SIGLEC10 contexts with selected lower B-to-T and B-to-NK CD58–CD2 scores. T-to-T ICAM3–ITGAL had a standardized adjusted effect of 1.40 (95% CI 0.97–1.82, q=0.000117) (Figure 5B–D). The coexistence of adhesive-contact and inhibitory-recognition candidates argues against interpreting every higher score as greater inflammatory activity.

Pooled exposure included higher HMGB1–CXCR4 scores in 19 contexts, 18 with paired support. T-to-T and B-to-T examples connected these clinical findings to exact receiver analyses (Figures 5B–D and 6E). Across all discoveries, paired support retained 80% of anti-TNF, 33% of vedolizumab, 82% of ustekinumab and 55% of pooled findings. Vedolizumab results were particularly dependent on expression processing. Context overlap with pooled exposure is shown in Figure 5E and Supplementary Figure S8. Shared participants preclude independent replication, and differences in discovery patterns do not establish drug specificity.

#### Receiver analyses connect selected molecular contexts with regulatory readouts

Clinical molecular differences identify expression contexts associated with disease state. We next asked whether molecular scores also covaried with receiver transcriptional states, keeping these associations separate from clinical differences in receiver expression. Native candidate analyses identified 11 stringent HMGB1–CXCR4 context–TF associations involving FOXO3 in CD inflammation and FOXO3, FOXO4 or TP53 in pooled exposure. Monocyte-to-T scores correlated with FOXO3 in CD inflammation (adjusted rank correlation 0.459, q=0.00136, n=127) (Figure 4D and Supplementary Figure S4). None of the stringent associations also met the two-resource clinical TF-change criterion, and no paired target-gene association completed this native TF panel. Native coupling remained untested in UC inflammation, anti-TNF and vedolizumab because no candidates qualified.

Ligand-derived programs provided separate receiver readouts, including a negative HLA-DRA–CD53 B-to-NK association in CD diagnosis (adjusted rank correlation −0.310, q=0.0431, n=156) and positive TIMP1–CD63 associations in CD inflammation. Ten receiver genes in the HLA-DRA–CD53 context retained paired support, with selected positive and negative associations displayed in Figure 2D. Program, TF and gene associations used separate BH families and did not establish a complete ligand-to-TF-to-gene cascade (Figures 2D and 4D).

To extend receiver assessment beyond native-selected candidates, the primary therapy follow-up tested complete eligible molecular families. Receiver coupling and clinical expression differences retained separate BH families. Among the anti-TNF clinical discoveries, T-to-T HMGB1–CXCR4 correlated with the HIF1A footprint under primary adjustment (partial rank correlation 0.496, corrected q=0.0411, n=85), retaining paired support in one regulon resource (Figure 6B). It did not meet the two-resource stringent criterion. A separate monocyte-to-T ADAM17–ITGA5/SLC2A1 association also retained paired support, although its clinical score difference had corrected-only support. The different contexts do not form an observed HIF1A-to-SLC2A1 cascade.

**Figure 6.**
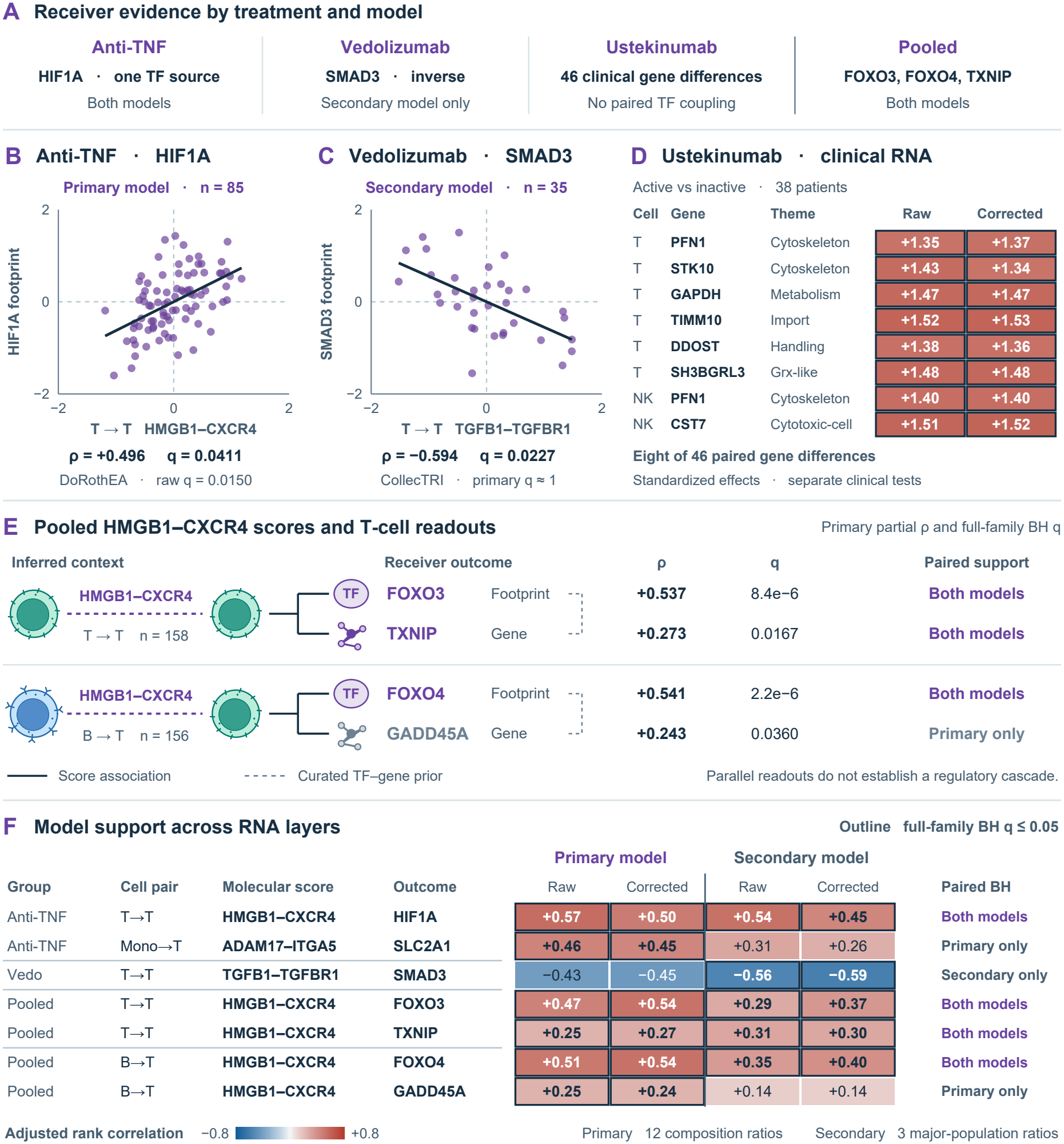
**HMGB1–CXCR4 and FOXO-associated regulatory programs** HMGB1–CXCR4 scores covary with FOXO transcription factor footprints in the pooled biologic cohort. **(A)** Receiver associations across therapies under primary (12 composition log ratios) and secondary (three ratios) adjustment. **(B and C)** Points show participants’ residualized ranks and lines show least-squares fits. Anti-TNF HMGB1–CXCR4 scores correlate with HIF1A (n = 85, ρ = 0.496, q = 0.0411). Vedolizumab TGFB1–TGFBR1 scores correlate with SMAD3 only under secondary adjustment (n = 35, ρ = −0.594, q = 0.0227). **(D)** Eight of 46 receiver genes with paired clinical differences during ustekinumab exposure (n = 38). **(E)** Pooled T→T scores correlate with FOXO3 and TXNIP (n = 158). B→T scores correlate with FOXO4 and, only in the primary model, GADD45A (n = 156). **(F)** Raw and corrected correlations for seven examples across both models. Outlines indicate full-family BH q ≤ 0.05. See Tables S6 and S7.

Under primary adjustment, vedolizumab and ustekinumab clinical discoveries had no corrected BH-supported TF, gene or target-program coupling among testable outcomes. TF readouts were available for only 17 of 39 vedolizumab and 88 of 174 ustekinumab contexts. Ustekinumab nevertheless had 46 receiver-gene clinical differences with paired support, including T-cell PFN1 and NK-cell CST7 (Figure 6D). These are clinical expression differences rather than established downstream targets of the molecular discoveries. No clinical TF-footprint contrast passed BH in any exposure comparison.

Pooled exposure provided multiple receiver associations. Among its clinical discoveries, 806 context–TF links and 669 context–gene links retained paired support. T-to-T HMGB1–CXCR4 accompanied FOXO3 and TXNIP, while B-to-T HMGB1–CXCR4 accompanied FOXO4 and GADD45A (Figure 6E). Combining measured associations with curated TF–gene edges identified 395 sign-consistent combinations, 42 with stringent TF support. These correlated combinations are mechanistic hypotheses, not independent mechanisms or fitted causal effects. No Reactome term passed the complete enrichment BH family, and pooled findings cannot be assigned to an individual biologic (Supplementary Tables S6 and S7).

We subsequently examined dependence on composition adjustment using a simpler secondary model, retaining the original primary model and full-family BH. Anti-TNF T-to-T HMGB1–CXCR4/HIF1A and pooled T-to-T HMGB1–CXCR4/FOXO3 and TXNIP associations retained paired support under both specifications. Pooled B-to-T HMGB1–CXCR4/FOXO4 coupling also persisted, whereas GADD45A support was primary only. The anti-TNF ADAM17–ITGA5/SLC2A1 association lost paired support under secondary adjustment. In vedolizumab, inverse T-to-T TGFB1–TGFBR1/SMAD3 coupling appeared only under secondary adjustment (partial rank correlation −0.594, corrected q=0.0227, n=35) (Figures 6C and 6F). Ustekinumab had no paired TF link under either model. Secondary discoveries remained separate and did not replace or enlarge the primary discovery set.

#### Molecular features add diagnostic information beyond broad composition

We finally asked whether molecular representations carried patient-level clinical information beyond demographics and broad composition. This evaluates information in the representation, not the validity of its nominated signaling mechanisms. Under nested patient-level validation, AUROC increased by 0.092 in UC (descriptive 95% interval 0.039–0.156) and 0.109 in CD (0.058–0.172) (Figure 2E). Both combined models passed overall prediction BH. Incremental intervals included zero for both inflammation comparisons, anti-TNF, vedolizumab and pooled exposure. The ustekinumab increment remained difficult to interpret because of its small cohort and low benchmark. Thus, the clearest added information concerned diagnosis. The benchmark lacked separate ligand and receptor expression, so these gains do not establish information unique to the interaction product.

The UC-inflammation models repeatedly highlighted monocyte-to-monocyte S100A8–TLR4, which had a positive coefficient among the ten largest absolute coefficients in all 15 outer training fits (Figure 4E). Features were defined within training data rather than selected from full-cohort BH discoveries. This recurrence connects the molecular clinical finding with a model feature, without independent feature-level significance because the fits overlap and predictors are correlated.

Unsupervised molecular analysis identified three corrected clusters. Only CD inflammation showed a BH-supported clinical association (Cramér V=0.312, q=0.032), which was absent in raw expression (q=0.806). Limited raw–corrected agreement therefore precluded interpretation as stable clinical endotypes (Supplementary Figure S7 and Supplementary Table S9). Molecular representations supported diagnostic discrimination and exploratory patient structure, with their strongest clinical evidence arising from supervised diagnostic models.

## Discussion

Our study identifies changes in the cellular and molecular organization of circulating immunity across IBD diagnosis, inflammatory activity and biologic non-response. Diagnostic differences involved selected myeloid-linked and B–T relationships, whereas molecular analyses localized recognition, sensing, recruitment and adhesion contexts. Several molecular associations were detectable without significant aggregate cellular scores, demonstrating the value of examining individual molecular components alongside population relationships. Downstream transcription-factor and gene-network analyses connected selected interactome features to receiver regulatory states. Together, these findings provide a systems framework for studying how circulating immune relationships accompany intestinal disease and persistent inflammation during treatment.

The cell–cell findings suggest that systemic immune remodeling in IBD is selective. Both UC and CD showed lower scores for several myeloid-linked relationships alongside higher B-to-T scores. Active CD was associated with higher B-to-mononuclear-myeloid and mononuclear-myeloid-to-T/NK-family scores. These patterns place relationships between innate and adaptive populations at the center of the circulating phenotype, while showing that diagnosis and inflammatory activity capture different aspects of immune organization.

Intestinal studies provide a useful biological comparison. Martin and colleagues identified a coordinated module of inflammatory mononuclear phagocytes, activated T cells, plasma cells and stromal cells associated with adverse anti-TNF outcomes in Crohn’s disease.^3^ That work established the importance of multicellular organization in intestinal inflammation. Our findings extend this question to blood, where selected population relationships vary across diagnosis and inflammatory activity. They do not establish that circulating scores reproduce the intestinal module. Lower blood scores could reflect altered cell states or redistribution between blood and tissue, and should not be interpreted as systemic immune suppression. Matched blood and intestinal measurements would help determine how these compartments contribute to the same disease process.

Ligand–receptor analysis adds molecular specificity to this cellular organization. Higher monocyte-to-B ST6GAL1–CD22 scores in both diagnoses point to glycan-dependent recognition as a shared diagnostic theme. This finding is relevant to recent work showing that endothelial sialylation supports CD22-dependent adhesion and recruitment of IBD B cells to the inflamed colon.^4^ Our circulating expression context raises the possibility that related recognition biology is reflected in blood. However, ST6GAL1 is an enzyme that modifies glycans, and the score does not demonstrate direct enzyme–receptor binding or identify the source of active extracellular enzyme. The immediate biological question is whether this context accompanies altered B-cell sialylation, adhesion or trafficking.

Inflammatory activity revealed a different set of molecular associations. Active UC showed higher monocyte S100A8–CD36, S100A12–CD36 and S100A8–TLR4 scores despite the absence of significant cellular aggregates. Experimental evidence that S100A8 engages TLR4–MD2 supports an endogenous danger-sensing interpretation for the TLR4 context.^5^ The CD36 contexts remain separate hypotheses requiring functional assessment. This distinction matters because a shared ligand family does not establish equivalent receptor biology.

Active CD showed lower monocyte-to-NK IL15–IL2RB and higher monocyte-to-T HMGB1–CXCR4 scores, raising questions about cytokine support and recruitment. IL-15 biology depends on presentation machinery beyond the measured ligand–receptor components.^6^ Similarly, experimental HMGB1-dependent recruitment through CXCR4 involves an HMGB1–CXCL12 complex.^7^ The findings therefore identify specific molecular settings for investigating inflammatory activity, rather than complete signaling mechanisms. The UC and CD associations also arise from separate within-disease comparisons and do not establish mutually exclusive inflammatory pathways.

The therapy analyses ask which circulating immune relationships accompany ongoing inflammation during treatment. Molecular associations were present in anti-TNF, vedolizumab and pooled biologic comparisons without significant cellular aggregates, whereas ustekinumab non-response also involved cellular relationships. This observation supports retaining molecular resolution when studying treatment-associated inflammation. It does not establish that one therapy produces greater remodeling than another, because the comparisons involve different patients, sample sizes and eligible tests.

Anti-TNF non-response was associated with higher HMGB1–CXCR4 contexts, placing recruitment biology alongside persistent inflammation during TNF blockade. Prior intestinal studies have linked adverse anti-TNF outcomes to coordinated inflammatory populations and IL-23-responsive, TNFR2-positive T cells.^3,8^ These findings support examining inflammatory processes beyond the targeted cytokine, although they do not validate HMGB1–CXCR4 as a resistance mechanism in this cohort. The accompanying HIF1A footprint association provides a receiver readout for testing whether recruitment-related expression accompanies altered metabolic responses. Measurements of extracellular HMGB1–CXCL12 complexes, migration and receiver metabolism would directly address this possibility.

Vedolizumab non-response was associated with lower TGFB1–TGFBR1 and A2M–LRP1 scores, directing attention toward regulatory responsiveness and extracellular protein handling during α4β7 blockade. Studies of vedolizumab have documented changes in innate immunity,^9^ while experiments in IBD mucosal cells showed that inhibiting SMAD7 can restore TGF-β responsiveness.^10^ These observations provide biological context for the circulating associations. They do not establish impaired TGF-β signaling in our participants. The inverse TGFB1–TGFBR1/SMAD3 association appeared only in the simpler secondary model and remains a supporting hypothesis rather than a primary mechanistic conclusion.

Ustekinumab non-response combined higher adhesion-associated contexts, including ICAM3–integrin and CD99, with higher CD52–SIGLEC10 and selected lower CD58–CD2 scores. The coexistence of adhesive and potentially inhibitory recognition contexts raises the question of how immune contact and restraint are organized during ongoing inflammation despite IL-12/23 blockade. Soluble CD52 can suppress human T-cell responses through SIGLEC10,^11^ and subsequent work showed that HMGB1 participates in this inhibitory complex.^12^ This literature connects recognition and inflammatory regulation, but our predominantly myeloid receiver contexts do not demonstrate the same mechanism. Functional assays are needed to determine whether the observed pattern accompanies effective regulation, inadequate restraint or another inflammatory cell state.

The downstream analyses provide a further systems perspective by relating selected extracellular expression contexts to the transcriptional states of receiving populations. In cellular space, E2F4 and SP1 footprints and the inverse monocyte-to-T association with MYC linked selected relationships to lymphocyte transcriptional organization. Associated RNA-processing genes suggest that receiver biosynthetic and RNA-handling states are relevant follow-up measurements. MYC has an established role in metabolic reprogramming during T-cell activation,^13^ but the inverse association observed here should not be interpreted as increased MYC activity. These native cellular routes also differ from the broad-family clinical discoveries and cannot be assigned as their mediators.

In molecular space, HIF1A and FOXO-family footprints and selected TXNIP and GADD45A associations identified receiver programs accompanying particular ligand–receptor contexts. Pooled biologic analyses linked HMGB1–CXCR4 contexts to FOXO-associated regulation, with FOXO3/TXNIP and FOXO4 examples retaining support under both downstream models. GADD45A support was confined to the primary model. Because pooled participants overlap the individual therapy strata, these associations provide a shared setting for investigation rather than independent replication or a universal non-response pathway. The measured score–TF and score–gene associations, together with curated network connections, identify testable receiver programs without establishing a causal signaling cascade.

Patient-level modeling addresses whether these representations also contain clinically informative variation. Cellular features added diagnostic information beyond demographics and broad composition for CD, whereas molecular features added information for both UC and CD. These results support studying immune relationships alongside conventional population measurements. They do not establish that interaction products outperform their constituent genes, which were not included as a separate benchmark. Unsupervised analyses did not establish stable endotypes, indicating that clinically informative variation need not form reproducible discrete patient groups.

The clearest next step is to evaluate defined interactome features longitudinally and connect them to measurable biology. Diagnostic applications require comparison with established clinical markers and independent cohorts. Treatment applications require pretreatment sampling, documented drug exposure and subsequent outcomes. Functional priorities emerging from this study are B-cell sialylation and recognition, extracellular recruitment signals and migration, and receiver regulatory responses after pathway perturbation. Linking these measurements to circulating scores would determine whether the identified relationships can become mechanistically interpretable blood-based signatures.

## Limitations of the study

This cross-sectional study cannot distinguish predisposition, disease consequences and treatment effects. Biologic non-response denotes active inflammation during exposure and does not separate inadequate drug exposure from pharmacodynamic resistance. Drug concentrations, antidrug antibodies, target occupancy and treatment duration were not modeled. Transcriptome-derived scores estimate expression-based interaction potential rather than secretion, physical contact or receptor activation. Cellular and molecular spaces are related representations of the same measurements. Differences in aggregation, component coverage and statistical power can contribute to their differing significance patterns. Nested patient-level validation reduces leakage but does not replace external validation. Small therapy cohorts further constrain inference. These limitations support prospective evaluation of specified signatures and mechanisms rather than claims of established biomarkers, causal pathways or clinical endotypes.

## Supporting information

Supplementary Tables S1-S14 (CSV)

## Acknowledgments

We wish to thank the patient participants for their engagement and effort to enable this study.

## Funding

J.G. and this project were supported in part by a Doris Duke Physician Scientist Fellowship Award (grant no. 2021091), CZ Biohub Physician Scientist Scholar Award, NIH NIDDK LRP Award (2L30 DK126220), Stanford Translational Research and Applied Medicine (TRAM) Scholar Award, Stanford MCHRI Pediatric IBD and Celiac Disease Research Award, and Mayo Clinic Florida Gastroenterology startup funds.

## Author contributions

J.C. and Y.Z. contributed equally to this work. J.G. conceived the study and secured funding. J.Y. and J.G. developed the methods. J.C., Y.Z., J.Y., and J.G. analyzed the data. J.G. prepared the figures.

T.B., J.H., R.S.S., T.F., O.H.N., S.R.S., and S.R. conducted the investigation. T.B., R.S.S., O.H.N., and J.G. provided study resources and coordinated the project. J.Y., J.H., R.S.S., and J.G. curated the data. O.H.N., S.R.S., and J.G. supervised the study.

J.C., Y.Z., F.F., Y.H., D.B., K.P., and J.G. wrote the first draft. All authors reviewed and edited the manuscript.

## Declaration of interests

The authors declare no competing interests relevant to this work.

## Declaration of generative AI use

The authors used OpenAI ChatGPT and Codex to run the Gubatan lab’s custom code, perform numerical checks, and review the final manuscript for errors.

## Methods

### Resource availability

#### Lead contact

Correspondence should be directed to John Gubatan.

#### Materials availability

Commercial reagents, software and prior resources are listed in the Key Resources Table provided as Supplementary Table S12. This study did not generate a new physical reagent. The computational measurements, annotation dictionaries and source tables are retained in the study analysis package.

#### Data and code availability

Analysis code, selected aggregate results and figure sources are publicly available in the Gubatan Lab repository (https://github.com/GubatanLab/IBD-Circulating-Interactome). The analysis snapshot is commit 5128e7a645ae02aa8aff5f18d0ead7611b3e828b. The revised figures, legends and plotting code are in commit 97af74f3def5c1c542bdc5f4fb764a080abad335. The repository includes software environment records, resource hashes and automated checks. Participant-level matrices, barcode mappings, clinical records and third-party resources are excluded. Full statistical reruns require controlled inputs and the recorded dependencies. The authors plan to deposit the dataset in a public repository at publication. Please direct data access inquiries to the lead contact.

### Experimental model and study participant details

#### Study design and participants

Participants with established CD or UC and non-IBD controls undergoing standard-of-care screening colonoscopy were recruited through the Stanford University Inflammatory Bowel Disease Biobank, including Stanford Health Care and Stanford Lucile Packard Children’s Hospital, and the University of Copenhagen. Source study records document informed consent and approval by Stanford IRB (28437.60958 and 52317) and the University of Copenhagen (H-21054506). Blood and stool were collected at enrollment. The analyses reported here used PBMC transcriptomic data. We analyzed 634,360 single-cell peripheral blood transcriptomes from 244 participants, comprising 87 with UC, 127 with CD and 30 non-IBD controls. Participants were the biological replicates for clinical inference. Each participant contributed one row to a patient-level matrix, and the same identifier was retained across overlapping comparisons. Median ages were 37 years in UC, 33 years in CD and 49 years in controls. The corresponding female/male counts were 39/48, 76/51 and 15/15. Supplementary Table S1 reports the age distributions, clinical groups and recorded biologic exposure. The cohort included children and adults. Age and sex were included in the clinical models described below. Cleaned PBMC metadata supplied authoritative patient identifiers, diagnosis, inflammation and biologic exposure. Seven S6B identifier changes represented donors distinct from similarly named participants in other captures. Each of the 20 Batch identifiers denoted one pooled capture. Recruitment dates, participant-specific collection intervals and detailed concomitant treatment histories were not available in the computational metadata. Clinical group assignment preceded the score comparisons. Computational cell annotation did not use diagnosis, inflammatory activity, treatment labels or interaction outcomes.

#### Clinical definitions and comparison cohorts

The study investigators defined active inflammation as fecal calprotectin >150 µg/g together with active symptoms, using a partial Mayo score ≥2 points for UC or a Harvey–Bradshaw Index ≥5 points for CD. The investigators confirmed that these criteria underlie Inflammation1 across UC and CD. Among participants receiving a biologic, the same criteria defined the recorded nonresponse state. We analyzed the existing inflamed/noninflamed labels without recalculating them. Individual calprotectin and symptom-score values, the exact rule for noninflamed/responder assignment, and assessment timing relative to blood collection were not available in the analysis records. These definitions were supplied by the investigators during Methods reconciliation and do not constitute an independent clinical adjudication. The analyses compare current clinical states. They do not estimate change from a pretreatment baseline or response at a uniform treatment-assessment timepoint. Biologic nonresponse describes the clinical question, whereas inflammation during biologic exposure specifies the phenotype tested. Recorded exposure categories were AntiTNF, Vedolizumab and Ustekinumab. The cleaned analysis metadata did not identify the individual anti-TNF agent, treatment duration or dosing history. Pooled exposure comprised participants in these three categories. Eight comparisons were defined before each corresponding computational run: CD versus control, UC versus control, inflamed versus noninflamed within each diagnosis, the three individual biologic strata, and pooled biologic exposure. Candidate arm sizes were CD/control 127/30, UC/control 87/30, CD inflamed/noninflamed 72/55, UC inflamed/noninflamed 57/30, anti-TNF inflamed/noninflamed 49/36, vedolizumab 26/9, ustekinumab noninflamed/inflamed 18/20 and pooled biologics inflamed/noninflamed 95/63. Supplementary Table S2 gives the contrast coding. These are candidate cohort sizes, not the sample size of every hypothesis. Population coverage and model estimability determined each test’s actual participants. Diagnosis comparisons included controls without conditioning on inflammation labels. Stored direct and native contrasts were disease minus control or inflamed minus noninflamed, except ustekinumab, which retained noninflamed minus inflamed. All newly fitted clinical receiver-outcome contrasts used inflamed minus noninflamed, including ustekinumab. Displayed sign conversions are identified in the figure source tables. The pooled cohort contains the individual exposure strata and is not an independent validation cohort.

### Method details

#### PBMC preparation and library generation

PBMCs were isolated from 5–10 mL of whole blood using Accuspin tubes layered with Ficoll. The buffy coat was collected, concentrated, and placed in Gibco Recovery Cell Culture Freezing Medium. Samples were cooled in Mr. Frosty containers at −80°C and subsequently stored in liquid nitrogen. PBMCs were multiplexed with the BD Human Single-Cell Multiplexing Kit. Approximately 5,000–10,000 cells per patient were loaded into BD Rhapsody cartridges. Capture, barcoding, lysis, and cDNA synthesis used the BD Rhapsody Express Single-Cell Analysis System according to the manufacturer’s instructions. Whole-transcriptome libraries were prepared with the BD Rhapsody WTA Amplification Kit and sequenced on a NovaSeq X Plus at a target depth of 25,000 reads per cell. FASTQ files were processed with the BD Rhapsody pipeline on Seven Bridges using the GRCh38-PhiX-gencodev29 reference. The supplied objects recorded earlier Seurat and Harmony processing. We derived patient-level interaction scores from reconstructed RNA counts. Harmony coordinates were used only for visualization. Library-specific demultiplexing thresholds, original cell-calling settings and a complete doublet-detection audit were not recoverable from the retained computational records. We therefore do not infer their performance from supplied singlet labels. Reconciliation of repeated records identifies duplicate representations of a physical cell and is distinct from detection of biological multiplets. The source protocol, retained assay inventories and final inclusion evidence are indexed in Source Data 9 and 20.

#### Physical cell identity and assay reconciliation

Repeated records were reconciled using physical capture/barcode keys and donor metadata. Competing AnnotationLevel3 labels were retained as candidates for the same physical cell. Original counts were recovered from available library sources, including S6A, whose supplied counts slot contained log-normalized values. We did not round normalized values or treat them as original counts. Inputs were checked for finite, nonnegative integer values and alignment of genes, cells and metadata. High_Quality_Cell was not used because its meaning and extensive missingness did not support a valid inclusion rule. The analysis used a fixed universe of 14,296 genes, defined from available original assay inventories and positive-count evidence where complete inventories were unavailable. This kept the feature space consistent across analyses without assuming that every library measured every gene. Unavailable measurements and insufficient endpoint coverage remained missing. Measured zero expression remained zero.

#### RNA-supported annotation and final cell eligibility

Initial RNA anchors were assessed without clinical labels or interaction outcomes. SingleR used frozen Monaco and Blueprint/ENCODE references with log-normalized expression on a common query-gene universe.^14^ A separate RNA representation used up to 5,000 variable genes, excluding MT- genes, 50 principal components and a rank-weighted 20-neighbor graph with Louvain resolution 1. We retained uncertainty in cell annotations. A broad RNA anchor required agreement between conservatively pruned reference calls, no discordant lineage implied by a native fine call and coherent markers. Within an RNA-cluster-by-concordant-lineage subset of at least 20 cells, at least two measured lineage markers each had to be detected in at least 20% of cells. Each anchor cell also required at least two positive marker genes. Conservative pruning used nmads=3, min.diff.med=0.05 and min.diff.next=0.01. These criteria define computational support rather than calibrated classification accuracy. We retained the original RNA anchors when assigning additional cells. Additional broad calls required concordant default-pruned RNA references at broad or harmonized fine resolution, at least two positive lineage-panel genes per cell, and contextual support of at least 20 cells, ten marker-supported cells and 20% marker support. Single-atlas populations required default-pruned fine support, at least three markers, contextual support and no competing lineage with at least three markers. Each assignment required one uniquely supported candidate. Nearest-neighbor assignments used for ambient correction were not treated as biological identities. We assessed cells using patient-balanced raw and corrected RNA-cluster profiles and frozen reference atlases. Specific assignments required concordant reference evidence, coherent markers, no competing major lineage and patient-held-out anchor support. This support required at least 50 anchors from at least two other patients, ≥90% purity and a Wilson lower bound ≥85%. Broad-family fallback used the same framework. A second pass evaluated corrected per-cell references, requiring raw-reference compatibility, an RNA-neighbor vote ≥0.80 and margin ≥0.40, marker support and capture/label/QC-stratum internal agreement ≥90% with a Wilson lower bound ≥85% from at least 50 control predictions. New calls with fewer than 500 raw UMIs, fewer than 200 genes, mitochondrial fraction >0.20 or no corrected mass remained annotation-only. Existing supported inclusion was preserved. Internal agreement is not independently calibrated accuracy. T/NK, B-lineage and mononuclear-myeloid families remained distinct. Source Data 9 contains all thresholds, control memberships and dispositions. The final input retained 13 annotation categories. Broad B-lineage, T/NK and mononuclear-myeloid assignments were retained as separate categories when finer identities were unsupported. Granulocytes and cells lacking a supported final identity were excluded. Analysis entry additionally required original-count availability and positive corrected mass. A supported annotation alone did not establish eligibility for every comparison. Source Data 9 provides the cell-level dispositions and Source Data 20 summarizes the retained annotation counts.

#### Ambient RNA correction and matched expression layers

We fitted DecontX in celda 1.26.0 separately to physically unique raw-eligible cells within each of the 20 pooled captures, including cells with uncertain biological annotations.^15^ Frozen RNA-supported operational groups supplied z. Uncertain cells received flagged nearest-anchor assignments solely for correction. Operational groups combined T/NK, B/plasma and myeloid compartments where specified, while downstream biological annotations remained separate. Fits used seed 20261003, maxIter=500, convergence=0.001, delta=(10, 10), estimateDelta=TRUE and no empty-droplet background. A verified runtime implementation omitted visualization-only UMAP calculations with fixed z while preserving the statistical computation.

Fractional DecontX estimates were retained. Native input used estimates rounded once with R round, which rounds ties to even, followed by removal of sparse zeros. Cells without positive corrected mass over the common assay were excluded from both matched downstream layers. Raw and corrected matrices therefore contained identical physical cells and annotations. Correction was reused without refitting. Agreement between layers assesses stability to processing rather than the biological accuracy of decontamination.

#### SCVI–Harmony visualization

For Supplementary Figure S1B, we matched the supplied 50-dimensional SCVI_50 reduction to the 634,360 single-cell peripheral blood transcriptomes using physical capture, donor and barcode identity. All cells were represented. The 132,768 cells with repeated source records had identical latent coordinates across copies and were collapsed before fitting. We applied Harmony 2.0.5 to all 50 dimensions using the 20 pooled capture Batches as the adjustment variable, with theta=2, sigma=0.1, automatic lambda, 100 clusters, a maximum of 20 iterations and early stopping. We then fitted UMAP jointly to all analysis cells with uwot 0.2.4, Euclidean distance, 30 neighbors, min_dist=0.3, spread=1, spectral initialization and 300 epochs.^16^ Harmony used six cores. UMAP used six neighbor-search and six optimization threads. Both fits used seed 20261024. Neither clinical labels nor cell annotations entered these new fits. The supplied SCVI model was not retrained and its upstream training settings were unavailable. The plot therefore represents the supplied latent embedding after capture adjustment, rather than a new latent model fitted to current ambient-corrected counts. Existing annotations, clinical tests, interaction measurements and patient-level models were unchanged.

#### Patient expression measurements and molecular contexts

Interaction measurements were constructed separately for matched raw and corrected RNA. For cell c and gene g, normalized expression was x(c,g)=10,000×count(c,g)/Σh count(c,h), where the sum covers the fixed assay. We then averaged x over cells within each patient and annotation population. A population required at least ten cells for a patient-level interaction measurement. Measured zero expression remained zero. An absent or insufficiently sampled population remained missing and was not assigned a zero score. A molecular identity is a ligand–receptor pair. A molecular context retains four fields: sender population s, receiver population t, ligand L and receptor R. For patient p, its score was M(p,s,t,L,R)=ln[1+μ(p,s,L)×μ(p,t,R)], where μ is mean per-cell normalized expression. We used the natural logarithm. Molecular scores were not averaged across sender–receiver contexts. Exact endpoint gene names were matched to the retained assay and duplicate ligand–receptor identities were collapsed before constructing contexts. The measured prior contained 2,264 identities. The score represents transcript-based interaction potential. It does not demonstrate secretion, cell contact, protein binding or receptor activation. The prior includes complex components, accessory proteins and interactions with intracellular or glycan-related interpretations. Measured component pairs were scored directly rather than reconstructed as complete receptor complexes. Consensus-resource, complex, cofactor, same-gene and broad-family flags were carried into interpretation. Prior annotation and molecular identity counts have no additional identity-level FDR unless explicitly tested.

#### Cellular route measurements

A cellular route is the directed sender–receiver pair s→t. Its score was C(p,s,t)=Σ(L,R)∈K M(p,s,t,L,R)/|K|, using equal weights over a fixed component set K. Thus the cellular score was the mean of log1p molecular products, not the logarithm of a mean product and not a cell-abundance-weighted sum. Direction denotes the ligand-expressing and receptor-expressing populations and does not establish signaling direction experimentally.

For direct clinical comparisons, K contained measured prior identities for which both endpoint genes were detected in at least 5% of raw cells in their respective populations, jointly in at least 50% of eligible patients pooled across clinical arms. This filter did not use the group labels. Components were fixed within a comparison and route across all eligible patients and both RNA layers. The complete component matrix had to be finite. Routes with no eligible components were excluded. Components can differ across comparisons because participant coverage differs. The native-selected downstream branch and machine-learning branch used their separately specified component-selection rules below.

#### Native MultiNicheNet differential expression and prioritization

We used MultiNicheNet 2.1.0, nichenetr 2.2.1.1, muscat 1.24 and edgeR 4.8.2 with the 2,264 measured prior identities and the full frozen ligand–target matrix.^17,18,19^ Native input contained the 634,360 eligible transcriptomes, 244 patients, 13 annotation categories and 14,296 assay genes. Four to seven populations qualified per comparison, and six rare or input categories never qualified. Population eligibility required at least ten cells per patient, at least 20 patients with five per arm, an estimable design and at least five residual degrees of freedom.^20^ Expression settings were min_cells=10, fraction_cutoff=0.05 and min_sample_prop=0.5. Differential expression used patient-by-population summed counts through perform_muscat_de_analysis with assay_oi_pb=counts, fun_oi_pb=sum and de_method_oi=edgeR. Models adjusted for age and sex, with diagnosis added in drug strata and drug class added for pooled exposure. Constant nuisance terms were removed where required and recorded. Capture was omitted. The exact design audit and package implementation are retained with each run. Native expression summaries were distinct from the direct patient scores. Cell-level summaries used library-size-normalized log expression, while pseudobulk expression summaries used log2(1+TMM-normalized CPM) from summed counts. The compact implementation calculated normalization before restricting expression summaries to ligand–receptor genes. Native gene BH pooled all tested genes and admitted populations separately within each directional contrast. Both contrast directions were exported.

Receiver upregulated targets required gene BH q≤0.05 and log2FC≥0.25. Ligand activity used the frozen NicheNet ligand–target matrix and the native corrected area under the precision–recall curve. The target background comprised tested receiver genes represented in that matrix. We retained the top 250 prior target links for native prioritization. The regular prioritization scenario gave weight one to ligand differential expression, receptor differential expression, scaled ligand activity, ligand expression, receptor expression and joint expression prevalence. Native ligand_activity_down was FALSE, and the random seed was 20261018.

A custom strict joint screen required both ligand and receptor upregulation at q≤0.05 and log2FC≥0.25, positive finite corrected ligand activity, finite native priority, and a receiver up-target fraction of 0.005–0.10. Separate relaxed and exploratory flags required at least ten or five up targets, respectively, and a fraction ≤0.20. These rules need not define nested sets. Only strict contexts supplied the native downstream candidate panel. Native priorities and joint-screen membership are not interaction-level FDR tests. Native selection did not filter the primary direct clinical families.

All eight native runs were checked for contrast direction, design eligibility, BH reconstruction and export consistency. A selected two-state comparison of bounded and full native scoring gave equivalent priorities and patient measurements. The installed prioritization function was protected by a recorded function hash. These numerical checks assess implementation agreement rather than biological validation.

#### Receiver expression and outcome eligibility

Population-by-patient pseudobulks were rebuilt from the same 634,360 single-cell peripheral blood transcriptomes with matched raw and DecontX-rounded counts, retaining 14,296 genes and 244 patients. Expression was log2(CPM+1), with at least ten cells per population/patient. Outcomes required logCPM>1 in at least 20% of paired patients in both layers and positive variance. Measured ligand–receptor endpoint genes, annotation markers, activation-covariate genes and specified receptor cofactors were excluded from outcomes. Receivers comprised B, T, NK, monocyte, dendritic-like, mononuclear-myeloid-family and T/NK-family populations. The native branch used strict native contexts. The therapy branch reused the same label-independent outcomes while testing the complete direct molecular universe without native or direct-BH selection.

#### Transcription factor footprints

We scored CollecTRI and DoRothEA A/B regulons separately.^21,22^ Only unambiguously signed prior edges were retained. Duplicate regulator–gene records with consistent sign were collapsed, and conflicting signs were excluded. Targets overlapping the outcome-exclusion set were removed. Each TF required at least ten measured eligible targets. TF complexes remained intact. For each receiver and RNA layer, gene expression was standardized across eligible patients using the sample standard deviation.

For each TF, signed weights were +1 for stimulation and −1 for inhibition, with zero weights for eligible genes outside its regulon. We centered this weight vector over the complete eligible receiver-gene universe and scaled it to unit norm. For each patient, we centered the gene-standardized expression vector across genes, calculated its correlation r with the TF weight vector and obtained the ULM score t=r√[(G−2)/(1−r²)], where G was the number of eligible receiver genes. Numerical denominators were bounded away from zero. This was a custom implementation checked against ordinary least squares. The decoupler package itself was not executed.^23^

Cellular coupling considered all eligible TF footprints. Molecular coupling additionally required prior receptor-to-TF reachability within three directed edges of the frozen signed network. Reachability was fixed before inspecting the downstream associations. A footprint is a transcriptional inference about a regulon and is not a direct measurement of TF binding or phosphorylation.

#### Ligand target programs and receiver activation

Ligand programs used the top 100 NicheNet prior targets before receiver expression filtering and required at least ten retained targets. Nonnegative prior weights were renormalized to sum to one over retained targets. Program scores were weighted means of gene-standardized receiver expression. These prior weights do not encode activation direction. Eligible individual target genes were also tested separately.

Receiver activation was the mean of standardized log2(CPM+1) expression for FOS, JUN, DUSP1, EGR1, HSPA1A, TNFAIP3 and NFKBIA within the receiver and RNA layer. These genes were excluded from tested receiver outcomes. The exclusion set also contained measured ligand–receptor endpoints, annotation-program genes and the specified cofactors IL15RA, IL2RG, LY96, CD14, CXCL12, ITGB2 and TGFBR2. The exact set is archived. TF footprints, target programs, genes and modules can still share expression information and therefore do not provide independent replication of one another.

#### Receiver coexpression modules and prior networks

Custom coexpression modules were constructed separately for each receiver from up to 1,500 eligible genes with the highest corrected-expression variance. We used average-linkage hierarchical clustering on 1−Pearson correlation, at most 20 clusters, and retained modules with at least 20 genes. Module scores were PC1 of standardized corrected expression, oriented positively to average module expression. Raw scores projected raw standardized expression onto the same loadings. Signed adjacency was [(1+r)/2]^6 with a zero diagonal, and intramodular connectivity was the adjacency sum. We did not use WGCNA or hdWGCNA.

One hundred patient bootstraps evaluated gene–module associations and top-ten hub recurrence while retaining module membership. These are fixed-membership stability estimates, not a full module-reclustering assessment. Raw/corrected score and adjacency correlations assessed processing stability. Labels did not enter outcome construction, but the outcomes were derived from the same cohort used for association testing.

Signed OmniPath paths were limited to three edges and 200 exported paths per receptor–TF combination.^24^ Expression and truncation flags were retained. Curated TF–gene edges were distinguished from measured score–TF and score–gene associations. Path reachability, edge sign and a sign-consistent intersection provide prior-informed context rather than evidence of a measured causal cascade. No direct TF–gene effect or mediation model was fitted.

### Quantification and statistical analysis

#### Statistical units and analysis hierarchy

Clinical inference used one observation per eligible participant. Coefficient tests were two-sided, whereas enrichment used one-sided tests. Benjamini–Hochberg adjustment with q≤0.05 defined support within the declared family.^25^ Ambient-corrected full-family clinical associations were primary, and matched raw expression provided processing-stability evidence. The original downstream adjustment models remained primary. The three-ratio model and targeted-panel BH analyses were secondary. The model registry in Supplementary Table S13 and family registry in Supplementary Table S14 identify the tested unit, covariates, eligibility and multiplicity scope.

Family membership was not recomputed from displayed or significant rows. Separate families do not control FDR over their union, the entire manuscript or the whole exploratory workflow. Paired-layer and cross-resource intersections describe stability of existing results and are not independent replication or new FDR procedures. Prediction models used patient-level splits for internal validation. These analyses do not establish performance in external cohorts.

#### Direct patient-level clinical associations

We tested patient-level clinical associations separately in cell–cell and ligand–receptor space. Direct testing considered all 13 annotation categories and 2,264 measured-prior identities without selection by native differential expression, ligand activity, target criteria or clinical BH. A patient contributed when both endpoint populations contained at least ten cells and age/sex metadata were available. Each route required at least 20 patients, five per arm, full-rank covariates and five residual degrees of freedom. Routes with maximum leverage ≥1−10⁻⁸ were excluded because HC3 variance is undefined at unit leverage. Planned drug covariates were retained, and exclusion reasons were recorded in Source Data 13.

We fitted ordinary least squares with a numerator-group indicator, centered age and sex. Drug strata also included diagnosis, and pooled exposure included vedolizumab and ustekinumab indicators with anti-TNF as reference. Constant nuisance terms were omitted and recorded. Capture was not included. Inference used HC3 heteroskedasticity-robust standard errors and two-sided t tests with n minus design-rank degrees of freedom. Coefficients represent transformed-score differences rather than gene log2 fold changes. Standardized effects divide each coefficient by the pooled patient score SD. Pointwise 95% intervals and leave-one-patient-out coefficient ranges are descriptive. No minimum score-effect threshold was imposed.

Cellular families contained all eligible directed routes and molecular families contained all eligible four-field contexts across routes. BH was applied separately by comparison, interaction space and expression layer, yielding 16 corrected primary and 16 raw sensitivity families. Reverse clinical contrasts were not duplicated. Constant scores remained eligible with p=1. Hypotheses failing the prespecified coverage or design rules were excluded before correction and retained in eligibility audits. No minimum score-effect threshold was imposed. Same-direction q≤0.05 in both layers was recorded separately from corrected-layer significance.

Native support was joined after direct testing using exact comparison and context identifiers. It did not define the direct hypothesis families. The native downstream panel was likewise not replaced by direct discoveries. A later molecular therapy follow-up tested complete direct families, and machine-learning panels were defined independently within training samples. Source Data 13 contains the complete direct tests, component dictionaries, participant counts, eligibility reasons and numerical HC3/BH checks.

#### Native selected downstream associations

The native downstream branch comprised 110 comparison-specific cellular routes and 631 strict comparison-specific molecular contexts, deduplicated across native directions. Cellular components were fixed from measured prior pairs detected in at least 5% of raw cells and at least half of eligible patients in either clinical arm. This group-dependent component rule differed from the pooled label-independent filter used for direct comparisons. Both RNA layers retained identical components. Molecular contexts were not averaged across routes. Earlier patient-association panels remain baseline-specific.

Coupling models related ranked and standardized interaction scores to ranked and standardized receiver outcomes. We used OLS with HC3 heteroskedasticity-robust errors and a t reference. Rank ties received average ranks. Nuisance terms comprised age, sex, variable diagnosis and inflammation labels, receiver activation and 12 composition log ratios log[(Ncelltype+0.5)/(NMonocyte+0.5)] across the 13 categories. Pooled exposure also included drug class. Composition terms retained broad-family categories separately. A TF quality model additionally included log(1+receiver cell number) and log(1+pseudobulk library size).

Coupling required complete outcome and nuisance measurements, at least ten cells at both endpoints, at least 20 participants, five per clinical arm and five residual degrees of freedom. Nuisance subspaces were represented by an orthonormal basis to accommodate redundant columns without replacing the planned adjustment set. Nonconstant predictor and outcome requirements also applied. Partial rank correlations summarized residualized associations and were distinct from fitted coefficients. Clinical receiver-outcome models used unranked standardized outcomes and group indicators, with age, sex and composition, diagnosis additionally in drug strata and drug class in pooled exposure.

Native downstream BH families were separate by interaction space and outcome class: TF, gene, target program, module and enrichment. Complete families spanned the selected candidates, comparisons, resources and both RNA layers. Quality models had separate families. Planned hypotheses that could not be estimated contributed p=1 to multiplicity while retaining missing reported q values. This differs from the pretest eligibility exclusions used in the direct clinical analysis. Downstream BH did not adjust for selection of native candidates using overlapping participants.

Paired support required q≤0.05 in both RNA layers and matching coefficient signs. Stringent TF support additionally required paired quality-model support and sign agreement between CollecTRI and DoRothEA. Clinical-change overlap required paired clinical BH support with concordant signs in both resources. These flags remained separate so a missing footprint, a nonsignificant test and incomplete resource support could be distinguished.

#### Primary molecular downstream analysis in biologic exposure strata

The therapy follow-up was specified before fitting and included all exact contexts in the existing anti-TNF (5,074), vedolizumab (2,958), ustekinumab (5,048) and pooled (5,147) direct families. Clinical BH, native activity and expression effect size were not entry filters. Original direct effects and BH values were reproduced and retained. The analysis reused the RNA layers, annotations for the 634,360 single-cell peripheral blood transcriptomes, 244-patient metadata and label-independent receiver outcomes. The models did not include capture as a covariate.

TF eligibility required an available CollecTRI or DoRothEA AB footprint and receptor-to-TF reachability within three directed edges of the frozen signed prior network. Both resources entered one TF family per comparison and layer. Eligible top-100 NicheNet target genes, weighted ligand-target programs and pre-existing receiver coexpression modules were tested as separate outcome classes. All measured ligand/receptor endpoints, annotation markers, activation genes and receptor cofactors had already been excluded from the receiver outcomes. TF-footprint and gene outcomes can still overlap with each other. Outcome coverage, missingness and nonestimable models are exported.

For interaction–outcome coupling, ranked and standardized scores and outcomes were fitted by OLS with HC3 errors and a t reference. Covariates were age, sex, diagnosis, inflammation group, 12 cell-composition log ratios and receiver activation. Pooled models also included drug. Partial rank correlations summarize residualized associations and are distinct from fitted coefficients. A separate TF quality model added log receiver cell number and log pseudobulk library size. Clinical receiver models used standardized unranked outcomes and an inflamed-versus-noninflamed predictor, adjusting age, sex, diagnosis and composition, with drug additionally included for pooled exposure. All new clinical signs use inflamed minus noninflamed, including ustekinumab. Patients required at least ten relevant sender and receiver cells, complete covariates, at least 20 observations and five patients per arm, with at least five residual degrees of freedom. Nonconstant-score and outcome requirements also applied.

BH correction covered complete planned families within each comparison, analysis class and expression layer. Quality models used separate families. Nonestimable planned hypotheses contributed p=1 without a reported q value. Corrected q≤0.05 defined support. Paired support additionally required raw q≤0.05 and matching signs. Stringent TF support required paired quality-model support and concordant results in both regulon resources. Clinical receiver flags remained separate. Original direct discoveries were used only for descriptive summaries after complete-family downstream adjustment. These families do not provide manuscript-wide FDR control or independent validation of selected examples.

For prior-informed networks, expressed receptor-to-TF paths were reconstructed using genes with logCPM>1 in at least 20% of eligible receiver samples in both layers, with a maximum path length of three and an exported cap of 200 paths per receptor–TF combination. TF–gene intersections required a curated regulon edge and separately supported interaction–TF and interaction–gene associations. Sign consistency compared their association signs with the prior regulatory sign. No direct TF–gene effect or causal mediation was fitted. Reactome enrichment used paired associated target genes, their actual tested background, both association directions and every eligible term with 5–500 background genes, including zero-overlap terms. All planned enrichment tests entered a comparison-specific BH family. The analysis protocol, full results, resource flags, prior paths and independent HC3/BH checks are archived in Source Data 18.

#### Secondary downstream model with three composition ratios

After primary-model diagnostic review, we specified a secondary model for all four therapy strata using log[(B+0.5)/(Monocyte+0.5)], log[(T+0.5)/(Monocyte+0.5)] and log[(NK+0.5)/(Monocyte+0.5)]. Counts came from existing annotations without regrouping broad-family cells. Age, sex, diagnosis, inflammation group and receiver activation were retained, with drug additionally included in pooled exposure. Score construction, rank transformation, standardization, HC3 inference, t reference and eligibility matched the primary analysis. This specification was exploratory rather than prespecified for confirmation.

We refitted TF, gene, target-program and module coupling in raw and ambient-corrected RNA. Complete BH families remained separate by comparison, outcome class and expression layer, giving 32 secondary families. Both TF resources entered each TF family, and planned nonestimable hypotheses contributed p=1 without a reported q. Every original family size and patient count was retained. Original direct significance was used only to define display summaries after downstream BH. Paired support required q≤0.05 in both layers with matching coefficient signs in the same resource. TF resource duplicates were collapsed for context–TF summary counts only after evaluating this rule. Counts supported by both regulon resources were exported separately and were not equated with the primary stringent tier, which additionally requires quality-adjusted models.

Matched exports contain primary and secondary effects, uncertainty, full-family q values and support flags. Retention of a context–outcome identity was distinguished from agreement in the same resource and direction. Raw and corrected fits used identical patients across 124 eligible sender–receiver routes. Independent HC3/BH checks and reproduction of prior diagnostic fits verified implementation. Neither agreement across layers nor model overlap was treated as replication. Primary and secondary results were not combined into one FDR-controlled discovery set. Direct clinical tests, receiver clinical-change models, quality-adjusted TF tests and enrichment analyses remained unchanged. Complete secondary results and the figure-source addendum are archived in Source Data 19.

#### Enrichment and biological theme annotation

Reactome enrichment used one-sided Fisher exact tests and terms containing 5–500 genes in the applicable tested background.^26^ Native cellular analyses used tested receiver genes, molecular analyses used tested ligand targets, and module analyses used module-construction genes. Complete families included eligible zero-overlap tests. Therapy enrichment used paired associated target genes, their actual tested background and both association directions, with complete comparison-specific BH families. Curated ligand–receptor theme labels were descriptive annotations and were not new enrichment tests.

#### Training-defined prediction features

Clinical models used all 244 participants through the eight comparison-specific cohorts in Supplementary Tables S3, S4 and S8. We considered all 13 input populations and 2,264 measured prior identities. Each training panel required at least ten cells at both endpoints in at least 80% of training observations and at least ten unique training patients. Within eligible routes, both raw endpoint detection fractions had to be at least 0.05 jointly in at least half of available training patients. Cellular scores averaged eligible log1p expression products. Molecular scores retained sender, receiver, ligand and receptor. We capped molecular panels at the 512 contexts with highest raw training variance. Raw and corrected fits shared candidate panels, followed by layer-specific removal of constant features. Training medians imputed missing scores, and training means and standard deviations scaled features. Features and clinical/composition blocks were each divided by the square root of their feature count. Neither native activity nor full-cohort BH results selected features.

#### Nested prediction and model comparison

We used three repeated shuffled outer five-fold splits, reduced to three folds for cohorts smaller than 60, and inner three-fold tuning. Splits were independent of labels and matched across spaces and count layers. The base seed was 20261021. Outer seeds were base+103×repeat and inner seeds were base+31×repeat+fold, with zero-based repeat and fold indices. Every expression filter, component selection, variance filter, imputation and scaling step was refitted within the corresponding training set. Held-out data could not determine training features. Supplementary Table S13 and Source Data 20 document the split rules and reconstructed class counts.

Ridge least-squares binary classifiers selected alpha from 0.01, 0.1, 1 and 10 by inner out-of-fold mean squared error. The corrected-layer radial-basis SVM selected C from 0.1, 1 and 10 by pooled inner out-of-fold AUROC, with gamma=scale. The implementation used the training prevalence as its fallback score if an SVM training partition contained only one class. Reconstruction of the observed training splits identified no such partition. Ridge predictions remained continuous discrimination scores and were not calibrated probabilities.^27^

Primary combined models included interaction features, age, sex and all 12 composition log ratios. Drug strata additionally included diagnosis, and pooled exposure included drug class. Same-fold clinical/composition-only and interaction-only references were fitted. Covariate and interaction blocks were separately standardized and divided by the square root of the number of retained features in that block. The models did not include capture as a predictor.

Held-out scores were averaged across repeats to calculate AUROC and average precision. Overall ridge predictability used 1,999 patient-label permutations with inner hyperparameter selection repeated under every permutation. Label-independent feature operators were cached without changing the fitted procedure. One BH family covered all 32 primary ridge tests across eight comparisons, two spaces and two layers. This tests overall label predictability, not conditional improvement over the covariate baseline. SVM and interaction-only results were descriptive.

Pointwise AUROC intervals and paired incremental-AUROC intervals used 2,000 patient bootstrap resamples of fixed averaged held-out scores. Resamples lacking either class were omitted from interval estimation. These intervals are conditional on the fitted models and do not include full retraining uncertainty. Descriptive coefficient recurrence counted the ten largest absolute coefficients in each outer fit. Full-cohort direct BH discoveries did not select features. Missing-score imputation can preserve information about population availability, so model interpretation concerns the complete feature construction rather than isolated molecular causality.

#### Unsupervised structure and clinical association

Cellular and molecular PCA/k-means models were fitted separately in each count layer to all 244 patients without clinical outcome labels. Feature panels follow the same coverage, prevalence and variance rules, now fitted to the entire unsupervised cohort. Standardized scores were residualized on age, sex and all composition log ratios, then restandardized. PCA aimed to explain 80% of variance with at least two and at most 20 components. k=2–6 was selected by silhouette, requiring each cluster to contain at least 5% of patients and at least five observations. K-means used 20 starts. One hundred patient bootstrap refits repeated all preprocessing, PCA and selection of k. ARI compared the resulting all-patient assignments with the original partition. These are internal stability assessments, not external validation.

Cluster–clinical associations were evaluated after fitting within each of the eight clinical cohorts using a Pearson contingency statistic and 1,999 label permutations. A separate BH family comprised all 32 tests across two spaces, two layers and eight comparisons. These are unadjusted clinical-label association tests after nuisance-residualized clustering, not fully covariate-adjusted causal estimates. Cluster profiles are descriptive residual means. Cluster numbers are arbitrary, and no endotype designation or forced correspondence between count layers was imposed. Raw-to-corrected membership matrices cross-tabulated the same 244 participant identifiers within each space. These descriptive counts did not refit clusters, impose label matching or introduce an additional significance test.

#### Secondary targeted biological panels

The post hoc targeted-panel analysis used externally defined APC–lymphocyte routes and KEGG IBD cytokine–receptor candidates. Eligible panel members retained their original direct-model effects and p values, followed by separate secondary BH adjustment within each comparison, space and layer. Panel definitions, measured coverage and full-versus-targeted yields are retained in Supplementary Tables S10 and S11, Supplementary Figures S9–S10 and Source Data 16. Targeted q values did not replace primary full-family q values or select machine-learning features. No union of targeted and full-family findings was assigned a new error-control claim.

#### Figure selection and computational verification

Figures display stored complete-family statistics. Exact native-to-direct matches are evidence mappings, not refitted downstream tests. Display selection did not trigger new BH adjustment. Molecular overlap used exact sender, receiver, ligand and receptor identifiers, and overlaps between drug strata and pooled exposure remained descriptive because participants overlap. Measured score–outcome associations are drawn separately from curated TF–gene links. Historical analyses are preserved in the separate provenance archive and are not used to enlarge current evidence.

Source Data 20 indexes figure selection and source tables. The six main and eleven supplementary figures are supplied separately as 174 × 195 mm PDFs. Plots were generated from saved estimates and model outputs. The SCVI–Harmony embedding is a raster layer in Supplementary Figure S1B. Display selection did not alter the analysis families.

Independent numerical checks reconstructed direct matrices, authoritative cohorts, HC3 estimates and full-family BH. Separate ridge calculations reproduced held-out predictions, checked patient separation and confirmed that held-out expression could not change training design. Downstream checks reproduced ULM scores, HC3 fits and BH values. Matched secondary fits retained identical raw/corrected patients across 124 eligible routes and the original sizes of all 32 secondary BH families. Source Data 20 records reviewed script hashes, exact frozen resources and links to the original validation records. These checks support computational reproducibility and do not establish external biological validation.

#### Supplementary reporting

Supplementary Tables S1–S14 cover participant characteristics, direct associations, native prioritization, receiver analyses, prediction, clustering, targeted panels, key resources, model specifications and BH families. The supplement indexes the corresponding analysis archives.

### Figure conventions

#### Cohort and contrasts

The study included 634,360 peripheral blood transcriptomes from 244 participants with ulcerative colitis (UC, n = 87), Crohn’s disease (CD, n = 127) or no IBD (n = 30). Participants are the units of inference. Cohorts overlap and eligibility varies by feature. Non-response denotes active inflammation during biologic exposure, assessed cross-sectionally. Pooled analyses reuse participants from the individual drug groups.

#### Interaction scores

Arrows identify sender and receiver populations. Molecular scores are log(1 + mean sender-ligand expression × mean receiver-receptor expression). Cellular scores average eligible molecular scores for each route. Components can vary by comparison. Broad myeloid and T/NK families retain their original annotations. The schematics illustrate hypotheses. RNA scores alone cannot establish physical contact, receptor engagement or signaling.

#### Clinical comparisons

Each point in a patient distribution represents one participant. Black ticks mark medians. Group counts follow the plotted order. Effects are standardized differences for disease versus control or inflamed versus noninflamed participants. Models include age and sex, plus diagnosis in therapy analyses and drug class in pooled analyses. The ustekinumab contrast was reversed for display. Intervals for direct effects are pointwise HC3 95% confidence intervals.

#### Multiplicity and symbols

Benjamini–Hochberg (BH) adjustment used the complete eligible family within each comparison and interaction space (q ≤ 0.05). In direct-effect heatmaps, red and blue indicate higher and lower scores, capped at ±2. Dots mark significance in ambient-corrected RNA. Outlines indicate concordant significance in raw and corrected RNA (paired support). Hatching marks unavailable tests. Display selection did not change q values. Differences in significance alone cannot establish differences between diseases or drugs.

#### Receiver analyses

Adjusted rank correlations (ρ) link scores to transcription factor (TF) footprints, target programs or genes, each tested in separate families. Native analyses use selected candidates. The biologic-exposure analysis in Figure 6 uses complete direct molecular families. Stringent TF evidence requires paired support, quality-model support and concordance across CollecTRI and DoRothEA. Solid links show measured associations. Dotted TF–gene links show curated priors.

#### Prediction and clustering

Nested cross-validation used training-defined features. Circles denote ridge models, squares radial-basis support vector machines and diamonds the clinical and cell-composition benchmark. Filled ridge circles indicate overall prediction BH support across 32 tests. Ridge gains in area under the receiver operating characteristic curve (ΔAUROC) have conditional 95% bootstrap intervals based on fixed predictions. Filled gain markers indicate intervals above zero. Ustekinumab retains the noninflamed positive class. Cluster associations use a separate 32-test family.

#### Secondary analyses

Figures S9 and S10 compare primary and targeted BH adjustments using the same eligible tests. The targeted panels were specified after review of the full-family results. In Figure 6, secondary adjustment replaces 12 composition log ratios with B/monocyte, T/monocyte and NK/monocyte log ratios. Other covariates and hypothesis families are unchanged.

## Notes

https://github.com/GubatanLab/IBD-Circulating-Interactome

### Competing Interest Statement

The authors have declared no competing interest.

