## Supplementary information (Figures S1-S11 and Tables S1-S14) for "Systems immunology reveals cellular and molecular remodeling of the circulating interactome in inflammatory bowel disease"

**Correspondence** John Gubatan, MD · gubatan.johnmark@mayo.edu


#### Supplementary information

Supplementary analyses, Figures S1–S11 and Tables S1–S14

##### Contents



| | |
|---|---|
| Supplementary analyses | **S2** |
| Figure conventions | **S8** |
| Figures S1–S11 and legends | **S9** |
| Tables S1–S14 | **S20** |
| Provenance and data access | **S29** |
| Supplementary references | **S31** |

### Current supplementary analyses

This supplement supports transcriptome-based cell–cell and ligand–receptor interactome analyses of IBD diagnosis, inflammation status and biologic nonresponse, defined as inflammation during exposure. The analyses used 634,360 single-cell peripheral blood transcriptomes from 244 participants, comprising 87 with UC, 127 with CD and 30 non-IBD controls. Downstream analyses assessed receiver TF footprints, ligand-derived target programs, coexpression modules and gene networks. Supervised machine-learning models assessed clinical discrimination, while unsupervised models characterized patient heterogeneity. Supplementary Figure S1 documents the cohort and shows a descriptive SCVI–Harmony UMAP colored by the annotation groups used as interaction inputs. Direct clinical tests, native-selected downstream analyses and training-defined clinical models retain their own eligibility and candidate definitions. Cellular and molecular findings remain separate. Figures S9 and S10 report secondary targeted-panel analyses. Full-family BH remains primary, and the simpler three-composition-ratio downstream model remains secondary. Earlier analyses retain their original cohorts, methods and baseline-specific interpretation in the separate historical archive. The complete-family molecular therapy follow-up is distinct from cellular therapy findings in Supplementary Figure S11. Main Figures 5 and 6 separate molecular clinical profiles from downstream regulatory evidence.

#### Cell–cell prediction and patient structure

Corrected combined-ridge cell–cell models pass overall prediction BH in six of eight comparisons. UC and CD diagnostic AUROCs are 0.939 and 0.935. Conditional incremental intervals exclude zero for CD diagnosis and the small ustekinumab stratum, while the other intervals include zero. The 16-route corrected clustering panel yields two clusters, with silhouette 0.394, median bootstrap ARI 0.711 and raw/corrected ARI 0.317. No corrected clinical association passes BH. Supplementary Figure S6 provides stability and benchmark controls. Full estimates and patient assignments are in Source Data 14.

#### Ligand–receptor prediction and patient structure

Corrected combined-ridge ligand–receptor models pass overall prediction BH in seven of eight comparisons, including modest UC-inflammation discrimination (AUROC 0.630, $q=0.030$). Diagnosis AUROCs are 0.985 for UC and 0.975 for CD. The corrected 512-context clustering panel yields three clusters, with silhouette 0.175, median bootstrap ARI 0.732 and raw/corrected ARI 0.301. The CD-inflammation association passes corrected-layer BH ($q=0.032$) but is absent in raw counts ($q=0.806$). Clusters therefore describe ambient-sensitive heterogeneity rather than validated endotypes (Supplementary Figure S7).

#### Native downstream evidence and provenance

The stringent cellular analysis identified 33 TF associations, with a pooled monocyte-to-T MYC/RNA-processing example shown in Supplementary Figure S3. The molecular analysis identified 11 HMGB1–CXCR4/T-receiver TF associations and five separate ligand-derived target programs, without a complete supported molecular TF–target chain (Supplementary Figure S4). Direct yields and route comparisons are in Supplementary Figures S1, S2 and S5. Exact source tables and native-to-direct matches are in Source Data 15. The complete-family molecular therapy analysis used a separate candidate set.

The eight contrasts are defined in Supplementary Table S2. Ustekinumab effects are stored as noninflamed minus inflamed. Figures display inflamed minus noninflamed for all treatment comparisons. Ustekinumab classifiers retain the original noninflamed positive class.

### Targeted biological panel secondary analyses

Full-family BH remains the primary analysis of direct patient-level cell–cell routes and ligand–receptor contexts. The targeted analysis added no significant corrected-layer findings. It retained all 11 previously significant panel routes across comparisons and 33 of 34 previously significant panel molecular contexts (Tables S10 and S11, Figures S9–S10). These totals count comparison-specific tests and do not represent unique interactions across the study.

#### Supplementary methods for the targeted panels

We defined the panels using external biological annotations and froze the exact lists and protocol before calculating targeted BH values on 21 October 2026. Full-family study results had already been reviewed, so this was an externally defined post hoc secondary analysis rather than preregistered hypothesis testing or external validation. Identical panel rules were used for all eight comparisons, with no subsequent expansion or condition-specific tuning (Source Data 16).

##### Cell–cell panel definition

The cellular panel included all 12 directed routes between B, Monocyte or Dendritic_like populations and T or NK populations, in both directions. This defines an APC–lymphocyte cross-talk hypothesis, motivated by antigen-presenting-cell involvement in the KEGG IBD pathway and experimental dendritic-cell/NK cross-talk.[1,2] The external literature does not establish IBD-specific contact for each route. Dendritic_like remains a broad annotation. Mixed Mononuclear_myeloid and T_NK_lymphocyte populations were not relabeled to enter this cellular panel. Route scores retained their original full set of eligible molecular components.

##### Ligand–receptor panel definition

The molecular panel was constructed from source genes in the human KEGG IBD pathway hsa05321 that occurred at the source of directed activation PPrel edges in the KEGG cytokine–receptor map hsa04060.[1,3] Gene and complex entries were expanded recursively to component pairs, duplicate identities were collapsed, and the resulting 42 directed candidates were intersected with the existing eligible molecular tests. All eligible sender–receiver contexts for each identity were retained, independently of the cellular route panel. Component mapping does not demonstrate direct binding or an intact receptor complex. This cytokine-focused panel does not cover all IBD-associated adhesion, damage-associated or other signaling hypotheses.

##### Secondary BH families and evidence flags

Original patient eligibility, expression filters, covariates, coefficients, two-sided HC3 p values and intervals were unchanged. BH at 0.05 was applied separately within each comparison and interaction space, yielding 16 corrected secondary families and 16 analogous raw-layer families. Constant-score $p=1$ tests remained included. Full-family BH values were independently reproduced, and no native ligand-activity gate was overridden. We retained native same-direction, broad-annotation and patient-omission flags and added same-direction raw/corrected targeted-BH agreement. Such agreement is robustness to ambient correction, not replication or a separate FDR guarantee. Therapy outcomes remain contemporaneous inflammation proxies, and capture adjustment remains omitted from these interaction analyses. No study-wide FDR guarantee is asserted across families or analysis variants.

#### Targeted cell–cell results

Eight of the fixed cellular routes were eligible in six comparisons, and all 12 were eligible in CD diagnosis and CD inflammation. Targeted BH retained five UC-diagnosis, two CD-diagnosis and four ustekinumab-proxy route findings. It added no corrected-layer discoveries. No cellular panel route passed targeted BH for UC inflammation, CD inflammation, anti-TNF, vedolizumab or pooled biologic exposure (Table S10, Figure S9). Full-family findings outside this narrow panel remain primary and are not reclassified.

B→T scores were higher in both UC and CD than controls. UC also showed higher T→B and B→NK scores and lower Monocyte→NK and NK→Monocyte scores. CD showed lower Monocyte→NK scores. Among ustekinumab-exposed patients, the inflamed group had higher Monocyte→T, T→Monocyte, NK→Monocyte and NK→B scores. The stored ustekinumab contrast remains noninflamed minus inflamed. The figure reverses its effect for display.

Two UC, two CD and three ustekinumab routes passed targeted BH in both expression layers with concordant direction and retained direction under leave-one-patient-out checks in both layers. These seven comparison-specific routes provide a more stable descriptive subset. Aggregate cellular score associations do not establish physical contact or identify a causal ligand mechanism.

#### Targeted ligand–receptor results

Nine of the 42 external molecular candidates occurred in any eligible test. Of the remaining 33, 22 were outside the measured eligible baseline prior and 11 had no eligible context after the original route, cohort and expression filters. Each comparison tested 35–64 contexts. Unmeasurable candidates are not evidence of biological absence (Source Data 16).

Targeted BH retained 17 UC-diagnosis, 14 CD-diagnosis and two pooled-biologic contexts and added no corrected-layer discoveries (Table S11, Figure S10). The 33 retained comparison-specific contexts comprised IL1B–IL1RAP (21), TNF–TNFRSF1B (9), TNF–TNFRSF1A (2) and IL1B–IL1R2 (1). These identity counts summarize context tests and have no separate identity-level FDR. Direction varied by sender and receiver: several myeloid IL1B-related scores were lower in diagnosis comparisons, whereas some B-cell-sender scores were higher. CD Dendritic_like TNF–TNFRSF1B scores toward Monocyte and NK populations were higher, contrasting with lower scores in several monocyte-sender contexts.

One UC and six CD molecular contexts passed targeted BH in both count layers with concordant direction and passed patient-omission direction checks in both layers. No significant targeted molecular context had the preserved native strict same-direction flag. The two pooled-biologic findings were lower Monocyte→B and Mononuclear_myeloid→B IL1B–IL1RAP scores in inflamed patients (targeted $q=0.00142$ and 0.00292). Neither passed targeted BH in raw expression. These remain correction-dependent score associations. IL1RAP is an accessory component, and these scores do not demonstrate an intact active IL1 receptor complex or downstream TF regulation.

### Interpretation and raw expression checks

#### Effects of changing the testing family

For CD inflammation, Monocyte→B IL1B–IL1RAP retained $p≈0.00160$ and its original effect, but changed from full-family $q=0.02542$ to targeted $q=0.08158$. BH adjustment depends on both family size and p-value ranks, so removing many strong tests can increase an adjusted value despite reducing the number of hypotheses. This context remains a primary full-family finding but does not pass the separate targeted procedure.

Within the fixed corrected panels, minimum targeted q values for UC inflammation were 0.629 in cellular space and 0.693 in molecular space. The corresponding values were 0.156 and 0.347 for anti-TNF and 0.845 and 0.270 for vedolizumab. The targeted procedure therefore did not reveal additional evidence in these panels. This does not negate the existing full-family molecular findings outside the selected cytokine axes.

#### Cell–cell raw expression results

The raw cellular panel retained three UC-diagnosis, three CD-diagnosis and four ustekinumab findings. Two raw CD-inflammation routes that passed full-family BH did not pass targeted BH. There were no new raw cellular discoveries. Ambient-corrected expression remained the primary layer.

#### Ligand–receptor raw expression results

The raw molecular panel retained seven UC-diagnosis and 11 CD-diagnosis contexts. Eight UC-diagnosis contexts lost raw-layer significance. One CD context, Monocyte→T_NK_lymphocyte TNF–TNFRSF1B, gained raw-layer significance ($q=0.05282$ to $0.04709$). Its corrected result was already significant (targeted $q=0.01352$), so this improved cross-layer agreement for an existing corrected finding rather than creating a new primary discovery. No other comparison had a significant raw targeted molecular context.

#### Scope for biological interpretation

The secondary panels support diagnosis-associated organization of APC–lymphocyte scores and context-dependent IL1B/TNF-related molecular scores. They do not replace the primary full-family analysis, establish receptor activation, or provide new ligand-activity or downstream TF evidence. Native downstream analyses and machine-learning models were not refitted, and targeted significance was not used for feature selection. The post hoc status, incomplete molecular coverage, expression-derived measurements and shared participants constrain confirmatory interpretation.

#### Source Data 16 Targeted biological panel analysis

Source Data 16 supplies the timestamped protocol and exact external candidate lists, KEGG snapshots and hashes, original full-family inputs, complete raw/corrected targeted tests with original p values, effects and evidence flags, separate cellular and molecular yield tables, candidate coverage and route-eligibility audits, significant, gained, lost and ambient/influence-stable subsets, figure source outputs, reproducible code, and preservation checks. The targeted-panel analysis retains all original input statistics and evidence flags.

### Current molecular therapy overlap

The overlap analysis uses the primary corrected ligand–receptor results. Contexts are matched by exact sender, receiver, ligand and receptor identities. A discovery requires the original comparison-specific full-family BH $q \leq 0.05$. Raw/corrected stability is reported separately and does not redefine the corrected discovery sets. No BH adjustment was recalculated on the illustrated subset or overlap. Supplementary Figure S8 contains no cell–cell inference. Aggregate cellular results remain in Supplementary Figure S11.

The four discovery sets contain 470 unique contexts. Eighteen of 20 anti-TNF, 14 of 39 vedolizumab and 24 of 174 ustekinumab discoveries also pass pooled BH, all with matching signs. Two anti-TNF, 24 vedolizumab and 150 ustekinumab discoveries are eligible but nonsignificant in pooled exposure. One vedolizumab discovery is untested there. All jointly eligible contexts, including nonsignificant estimates, contribute to the effect scatterplots. These overlapping patient cohorts do not supply independent validation or formal evidence for different drug effects. Clinical labels represent contemporaneous inflammation during exposure.

Source Data 17: revised therapy figure and descriptive molecular overlap. Tables retain original full-family q values, raw/corrected evidence flags, direction counts, molecular identity counts, exact memberships, jointly tested effects and actual patient-level example scores, with preservation and provenance checks. Release of patient-level metadata remains subject to the consent-compatible access statement in the main manuscript.

### Primary direct family therapy downstream analysis

The primary therapy analysis tested all eligible molecular contexts independently of native candidate selection (Source Data 18). Figures 5 and 6 present clinical associations and receiver analyses, respectively. Supplementary Figure S11 presents the separate cellular results.

All 18,227 eligible direct contexts entered the new downstream plan before example selection. Tests use separate comparison, outcome-class and layer BH families. Only the display summaries below restrict to original direct clinical discoveries. Corrected-only, paired-layer, stringent TF, clinical receiver-change and prior-network evidence remain separate. Zero discoveries must be distinguished from unavailable outcomes.

Pooled direct discoveries contained 669 paired context–gene links, 14 paired ligand-target program links and 233 paired module links. The 395 sign-consistent paired context–TF–gene intersections included 42 with stringent TF support. Shared genes between footprints and target outcomes preclude treating these intersections as independent replication. Reactome enrichment yielded no full-family BH discovery. Complete gene and network tables, including nonsignificant and unavailable entries, accompany the figure-specific source data.

The 46 paired ustekinumab clinical receiver–gene differences were not linked by corrected BH to its 174 direct molecular discoveries. No clinical TF-footprint contrast passed BH in any of the four cohorts. Anti-TNF HIF1A support was confined to DoRothEA. The separate ADAM17–ITGA5/SLC2A1 association retained paired downstream support but its clinical interaction difference was corrected-only. These limitations are carried in main Figure 6 and the complete evidence tables.

### Secondary molecular downstream model with three composition ratios

After reviewing the full-model diagnostics, we specified a secondary model across all four therapy strata using $\log[(B+0.5)/(\text{Monocyte}+0.5)]$, $\log[(T+0.5)/(\text{Monocyte}+0.5)]$ and $\log[(NK+0.5)/(\text{Monocyte}+0.5)]$. Counts came from the existing annotation categories without regrouping broad-family cells. Age, sex, diagnosis, inflammation group and receiver activation remained in every model, with biologic drug additionally included in pooled exposure. Score construction, rank transformation, standardization, HC3 errors, t reference and all eligibility rules matched the primary coupling analysis. This analysis was selected after diagnostic review and was not a prespecified confirmatory analysis.

We refitted TF, gene, target-program and module coupling in raw and ambient-corrected RNA. Complete BH families remained separate by comparison, outcome class and expression layer, giving 32 secondary families. Both TF resources entered each TF family, and planned nonestimable hypotheses contributed $p=1$ without a reported q. Every original family size and patient count was retained. Original direct significance was used only to define display summaries after downstream BH. Paired support required $q \leq 0.05$ in both layers with matching coefficient signs in the same resource. TF resource duplicates were collapsed for context–TF summary counts only after evaluating this rule. Counts supported by both regulon resources were exported separately and were not equated with the primary stringent tier, which additionally requires quality-adjusted models.

Within the original direct molecular discoveries, paired raw/corrected support under the secondary model comprised 19 context–TF and 16 context–gene links in anti-TNF, 210 and 191 in vedolizumab, none and two in ustekinumab, and 3,802 and 2,866 in pooled exposure (Supplementary Table S7). Corresponding paired target-program links were 0, 3, 0 and 55, with 5, 52, 2 and 432 paired module links. Corrected-layer and raw-layer counts are reported separately in Supplementary Table S7. These counts represent correlated context–outcome hypotheses within the same participants, not independent mechanisms.

Pooled exposure retained 653 context–TF identities under both models, including 637 supported in the same resource and direction. The secondary model added 3,149 paired TF identities and lost 153 primary identities. It added 2,292 paired gene links and lost 95. T-to-T HMGB1–CXCR4 remained associated with both FOXO3 and TXNIP in the secondary model (corrected $q=1.65\times10^{-4}$ and 0.00289, respectively). B-to-T HMGB1–CXCR4 retained FOXO4 coupling, but its GADD45A association was primary-only (secondary corrected $q=0.240$ and raw $q=0.187$). The two pooled examples therefore differ in stability across adjustment models (main Figure 6E,F). The original primary stringent criteria, clinical receiver contrasts and enrichment results were not refitted or replaced.

The anti-TNF T-to-T HMGB1–CXCR4/HIF1A association retained paired support under both models. In the secondary specification, corrected $q=0.00521$ and raw $q=0.00265$ (main Figure 6B,F). The separate ADAM17–ITGA5/SLC2A1 association did not retain support, with corrected $q=0.134$ and raw $q=0.094$. Vedolizumab T-to-T TGFB1–TGFBR1 showed an inverse association with the CollecTRI SMAD3 footprint only under secondary adjustment (partial rank correlation $-0.594$, corrected $q=0.0227$ and raw $q=0.0380$), while the primary $q$ was approximately 1 (main Figure 6C). In ustekinumab, B-to-NK CD22–PTPRC/FOXO1 passed corrected BH alone ($q=0.0238$) and failed raw BH ($q=0.0957$), leaving no paired TF link in either model (main Figure 6D).

The primary GADD45A and anti-TNF SLC2A1 links lose paired support under secondary adjustment. Their original primary evidence is retained, while the T-to-T HMGB1–CXCR4/HIF1A and pooled FOXO3/TXNIP examples retain support under both models. Original primary clinical receiver, stringent TF and enrichment results were not rerun.

### Figure conventions

#### Cohort and contrasts

The study included 634,360 peripheral blood transcriptomes from 244 participants with ulcerative colitis (UC, $n = 87$), Crohn’s disease (CD, $n = 127$) or no IBD ($n = 30$). Participants are the units of inference. Cohorts overlap and eligibility varies by feature. Non-response denotes active inflammation during biologic exposure, assessed cross-sectionally. Pooled analyses reuse participants from the individual drug groups.

#### Interaction scores

Arrows identify sender and receiver populations. Molecular scores are log(1 + mean sender-ligand expression × mean receiver-receptor expression). Cellular scores average eligible molecular scores for each route. Components can vary by comparison. Broad myeloid and T/NK families retain their original annotations. The schematics illustrate hypotheses. RNA scores alone cannot establish physical contact, receptor engagement or signaling.

#### Clinical comparisons

Each point in a patient distribution represents one participant. Black ticks mark medians. Group counts follow the plotted order. Effects are standardized differences for disease versus control or inflamed versus noninflamed participants. Models include age and sex, plus diagnosis in therapy analyses and drug class in pooled analyses. The ustekinumab contrast was reversed for display. Intervals for direct effects are pointwise HC3 95% confidence intervals.

#### Multiplicity and symbols

Benjamini–Hochberg (BH) adjustment used the complete eligible family within each comparison and interaction space ($q \leq 0.05$). In direct-effect heatmaps, red and blue indicate higher and lower scores, capped at $\pm 2$. Dots mark significance in ambient-corrected RNA. Outlines indicate concordant significance in raw and corrected RNA (paired support). Hatching marks unavailable tests. Display selection did not change $q$ values. Differences in significance alone cannot establish differences between diseases or drugs.

#### Receiver analyses

Adjusted rank correlations ($\rho$) link scores to transcription factor (TF) footprints, target programs or genes, each tested in separate families. Native analyses use selected candidates. The biologic-exposure analysis in Figure 6 uses complete direct molecular families. Stringent TF evidence requires paired support, quality-model support and concordance across CollecTRI and DoRothEA. Solid links show measured associations. Dotted TF–gene links show curated priors.

#### Prediction and clustering

Nested cross-validation used training-defined features. Circles denote ridge models, squares radial-basis support vector machines and diamonds the clinical and cell-composition benchmark. Filled ridge circles indicate overall prediction BH support across 32 tests. Ridge gains in area under the receiver operating characteristic curve ($\Delta$AUROC) have conditional 95% bootstrap intervals based on fixed predictions. Filled gain markers indicate intervals above zero. Ustekinumab retains the noninflamed positive class. Cluster associations use a separate 32-test family.

#### Secondary analyses

Figures S9 and S10 compare primary and targeted BH adjustments using the same eligible tests. The targeted panels were specified after review of the full-family results. In Figure 6, secondary adjustment replaces 12 composition log ratios with B/monocyte, T/monocyte and NK/monocyte log ratios. Other covariates and hypothesis families are unchanged.

#### Figure S1 | Circulating immune populations and interactome coverage in IBD

**Cohort**

##### A Peripheral blood transcriptomes

| 634,360 | 244 | 87 | 127 | 30 |
| --- | --- | --- | --- | --- |
| Transcriptomes | Participants | UC | CD | Non-IBD controls |

##### B SCVI–Harmony UMAP of all 13 annotation groups

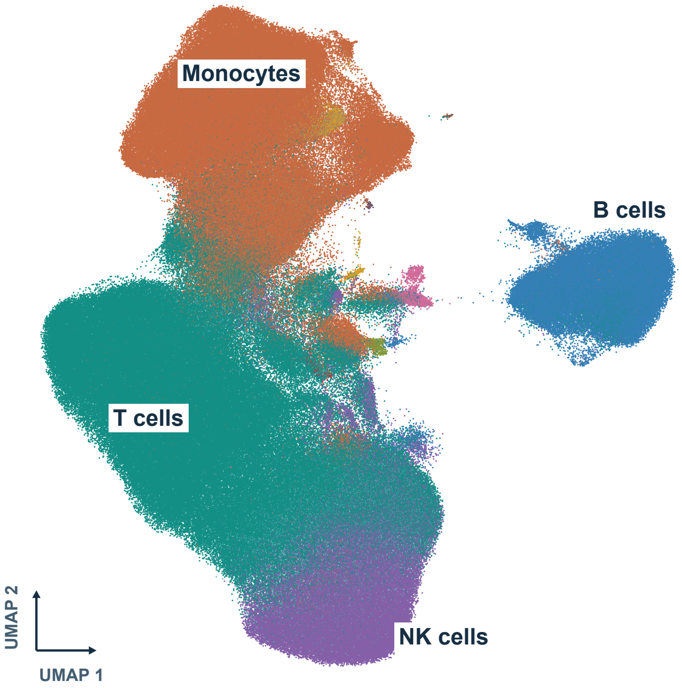



| Cell annotation | Cells |
| --- | --- |
| **T cells** | **300,759** |
| **Monocytes** | **176,487** |
| **NK cells** | **80,701** |
| **B cells** | **56,806** |
| T/NK family | 9,007 |
| Myeloid family | 6,291 |
| Plasma cells | 1,829 |
| DC-like | 1,484 |
| Platelets | 592 |
| Erythroid | 229 |
| HSPCs | 70 |
| B lineage family | 56 |
| Macrophages | 49 |

20 pooled captures · 50 scVI dimensions

Annotations were applied after embedding.

| **C** Registry participants | | **D** Cell–cell routes | | | **E** Molecular contexts | | |
| --- | --- | --- | --- | --- | --- | --- | --- |
| **Comparison** | **Group sizes** | **BH / tested** | **Paired** | **Eligible n** | **BH / tested** | **Paired** | **Eligible n** |
| **UC diagnosis** | 30 / 87 | 18/36 | 14 | 42–117 | 1,945/5,264 | 1,324 | 42–117 |
| **CD diagnosis** | 30 / 127 | 13/49 | 12 | 31–157 | 1,787/7,553 | 901 | 31–157 |
| **Active UC** | 30 / 57 | 0/36 | 0 | 28–87 | 3/5,246 | 3 | 28–87 |
| **Active CD** | 55 / 72 | 2/49 | 2 | 23–127 | 768/7,516 | 484 | 23–127 |
| **Anti-TNF** | 36 / 49 | 0/36 | 0 | 42–85 | 20/5,074 | 16 | 42–85 |
| **Vedolizumab** | 9 / 26 | 0/16 | 0 | 35–35 | 39/2,958 | 13 | 35–35 |
| **Ustekinumab** | 18 / 20 | 13/36 | 11 | 30–38 | 174/5,048 | 143 | 30–38 |
| **Pooled** | 63 / 95 | 0/36 | 0 | 82–158 | 293/5,147 | 160 | 82–158 |

Control or inactive

IBD or active

Dark segments show paired BH support. Numbers give paired counts.
Corrected full-family BH is primary. Comparison groups overlap.

**Figure S1. Circulating immune populations and interactome coverage across IBD states.**

**(A)** The cohort comprises 87 participants with UC, 127 with CD and 30 controls.

**(B)** SCVI–Harmony UMAP of 634,360 cells colored by 13 input annotations. Harmony adjusted for 20 captures. Clinical labels and annotations did not enter the fit.

**(C)** Group sizes for eight overlapping contrasts. Light bars represent controls or noninflamed participants and dark bars represent disease or inflammation.

**(D and E)** Significant cellular routes and molecular contexts relative to eligible tests. Dark segments indicate paired support. Ranges give feature-specific participant counts. See Tables S1 and S2.

#### Figure S2 | Cellular remodeling across diagnosis, activity and treatment

**Cell–cell**

##### A 49 cell pairs · 294 eligible tests across eight comparisons

**Standardized effect** −2 to +2

● Full-family BH q ≤ 0.05

□ BH in both layers, same sign

▨ Untested

##### B Standardized effects

| | | Diagnosis | | Activity | | Active disease on treatment | | | |
|---|---|---|---|---|---|---|---|---|---|
| **Sender** | **Receiver** | **UC** | **CD** | **UC** | **CD** | **αTNF** | **Vedo** | **Uste** | **Pool** |
| 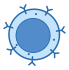 **B** | B | **+0.77** ● | +0.41 | +0.00 | +0.18 | −0.24 | −0.16 | +0.57 | −0.04 |
| | T | **+0.94** ● | **+0.68** ● | +0.08 | +0.03 | −0.58 | −0.33 | +0.49 | −0.21 |
| | NK | **+0.65** ● | −0.08 | +0.25 | −0.03 | −0.30 | −0.09 | +0.27 | −0.11 |
| | T/NK family | +0.55 | +0.33 | −0.14 | +0.27 | −0.21 | | +0.31 | +0.04 |
| | Monocyte | −0.08 | −0.09 | +0.01 | +0.34 | −0.27 | −0.24 | +0.69 | −0.03 |
| | Myeloid family | −0.67 | −0.39 | −0.17 | **+0.69** ● | +0.25 | | +0.72 | +0.35 |
| | DC-like | | +0.23 | | +1.31 | | | | |
| 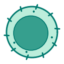 **T** | B | **+0.65** ● | +0.26 | −0.04 | +0.05 | −0.39 | −0.23 | +0.41 | −0.12 |
| | T | **+0.73** ● | **+0.62** ● | +0.01 | +0.19 | −0.51 | −0.55 | +0.66 | −0.19 |
| | NK | +0.45 | −0.02 | +0.23 | +0.14 | −0.25 | −0.26 | +0.35 | −0.07 |
| | T/NK family | +0.21 | +0.07 | −0.02 | +0.20 | −0.18 | | +0.26 | −0.02 |
| | Monocyte | −0.25 | −0.07 | +0.16 | +0.29 | −0.38 | −0.42 | **+0.85** ● | −0.12 |
| | Myeloid family | −0.23 | −0.42 | −0.19 | +0.42 | +0.08 | | +0.48 | +0.17 |
| | DC-like | | +0.44 | | +1.15 | | | | |
| 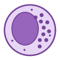 **NK** | B | +0.24 | −0.01 | +0.07 | +0.07 | −0.35 | −0.19 | **+0.81** ● | −0.04 |
| | T | +0.35 | +0.36 | +0.14 | +0.22 | −0.42 | −0.46 | **+0.98** ● | −0.05 |
| | NK | +0.19 | −0.14 | +0.28 | +0.16 | −0.18 | −0.28 | +0.66 | +0.05 |
| | T/NK family | −0.28 | −0.02 | +0.24 | +0.36 | −0.18 | | **+0.89** ● | +0.19 |
| | Monocyte | **−0.56** ● | −0.28 | +0.31 | +0.33 | −0.32 | −0.24 | **+1.13** ● | +0.05 |
| | Myeloid family | **−1.03** ● | −0.61 | −0.01 | +0.43 | +0.12 | | +0.73 | +0.31 |
| | DC-like | | +0.46 | | +1.04 | | | | |
| 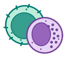 **T/NK family** | B | +0.03 | −0.40 | −0.40 | +0.20 | −0.25 | | +0.33 | −0.06 |
| | T | +0.14 | +0.19 | −0.34 | +0.37 | −0.36 | | +0.45 | −0.09 |
| | NK | −0.27 | −0.21 | −0.06 | +0.44 | −0.09 | | +0.62 | +0.16 |
| | T/NK family | −0.18 | −0.22 | −0.02 | +0.35 | −0.04 | | +0.42 | +0.07 |
| | Monocyte | **−0.99** ● | **−0.89** ● | −0.31 | +0.58 | −0.38 | | **+0.86** ● | −0.08 |
| | Myeloid family | **−0.87** ● | −0.68 | −0.42 | +0.66 | +0.30 | | +0.35 | +0.23 |
| | DC-like | | +0.08 | | +1.37 | | | | |
| 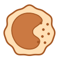 **Monocyte** | B | −0.11 | −0.30 | +0.16 | +0.03 | −0.20 | −0.43 | +0.70 | −0.07 |
| | T | −0.26 | −0.01 | +0.25 | +0.36 | −0.27 | −0.32 | **+1.15** ● | +0.02 |
| | NK | **−0.57** ● | **−0.64** ● | +0.32 | +0.41 | −0.02 | −0.12 | +0.68 | +0.15 |
| | T/NK family | −0.91 | **−0.59** ● | +0.16 | +0.59 | +0.01 | | **+0.91** ● | +0.33 |
| | Monocyte | **−1.12** ● | **−0.84** ● | +0.39 | +0.38 | −0.04 | −0.09 | **+0.96** ● | +0.13 |
| | Myeloid family | **−1.52** ● | **−1.06** ● | −0.08 | +0.56 | +0.20 | | +0.77 | +0.30 |
| | DC-like | | −0.01 | | +1.28 | | | | |
| 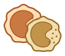 **Myeloid family** | B | **−1.40** ● | **−1.20** ● | −0.37 | +0.29 | −0.04 | | **+0.71** ● | +0.07 |
| | T | **−1.60** ● | **−0.85** ● | −0.09 | +0.55 | −0.03 | | **+0.91** ● | +0.21 |
| | NK | **−1.86** ● | **−1.03** ● | −0.18 | +0.48 | +0.13 | | +0.65 | +0.24 |
| | T/NK family | **−1.45** ● | **−0.93** ● | +0.19 | **+0.83** ● | +0.35 | | **+0.97** ● | +0.48 |
| | Monocyte | **−1.84** ● | **−1.26** ● | −0.18 | +0.50 | −0.01 | | **+0.75** ● | +0.14 |
| | Myeloid family | **−1.52** ● | **−1.16** ● | −0.25 | +0.51 | +0.13 | | +0.65 | +0.29 |
| | DC-like | | −0.32 | | +1.41 | | | | |
| 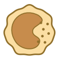 **DC-like** | B | | −0.47 | | +1.03 | | | | |
| | T | | +0.71 | | +0.96 | | | | |
| | NK | | +0.55 | | +1.27 | | | | |
| | T/NK family | | +0.43 | | +1.23 | | | | |
| | Monocyte | | −0.01 | | +1.14 | | | | |
| | Myeloid family | | −0.37 | | +1.28 | | | | |
| | DC-like | | +0.22 | | +1.32 | | | | |

Myeloid family = mononuclear myeloid family. αTNF = anti-TNF Vedo = vedolizumab Uste = ustekinumab

**Figure S2. Cellular interaction remodeling across diagnosis, inflammation and biologic therapy.**

**(A)** The eight contrasts cover 49 distinct sender–receiver routes and 294 eligible tests.

**(B)** Adjusted cellular effects by sender and receiver. Dots mark corrected full-family BH $q \leq 0.05$, outlines mark paired support and hatched tiles indicate unavailable tests. Eligible molecular components vary by contrast. Cross-contrast differences are descriptive. See Table S3.

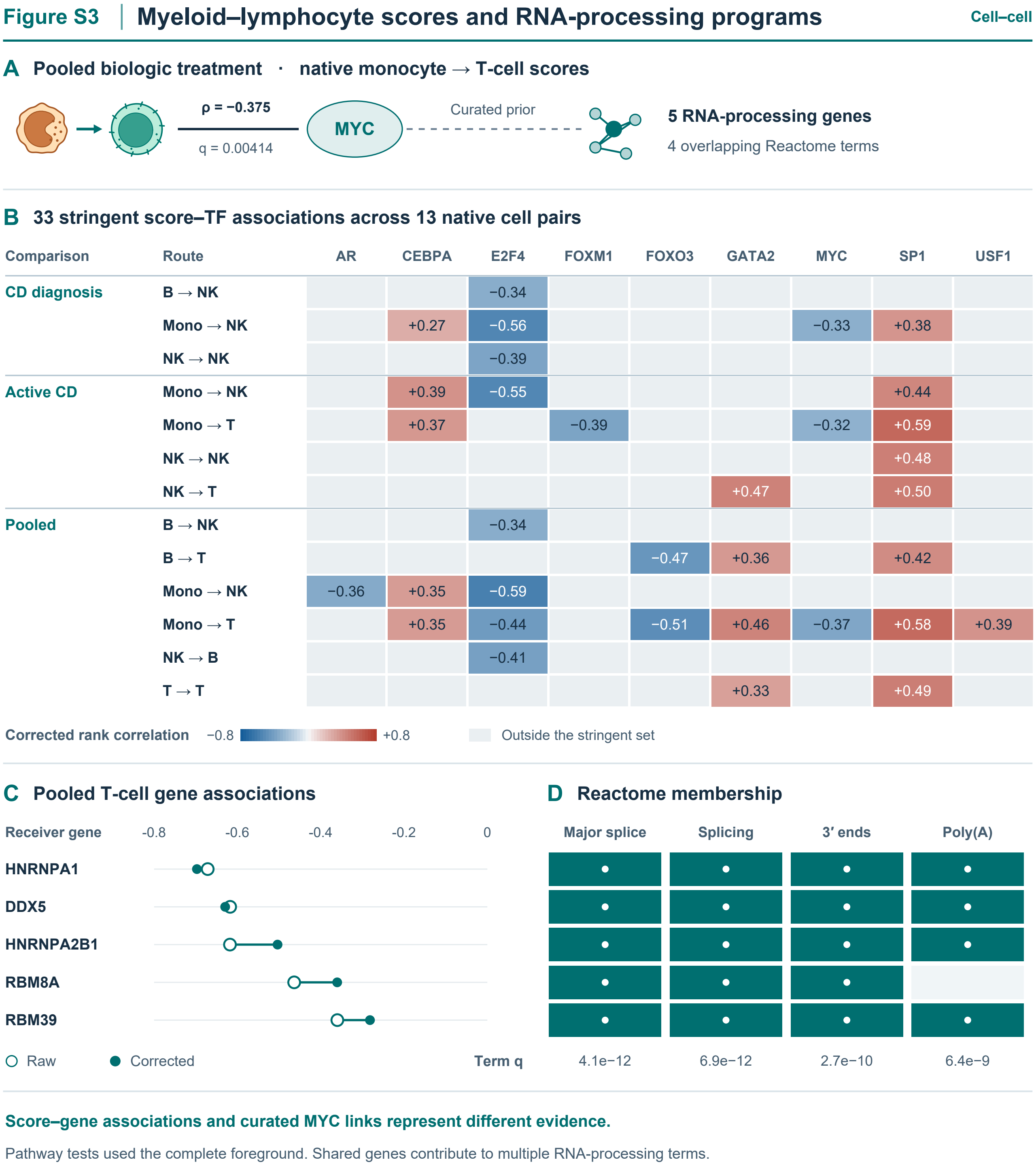



| Comparison | Route | AR | CEBPA | E2F4 | FOXM1 | FOXO3 | GATA2 | MYC | SP1 | USF1 |
| --- | --- | --- | --- | --- | --- | --- | --- | --- | --- | --- |
| CD diagnosis | B → NK | | | −0.34 | | | | | | |
| | Mono → NK | | +0.27 | −0.56 | | | | −0.33 | +0.38 | |
| | NK → NK | | | −0.39 | | | | | | |
| Active CD | Mono → NK | | +0.39 | −0.55 | | | | | +0.44 | |
| | Mono → T | | +0.37 | | −0.39 | | | −0.32 | +0.59 | |
| | NK → NK | | | | | | | | +0.48 | |
| | NK → T | | | | | | +0.47 | | +0.50 | |
| Pooled | B → NK | | | −0.34 | | | | | | |
| | B → T | | | | | −0.47 | +0.36 | | +0.42 | |
| | Mono → NK | −0.36 | +0.35 | −0.59 | | | | | | |
| | Mono → T | | +0.35 | −0.44 | | −0.51 | +0.46 | −0.37 | +0.58 | +0.39 |
| | NK → B | | | −0.41 | | | | | | |
| | T → T | | | | | | +0.33 | | +0.49 | |



| | Major splice | Splicing | 3′ ends | Poly(A) |
| --- | --- | --- | --- | --- |
| | • | • | • | • |
| | • | • | • | • |
| | • | • | • | • |
| | • | • | • | |
| | • | • | • | • |
| Term q | 4.1e−12 | 6.9e−12 | 2.7e−10 | 6.4e−9 |



#### Figure S3. Myeloid–lymphocyte interaction scores covary with transcriptional and RNA-processing programs.

**(A)** Pooled monocyte→T scores correlate inversely with the T-cell MYC footprint ($n = 158$, $\rho = -0.375$, $q = 0.00414$). Dotted links indicate curated priors.

**(B)** The 33 stringent associations span 13 comparison-specific routes and nine TFs. Gray marks combinations outside this set.

**(C)** Lines connect raw and corrected correlations for five RNA-processing genes with paired support.

**(D)** Teal tiles denote membership in four overlapping Reactome terms from the same enrichment analysis. See Figure 1 and Figure S11.

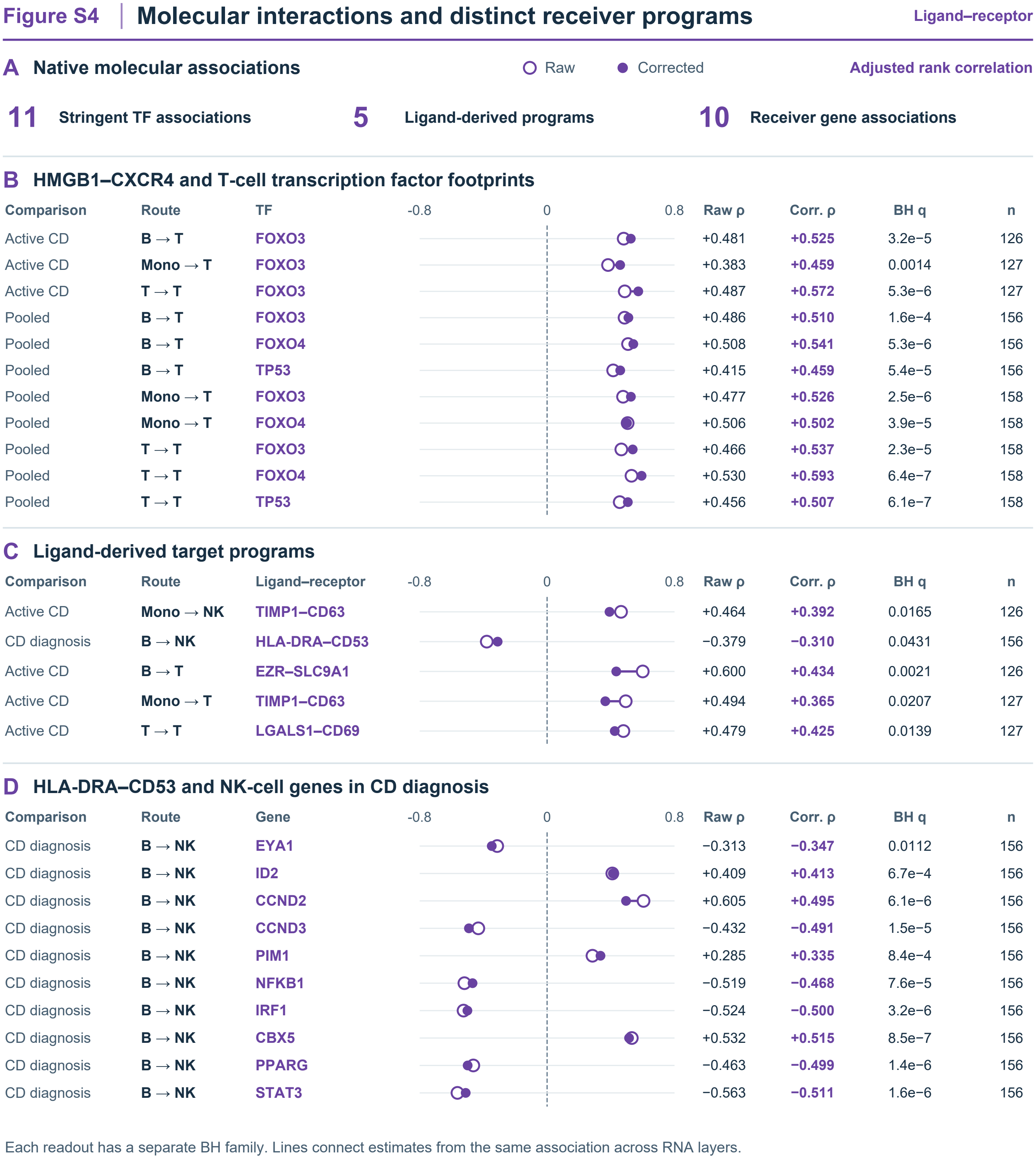

#### Figure S4 | Molecular interactions and distinct receiver programs

**Ligand–receptor**

##### A Native molecular associations

○ Raw ● Corrected

**Adjusted rank correlation**

**11** Stringent TF associations

**5** Ligand-derived programs

**10** Receiver gene associations

##### B HMGB1–CXCR4 and T-cell transcription factor footprints

| Comparison | Route | TF | -0.8 0 0.8 | Raw ρ | Corr. ρ | BH q | n |
|---|---|---|---|---|---|---|---|
| Active CD | **B → T** | **FOXO3** | | +0.481 | **+0.525** | 3.2e−5 | 126 |
| Active CD | **Mono → T** | **FOXO3** | | +0.383 | **+0.459** | 0.0014 | 127 |
| Active CD | **T → T** | **FOXO3** | | +0.487 | **+0.572** | 5.3e−6 | 127 |
| Pooled | **B → T** | **FOXO3** | | +0.486 | **+0.510** | 1.6e−4 | 156 |
| Pooled | **B → T** | **FOXO4** | | +0.508 | **+0.541** | 5.3e−6 | 156 |
| Pooled | **B → T** | **TP53** | | +0.415 | **+0.459** | 5.4e−5 | 156 |
| Pooled | **Mono → T** | **FOXO3** | | +0.477 | **+0.526** | 2.5e−6 | 158 |
| Pooled | **Mono → T** | **FOXO4** | | +0.506 | **+0.502** | 3.9e−5 | 158 |
| Pooled | **T → T** | **FOXO3** | | +0.466 | **+0.537** | 2.3e−5 | 158 |
| Pooled | **T → T** | **FOXO4** | | +0.530 | **+0.593** | 6.4e−7 | 158 |
| Pooled | **T → T** | **TP53** | | +0.456 | **+0.507** | 6.1e−7 | 158 |

##### C Ligand-derived target programs

| Comparison | Route | Ligand–receptor | -0.8 0 0.8 | Raw ρ | Corr. ρ | BH q | n |
|---|---|---|---|---|---|---|---|
| Active CD | **Mono → NK** | **TIMP1–CD63** | | +0.464 | **+0.392** | 0.0165 | 126 |
| CD diagnosis | **B → NK** | **HLA-DRA–CD53** | | −0.379 | **−0.310** | 0.0431 | 156 |
| Active CD | **B → T** | **EZR–SLC9A1** | | +0.600 | **+0.434** | 0.0021 | 126 |
| Active CD | **Mono → T** | **TIMP1–CD63** | | +0.494 | **+0.365** | 0.0207 | 127 |
| Active CD | **T → T** | **LGALS1–CD69** | | +0.479 | **+0.425** | 0.0139 | 127 |

##### D HLA-DRA–CD53 and NK-cell genes in CD diagnosis

| Comparison | Route | Gene | -0.8 0 0.8 | Raw ρ | Corr. ρ | BH q | n |
|---|---|---|---|---|---|---|---|
| CD diagnosis | **B → NK** | **EYA1** | | −0.313 | **−0.347** | 0.0112 | 156 |
| CD diagnosis | **B → NK** | **ID2** | | +0.409 | **+0.413** | 6.7e−4 | 156 |
| CD diagnosis | **B → NK** | **CCND2** | | +0.605 | **+0.495** | 6.1e−6 | 156 |
| CD diagnosis | **B → NK** | **CCND3** | | −0.432 | **−0.491** | 1.5e−5 | 156 |
| CD diagnosis | **B → NK** | **PIM1** | | +0.285 | **+0.335** | 8.4e−4 | 156 |
| CD diagnosis | **B → NK** | **NFKB1** | | −0.519 | **−0.468** | 7.6e−5 | 156 |
| CD diagnosis | **B → NK** | **IRF1** | | −0.524 | **−0.500** | 3.2e−6 | 156 |
| CD diagnosis | **B → NK** | **CBX5** | | +0.532 | **+0.515** | 8.5e−7 | 156 |
| CD diagnosis | **B → NK** | **PPARG** | | −0.463 | **−0.499** | 1.4e−6 | 156 |
| CD diagnosis | **B → NK** | **STAT3** | | −0.563 | **−0.511** | 1.6e−6 | 156 |

Each readout has a separate BH family. Lines connect estimates from the same association across RNA layers.

**Figure S4. Molecular interaction scores associate with distinct receiver transcriptional programs.**

**(A)** Native molecular analyses assessed TF footprints, target programs and receiver genes separately.

**(B)** Eleven stringent HMGB1–CXCR4 associations involve FOXO3 in CD inflammation and FOXO3, FOXO4 or TP53 in pooled exposure.

**(C)** Five ligand-derived target programs have paired support across the CD diagnostic and inflammation comparisons.

**(D)** All ten supported B→NK HLA-DRA–CD53 receiver genes in the CD diagnostic comparison ($n = 156$). Lines connect raw (open) and corrected (filled) correlations. Margins show eligible $n$ and corrected $q$. See Figures 2 and 4.

#### Figure S5 | Recognition, adhesion and inflammatory sensing in IBD

**Ligand–receptor**

##### A 36 selected molecular contexts · 277 eligible comparisons

**Standardized effect** −2 to +2

● Full-family BH q ≤ 0.05

□ BH in both layers, same sign

▨ Untested

##### B Standardized effects

| | | | Diagnosis | | Activity | | Active disease on treatment | | | |
|---|---|---|---|---|---|---|---|---|---|---|
| **Theme** | **Ligand–receptor** | **Cell pair** | **UC** | **CD** | **UC** | **CD** | **αTNF** | **Vedo** | **Uste** | **Pool** |
| **Glycan** | **ST6GAL1–CD22** | Mono → B | **+1.18** ● | **+1.41** ● | −0.41 | +0.26 | −0.05 | −0.66 | +0.22 | −0.12 |
| | **ST6GAL1–CD22** | T → B | **+0.91** ● | **+1.00** ● | +0.22 | **+0.58** ● | +0.17 | +0.21 | +0.88 | +0.42 |
| **Recruitment** | **CCL5–CCR3** | T/NK f. → Mono | **−1.64** ● | **−1.27** ● | +0.04 | −0.19 | −0.41 | ▨ | +0.72 | −0.17 |
| | **HMGB1–CXCR4** | Mono → B | +0.27 | +0.10 | +0.38 | **+0.75** ● | **+0.95** ● | +0.87 | +0.24 | **+0.72** ● |
| | **HMGB1–CXCR4** | Mono → NK | +0.09 | −0.05 | +0.18 | **+0.78** ● | **+0.86** ● | +0.55 | +0.14 | **+0.63** ● |
| | **HMGB1–CXCR4** | Mono → T/NK f. | −0.17 | +0.10 | +0.30 | **+0.90** ● | **+1.04** ● | ▨ | +0.67 | **+0.88** ● |
| | **HMGB1–CXCR4** | Mono → T | +0.21 | +0.05 | +0.18 | **+0.74** ● | **+0.85** ● | +0.71 | +0.09 | **+0.66** ● |
| **Adhesion** | **ADAM17–ITGA5** | Mono → NK | **−0.93** ● | −0.51 | −0.64 | −0.39 | **−1.06** ● | −1.18 | +0.15 | **−0.58** ● |
| | **ADAM17–ITGA5** | Mono → T | **−1.05** ● | −0.58 | −0.64 | −0.30 | **−1.00** ● | −0.69 | +0.45 | −0.39 |
| | **ADAM28–ITGA4** | Mono → Myel. f. | **+1.71** ● | **+0.85** ● | +0.20 | −0.03 | −0.09 | ▨ | +0.20 | +0.06 |
| | **ADAM28–ITGA4** | Mono → T/NK f. | **+1.48** ● | **+1.04** ● | −0.21 | −0.18 | −0.16 | ▨ | −0.02 | −0.14 |
| | **COL6A3–ITGB1** | B → T/NK f. | **−0.74** ● | **−0.69** ● | +0.06 | **−0.82** ● | −0.53 | ▨ | −0.45 | **−0.57** ● |
| | **COL6A3–ITGB1** | B → T | **−0.64** ● | −0.41 | −0.39 | **−0.73** ● | −0.64 | **−1.18** ● | −0.42 | **−0.66** ● |
| | **COL6A3–ITGB1** | T → T | **−0.62** ● | −0.50 | −0.55 | **−0.71** ● | −0.60 | **−1.19** ● | −0.50 | **−0.65** ● |
| | **ICAM1–ITGAX** | Mono → Myel. f. | **−2.01** ● | **−1.15** ● | +0.27 | +0.42 | +0.31 | ▨ | +0.68 | +0.31 |
| | **ICAM1–ITGB2** | Mono → Mono | **−1.34** ● | **−0.94** ● | +0.30 | +0.12 | −0.05 | −0.56 | +0.55 | +0.04 |
| | **ICAM1–ITGB2** | Mono → Myel. f. | **−1.85** ● | **−1.22** ● | +0.16 | +0.46 | +0.47 | ▨ | +0.48 | +0.37 |
| | **ICAM3–ITGAL** | T → T | −0.09 | −0.07 | +0.08 | +0.37 | −0.33 | −0.30 | **+1.40** ● | +0.06 |
| | **ICAM3–ITGB2** | T → Mono | −0.37 | −0.46 | +0.23 | +0.27 | −0.23 | −0.23 | **+1.34** ● | +0.08 |
| | **NAMPT–ITGA5** | T/NK f. → Mono | **−1.23** ● | **−1.50** ● | −0.18 | +0.52 | +0.13 | ▨ | +0.15 | +0.20 |
| | **NAMPT–ITGA5** | T → Mono | **−1.33** ● | **−1.46** ● | −0.23 | +0.37 | −0.20 | −0.15 | +0.52 | +0.04 |
| | **SPON2–ITGA5** | NK → Mono | **−1.09** ● | **−1.11** ● | +0.31 | +0.05 | −0.19 | −0.04 | +0.59 | +0.10 |
| | **TGFBI–ITGA5** | Mono → Mono | **−1.81** ● | **−1.47** ● | −0.04 | −0.05 | −0.48 | +0.41 | +0.35 | −0.09 |
| | **TIMP2–ITGB1** | B → NK | +0.47 | −0.01 | −0.12 | −0.30 | ▨ | −0.34 | **−1.12** ● | −0.43 |
| | **VCAN–ITGB1** | B → T | **+0.59** ● | **+0.82** ● | −0.50 | +0.16 | −0.29 | −0.70 | +0.01 | −0.21 |
| | **VCAN–ITGB1** | Mono → T | **+1.34** ● | **+0.74** ● | +0.18 | −0.10 | −0.34 | +0.02 | +0.02 | −0.16 |
| **Innate** | **HMGB1–THBD** | Mono → Mono | **−0.57** ● | −0.28 | ▨ | **+0.72** ● | +0.58 | +0.51 | +0.90 | **+0.58** ● |
| | **S100A12–CD36** | Mono → Mono | +0.43 | +0.08 | **+0.93** ● | −0.25 | +0.38 | +0.19 | −0.54 | +0.20 |
| | **S100A8–CD36** | Mono → Mono | +0.11 | −0.21 | **+1.02** ● | −0.19 | +0.47 | +0.23 | −0.31 | +0.34 |
| | **S100A8–CD69** | Mono → T | **−0.64** ● | **−0.73** ● | +0.83 | +0.36 | **+1.04** ● | +0.35 | −0.17 | **+0.70** ● |
| | **S100A8–TLR4** | Mono → Mono | +0.09 | −0.34 | **+1.02** ● | −0.09 | +0.62 | +0.43 | −0.51 | +0.36 |
| **Cytokine** | **IL15–IL2RB** | B → NK | +0.46 | +0.15 | −0.41 | **−0.70** ● | −0.44 | −0.85 | −0.22 | −0.41 |
| | **IL15–IL2RB** | Mono → NK | +0.49 | +0.56 | −0.19 | **−0.93** ● | −0.50 | −1.04 | −0.55 | **−0.58** ● |
| | **IL15–IL2RB** | Mono → T/NK f. | **+0.88** ● | +0.30 | +0.79 | **−0.88** ● | −0.66 | ▨ | −0.09 | −0.45 |
| | **IL16–KCNA3** | NK → T | +0.31 | +0.42 | −0.45 | **−0.55** ● | −0.45 | **−1.28** ● | −0.21 | **−0.57** ● |
| **Protein-state** | **A2M–LRP1** | T → Mono | **−1.13** ● | **−0.87** ● | −0.50 | −0.43 | −0.54 | **−1.18** ● | −0.18 | **−0.58** ● |

Myel. f. and T/NK f. denote broad families. αTNF = anti-TNF Vedo = vedolizumab Uste = ustekinumab

**Figure S5. Recognition, adhesion and inflammatory sensing across the molecular interactome.**

**(A)** Descriptive themes group 36 molecular contexts by recognition, recruitment, adhesion, innate sensing, cytokines and protein state.

**(B)** Adjusted effects for all available comparisons of these selected contexts. Hatching indicates unavailable tests. Dots and outlines retain the original full-family and paired-support criteria. These expression scores cannot resolve intact receptor complexes, ligand binding or activation. See Figures 2, 4 and 5.

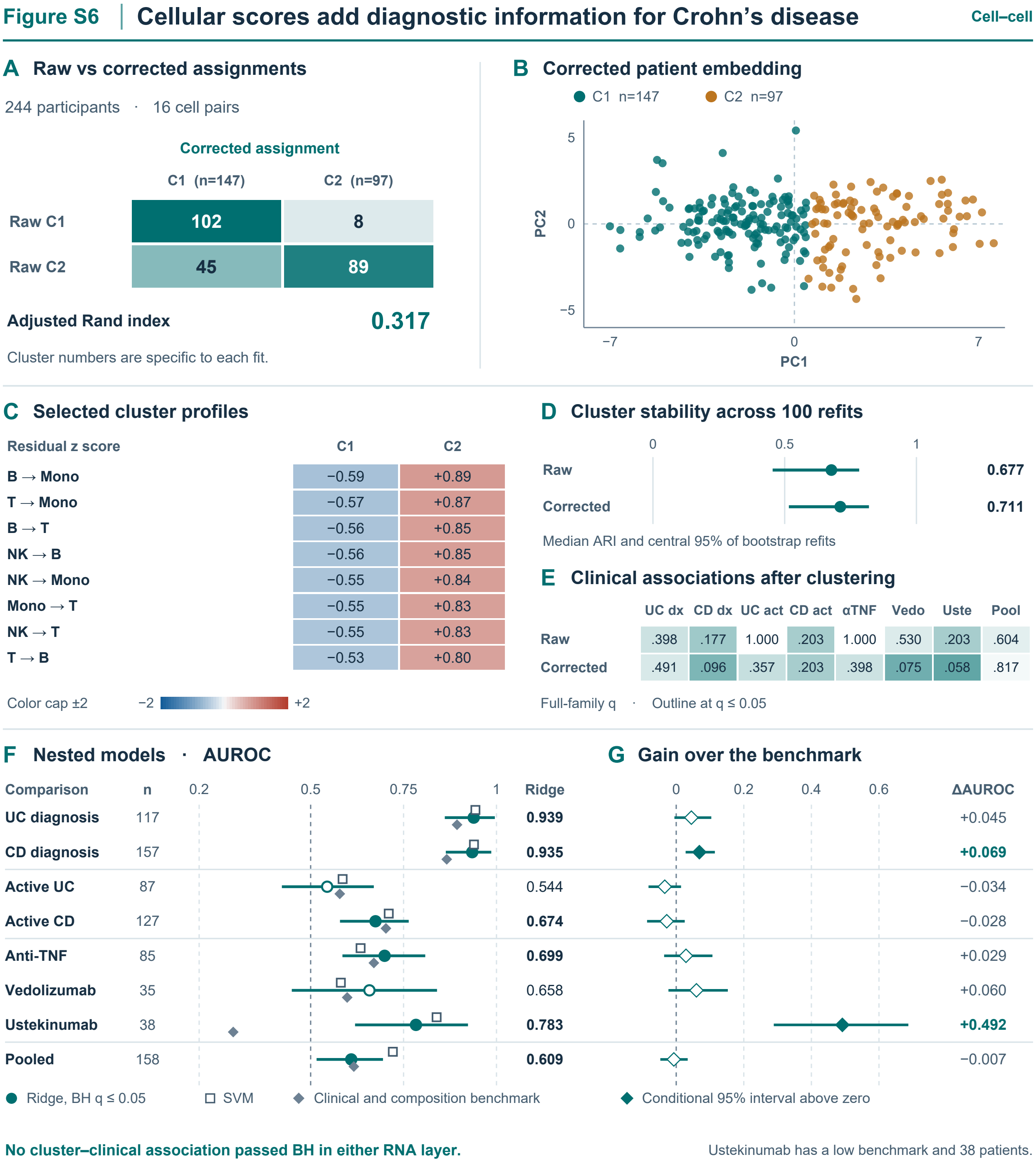


#### Figure S6. Cellular interaction profiles improve discrimination of Crohn’s disease from controls beyond demographics and immune composition.

**(A and B)** Raw and corrected cluster membership and corrected principal components for 244 participants across 16 cellular routes. Each point represents one participant. Silhouette selection favored two clusters (147 and 97 participants).

**(C)** Mean residual z scores for eight routes, capped at ±2.

**(D)** Median adjusted Rand index (ARI) and 2.5th–97.5th percentiles across 100 bootstrap refits. Raw–corrected ARI = 0.317.

**(E)** No cluster association met the BH threshold.

**(F and G)** Nested AUROC and ridge gains for eight contrasts. Conditional 95% intervals for gains were above zero for CD diagnosis and ustekinumab. See Tables S8 and S9.

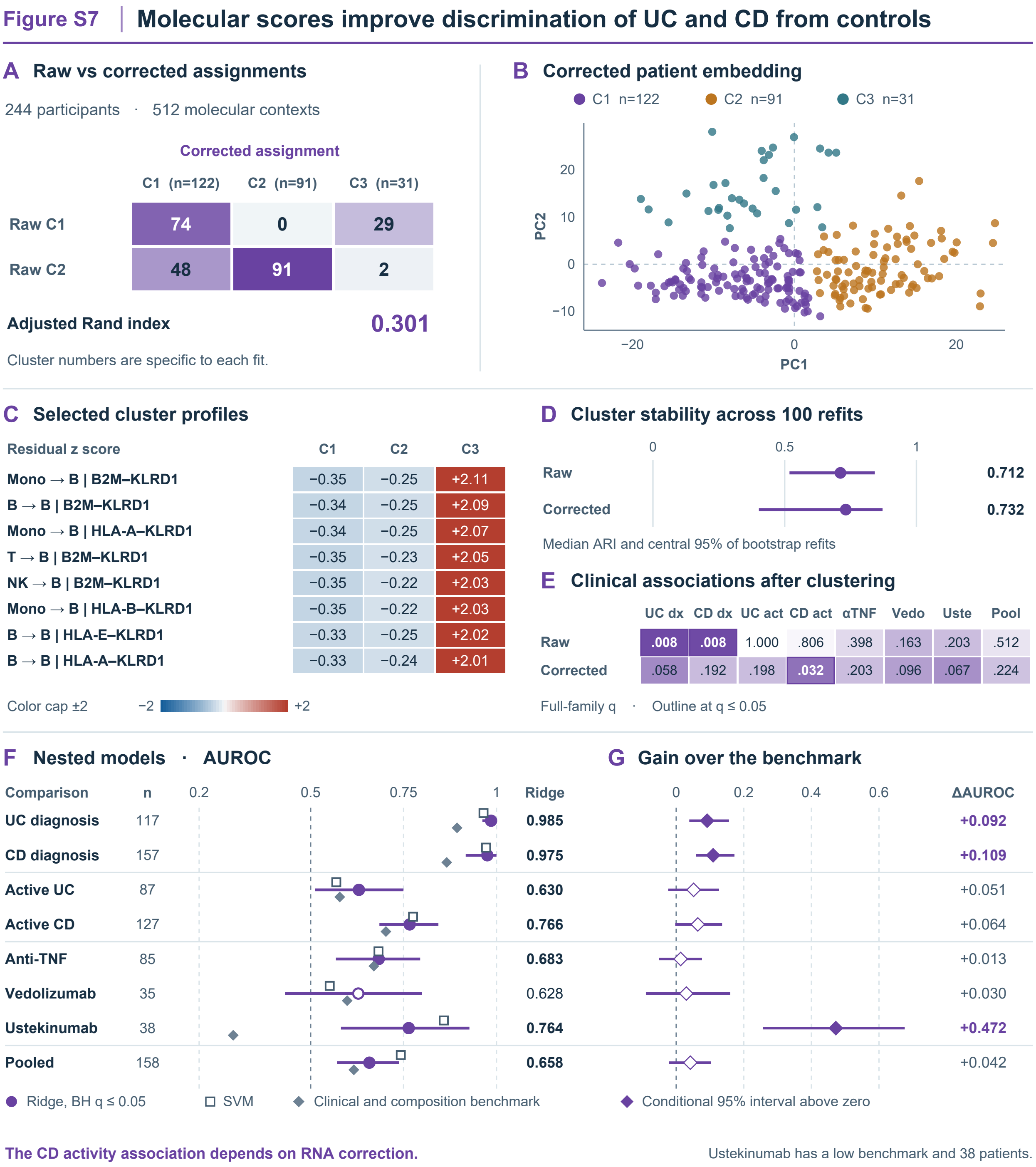


**Figure S7. Molecular interaction profiles improve discrimination of UC and CD from controls beyond demographics and immune composition.**

**(A and B)** Raw and corrected cluster membership and corrected principal components for 244 participants across 512 molecular contexts. Corrected clusters contained 122, 91 and 31 participants.

**(C)** Mean residual profiles for eight selected features.

**(D)** Stability across 100 bootstrap refits as in Figure S6D. Raw–corrected ARI = 0.301.

**(E)** CD inflammation was associated with corrected clusters ($q = 0.032$) but not raw clusters ($q = 0.806$). Diagnostic associations varied with RNA processing.

**(F and G)** Nested AUROC and ridge gains. Conditional 95% gain intervals were above zero for UC and CD diagnosis and ustekinumab. See Tables S8 and S9.

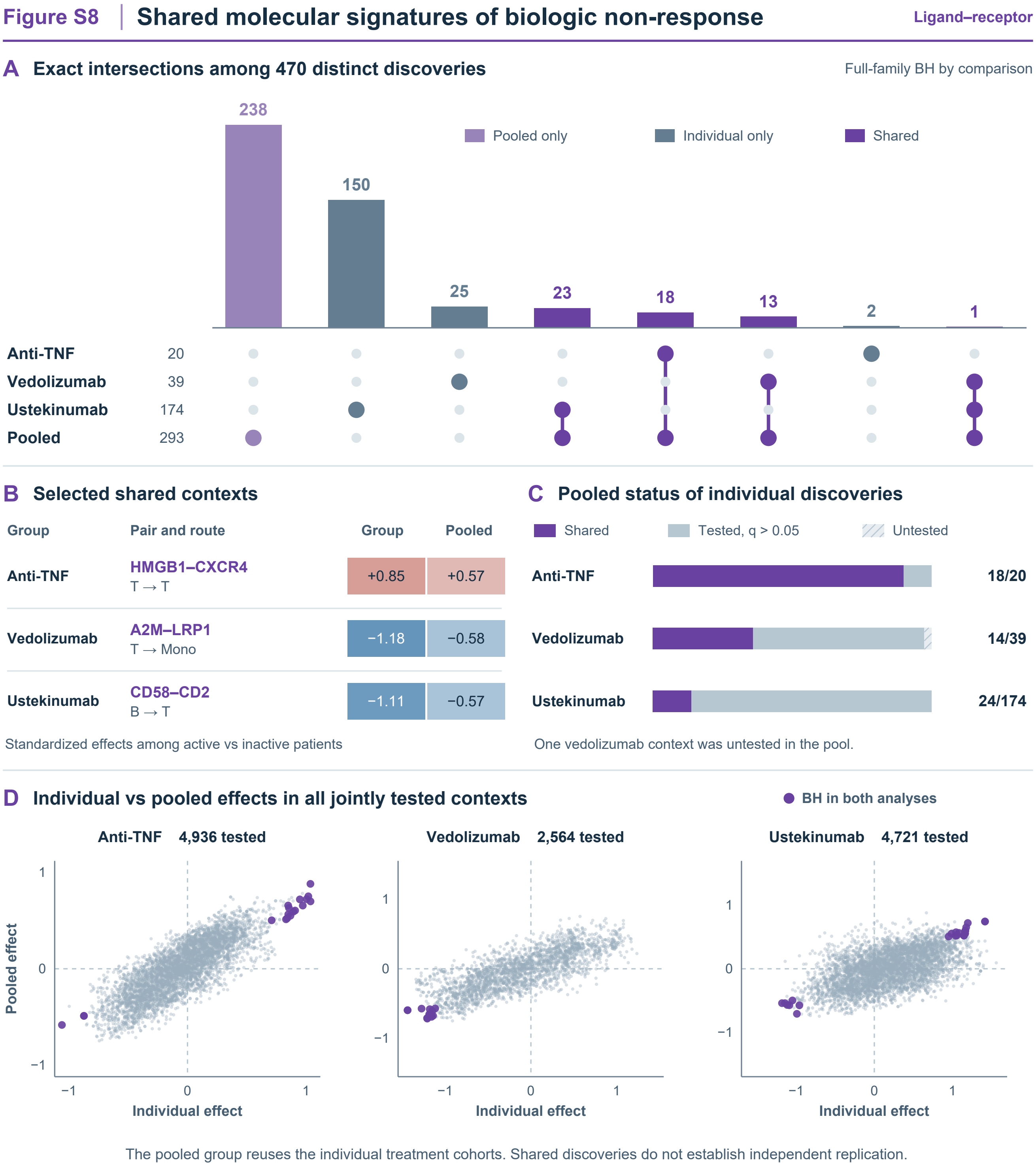



**Figure S8. Shared and treatment-associated molecular signatures of biologic non-response.**

**(A)** Mutually exclusive intersections of 470 molecular contexts significant in at least one exposure comparison. Dots mark membership.

**(B)** Three examples illustrate concordant effects in individual and pooled groups.

**(C)** Pooled discoveries included 18/20 anti-TNF, 14/39 vedolizumab and 24/174 ustekinumab discoveries. Hatching marks one unavailable pooled test.

**(D)** Individual versus pooled effects for 4,936, 2,564 and 4,721 jointly tested contexts, respectively. Purple marks significance in both. Pooled analyses reuse participants and cannot establish independent replication. See Figure 5.

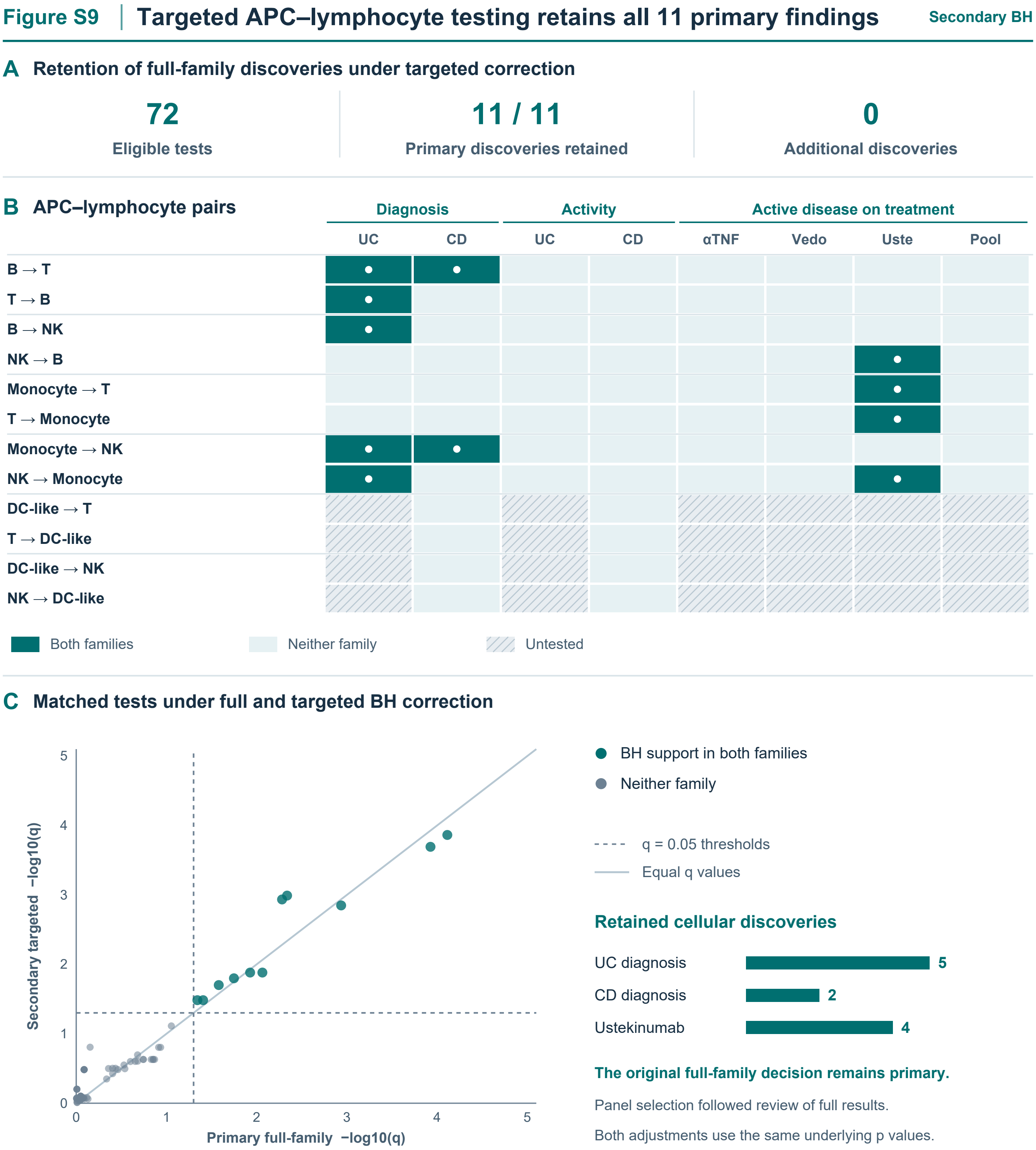


#### Figure S9. Targeted APC–lymphocyte analysis retains all 11 primary discoveries within the cellular panel.

**(A)** Secondary BH adjustment retained all 11 primary discoveries in the antigen-presenting cell (APC)–lymphocyte panel.

**(B)** Twelve routes across eight comparisons. Teal indicates significance in both families, pale tiles indicate neither and hatching marks unavailable tests.

**(C)** Paired $-\log_{10}(q)$ values for the same tests. Reference lines mark $q = 0.05$ and equality. Targeted adjustment added no corrected discoveries. The panel was defined after the primary results were reviewed. See Table S10.

#### Figure S10 | Targeted cytokine testing retains 33 of 34 primary findings

**Secondary BH**

##### A Retention of full-family discoveries under targeted correction

| 392 | 33 / 34 | 0 |
| --- | --- | --- |
| Eligible tests | Primary discoveries retained | Additional discoveries |

##### B Coverage of externally defined cytokine pairs

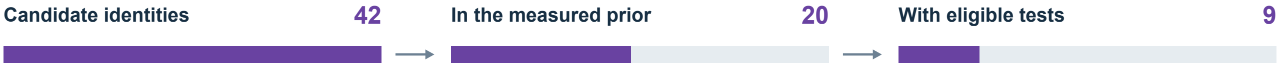



##### C Eligible cell contexts

| | Diagnosis | | Activity | | Active disease on treatment | | | |
| --- | --- | --- | --- | --- | --- | --- | --- | --- |
| | UC | CD | UC | CD | αTNF | Vedo | Uste | Pool |
| IFNG–IFNGR1 | 2 | 0 | 5 | 0 | 3 | 0 | 4 | 1 |
| IFNG–IFNGR2 | 1 | 0 | 3 | 0 | 1 | 0 | 4 | 0 |
| IL18–IL18R1 | 1 | 4 | 1 | 4 | 1 | 1 | 0 | 0 |
| IL18–IL18RAP | 1 | 1 | 1 | 1 | 0 | 1 | 0 | 0 |
| IL1B–IL1R2 | 12 | 6 | 12 | 6 | 2 | 12 | 5 | 2 |
| IL1B–IL1RAP | 36 | 33 | 36 | 25 | 27 | 16 | 16 | 26 |
| IL6–IL6ST | 0 | 0 | 0 | 0 | 0 | 0 | 1 | 0 |
| TNF–TNFRSF1A | 1 | 2 | 0 | 1 | 1 | 1 | 0 | 0 |
| TNF–TNFRSF1B | 6 | 10 | 6 | 14 | 6 | 4 | 20 | 6 |

Numbers show eligible contexts. Zero indicates that no eligible test was available.

##### D Matched tests under full and targeted BH correction

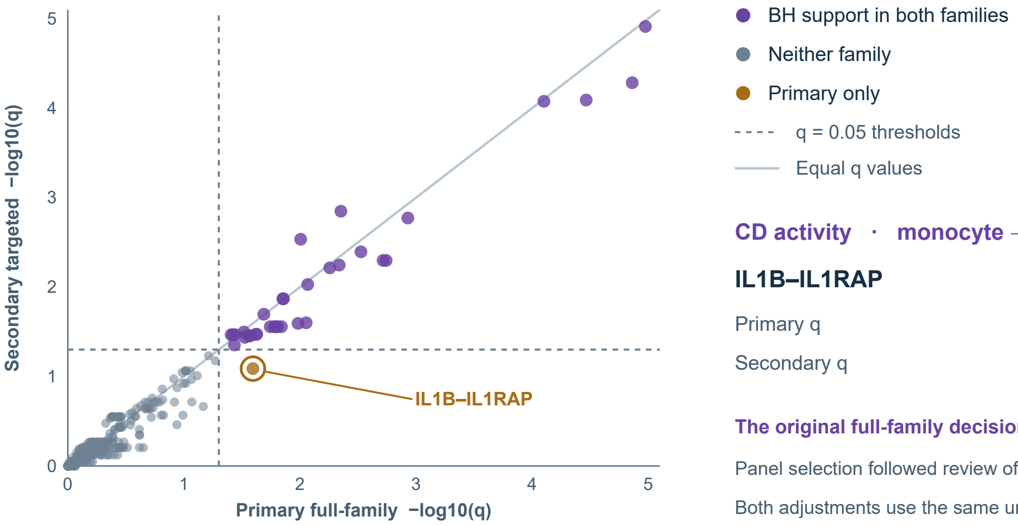



**CD activity · monocyte → B**

**IL1B–IL1RAP**

| | |
| --- | --- |
| Primary q | **0.02542** |
| Secondary q | **0.08158** |

**The original full-family decision remains primary.**

Panel selection followed review of full results.

Both adjustments use the same underlying p values.

**Figure S10. Targeted cytokine analysis retains 33 of 34 primary discoveries within the molecular panel.**

**(A)** Secondary BH adjustment retained 33 of 34 primary discoveries and added none.

**(B)** Of 42 candidate ligand–receptor identities, 20 were in the measured prior and nine had eligible tests.

**(C)** Eligible sender–receiver context counts for each tested identity. Zero indicates no eligible test.

**(D)** Full and targeted $-\log_{10}(q)$ values. The amber point marks monocyte→B IL1B–IL1RAP in CD inflammation (primary $q = 0.02542$, targeted $q = 0.08158$). Full-family inference remains primary. See Table S11.

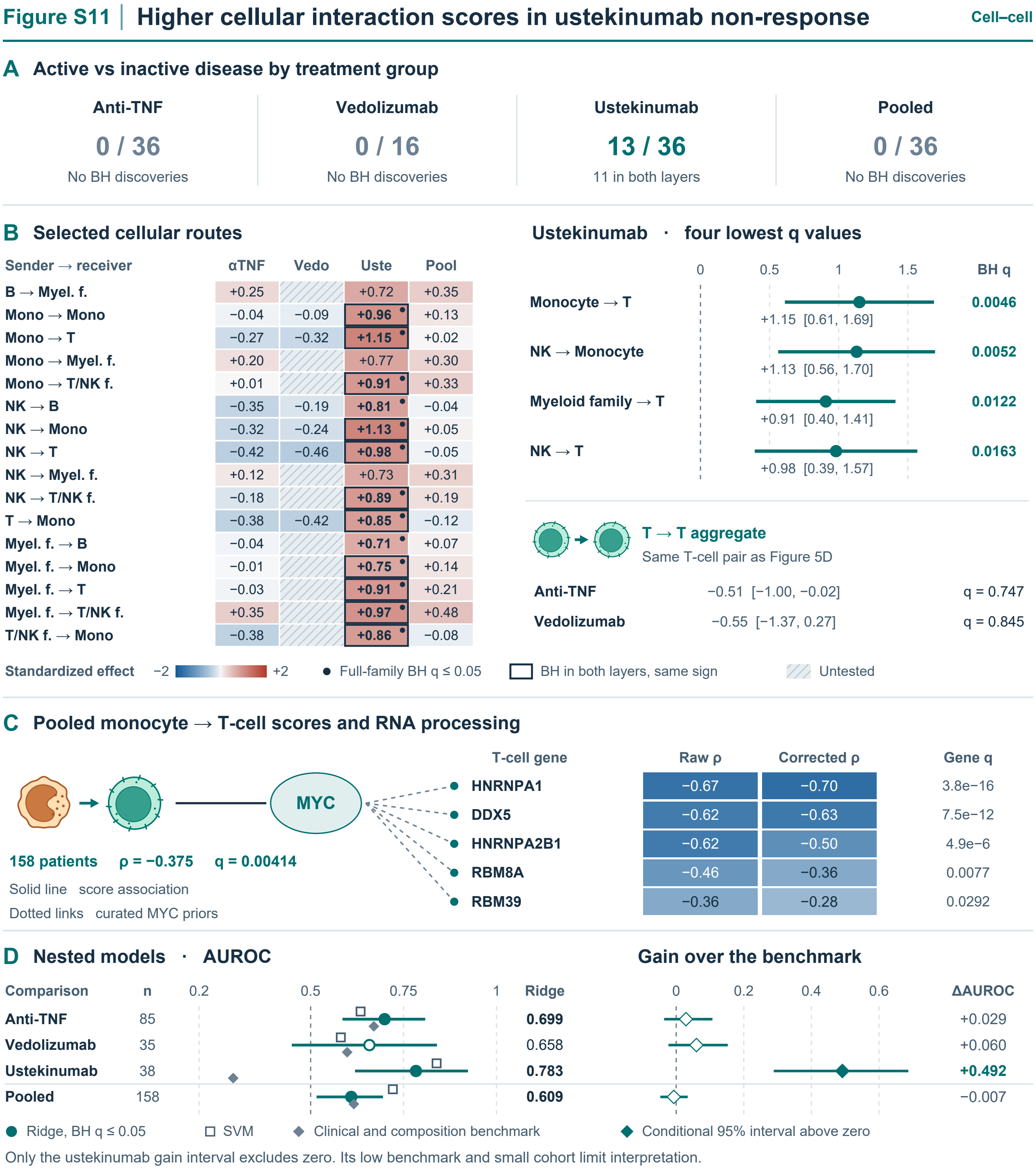



#### Figure S11. Elevated cellular interaction scores accompany ustekinumab non-response.

**(A)** During ustekinumab exposure, 13 of 36 routes had higher scores in inflamed participants. Eleven retained paired support. No other exposure group had a cellular discovery.

**(B)** Heatmap of 16 routes and adjusted effects with HC3 95% confidence intervals for the four lowest ustekinumab q values.

**(C)** Pooled monocyte→T scores covary with MYC and five RNA-processing genes ($n = 158$). Dotted MYC–gene links indicate priors. Gene q values test score–gene associations.

**(D)** Only ustekinumab had a conditional ridge gain interval above zero among treatment contrasts. The small cohort ($n = 38$) and low benchmark AUROC limit interpretation. See Figures S3 and S6.

#### Supplementary Table S1 · Participant characteristics

| Characteristic | UC | CD | Non-IBD controls |
| --- | --- | --- | --- |
| Participants | 87 | 127 | 30 |
| Age median [IQR], years | 37 [30.5–45.5] | 33 [24.5–47] | 49 [47–56] |
| Age range, years | 21–77 | 6–79 | 15–66 |
| Female / male | 39 / 48 | 76 / 51 | 15 / 15 |
| Inflamed / noninflamed | 57 / 30 | 72 / 55 | 0 / 30 |
| Anti-TNF exposure | 32 | 53 | 0 |
| Vedolizumab exposure | 20 | 15 | 0 |
| Ustekinumab exposure | 6 | 32 | 0 |

Characteristics summarize the authoritative 244-participant analysis metadata. Age was recorded in years, and sex was encoded F/M. Interquartile limits use the 25th and 75th percentiles. The exposure rows describe the recorded categories and are not complete treatment histories. The 30 controls were coded noninflamed, but control inclusion in diagnostic comparisons did not require an inflammation label. Actual hypothesis-level sample sizes are reported in the complete test tables.

#### Supplementary Table S2 · Clinical comparison directions and cohort sizes

| Contrast | Numerator | n | Denominator | n | Additional terms |
| --- | --- | --- | --- | --- | --- |
| CD vs control | CD | 127 | Control | 30 | None |
| UC vs control | UC | 87 | Control | 30 | None |
| CD inflammation | Inflamed | 72 | Noninflamed | 55 | None |
| UC inflammation | Inflamed | 57 | Noninflamed | 30 | None |
| Anti-TNF proxy | Inflamed | 49 | Noninflamed | 36 | Diagnosis |
| Vedolizumab proxy | Inflamed | 26 | Noninflamed | 9 | Diagnosis |
| Ustekinumab proxy | Noninflamed | 18 | Inflamed | 20 | Diagnosis |
| Pooled biologics | Inflamed | 95 | Noninflamed | 63 | Diagnosis + drug |

The numerator and denominator define the stored coefficient sign. Native models include age and sex, add diagnosis in individual drug strata, and add diagnosis and biologic class in the pooled stratum. Current downstream models additionally adjust population composition and, for coupling, receiver activation and clinical labels as specified in the current main Methods. Values are candidate cohort sizes. Eligible patients vary by population and hypothesis.

#### Supplementary Table S3 · Direct cellular score associations

| Comparison | Tested | Corrected BH | Paired | Higher disease or inflamed |
| --- | --- | --- | --- | --- |
| UC diagnosis | 36 | 18 | 14 | 5 |
| CD diagnosis | 49 | 13 | 12 | 2 |
| UC inflammation | 36 | 0 | 0 | 0 |
| CD inflammation | 49 | 2 | 2 | 2 |
| Anti-TNF | 36 | 0 | 0 | 0 |
| Vedolizumab | 16 | 0 | 0 | 0 |
| Ustekinumab | 36 | 13 | 11 | 13 |
| Pooled biologics | 36 | 0 | 0 | 0 |

Discoveries require corrected BH $q \leq 0.05$. Paired means same-direction BH support in raw and corrected expression. Higher refers to disease versus control or inflamed versus noninflamed, with ustekinumab reversed for display. Counts refer to cellular routes.

#### Supplementary Table S4 · Direct molecular context score associations

| Comparison | Tested | Corrected BH | Paired | Higher disease or inflamed |
| --- | --- | --- | --- | --- |
| UC diagnosis | 5,264 | 1,945 | 1,324 | 838 |
| CD diagnosis | 7,553 | 1,787 | 901 | 766 |
| UC inflammation | 5,246 | 3 | 3 | 3 |
| CD inflammation | 7,516 | 768 | 484 | 523 |
| Anti-TNF | 5,074 | 20 | 16 | 15 |
| Vedolizumab | 2,958 | 39 | 13 | 1 |
| Ustekinumab | 5,048 | 174 | 143 | 159 |
| Pooled biologics | 5,147 | 293 | 160 | 123 |

Discoveries require corrected BH $q \leq 0.05$. Paired means same-direction BH support in raw and corrected expression. Higher refers to disease versus control or inflamed versus noninflamed, with ustekinumab reversed for display. Counts refer to sender/receiver-specific molecular contexts, not unique identities or identity-level FDR.

#### Supplementary Table S5 · Native joint evidence yields

| Comparison and direction | Cell-cell routes | LR identities |
| --- | --- | --- |
| CD / control | 26 / 16 | 48 / 14 |
| UC / control | 6 / 0 | 38 / 0 |
| CD inflamed / noninflamed | 35 / 0 | 61 / 0 |
| UC inflamed / noninflamed | 0 / 0 | 0 / 0 |
| Anti-TNF inflamed / noninflamed | 0 / 0 | 0 / 0 |
| Vedolizumab inflamed / noninflamed | 0 / 0 | 0 / 0 |
| Ustekinumab inflamed / noninflamed | 25 / 0 | 13 / 0 |
| Pooled biologic inflamed / noninflamed | 13 / 0 | 15 / 0 |

Counts refer to the gene, target and activity joint screen in Methods, not interaction-level FDR. Slashes separate the directions listed in the first column. Ustekinumab is displayed with inflamed first, reversing the stored contrast order. Both directions remain available. Cohorts overlap, and yields depend on coverage and receiver-target eligibility. Zero denotes no qualifying candidate rather than absent communication.

#### Supplementary Table S6 · Complete family downstream evidence in direct molecular discoveries

| Exposure | Direct contexts | TF links corrected | TF links paired | TF links stringent | Gene links paired |
| --- | --- | --- | --- | --- | --- |
| Anti-TNF | 20 | 15 | 1 | 0 | 1 |
| Vedolizumab | 39 | 0 | 0 | 0 | 0 |
| Ustekinumab | 174 | 0 | 0 | 0 | 0 |
| Pooled | 293 | 1356 | 806 | 65 | 669 |

Counts restrict display summaries to primary direct BH discoveries, but all eligible contexts entered the downstream families. TF counts are distinct context–TF links across resources, rather than resource-specific test rows. Stringent support adds both resources and paired quality models. These are separate analysis families and not study-wide error control.

#### Supplementary Table S7 · Primary and secondary molecular downstream support

| Exposure | Outcome | Primary paired | Secondary corrected | Secondary raw | Secondary paired |
| --- | --- | --- | --- | --- | --- |
| Anti-TNF | TF | 1 | 60 | 41 | 19 |
| Anti-TNF | Gene | 1 | 49 | 63 | 16 |
| Anti-TNF | Program | 0 | 2 | 2 | 0 |
| Anti-TNF | Module | 0 | 7 | 15 | 5 |
| Vedolizumab | TF | 0 | 275 | 496 | 210 |
| Vedolizumab | Gene | 0 | 277 | 422 | 191 |
| Vedolizumab | Program | 0 | 4 | 12 | 3 |
| Vedolizumab | Module | 0 | 57 | 89 | 52 |
| Ustekinumab | TF | 0 | 1 | 0 | 0 |
| Ustekinumab | Gene | 0 | 8 | 6 | 2 |
| Ustekinumab | Program | 0 | 0 | 2 | 0 |
| Ustekinumab | Module | 0 | 15 | 4 | 2 |
| Pooled | TF | 806 | 4850 | 5372 | 3802 |
| Pooled | Gene | 669 | 3910 | 4325 | 2866 |
| Pooled | Program | 14 | 71 | 108 | 55 |
| Pooled | Module | 233 | 522 | 563 | 432 |

Counts summarize the original corrected direct molecular discoveries after complete-family downstream BH. Paired support requires raw and corrected $q \leq 0.05$ with matching direction in the same resource. Context–TF counts collapse resource duplicates after evaluating this rule. The primary counts and Supplementary Table S6 remain unchanged. Source Data 19 includes complete tests, coverage, patient eligibility and gained/lost support. Model intersections do not provide independent validation or a new study-wide FDR guarantee.

#### Supplementary Table S8 · Clinical prediction in corrected expression

| Comparison | n | Cell AUROC | Cell q | LR AUROC | LR q |
| --- | --- | --- | --- | --- | --- |
| UC diagnosis | 117 | 0.939 | 0.0015 | 0.985 | 0.0015 |
| CD diagnosis | 157 | 0.935 | 0.0015 | 0.975 | 0.0015 |
| UC inflammation | 87 | 0.544 | 0.1750 | 0.630 | 0.0300 |
| CD inflammation | 127 | 0.674 | 0.0032 | 0.766 | 0.0015 |
| Anti-TNF | 85 | 0.699 | 0.0059 | 0.683 | 0.0076 |
| Vedolizumab | 35 | 0.658 | 0.0658 | 0.628 | 0.0909 |
| Ustekinumab | 38 | 0.783 | 0.0064 | 0.764 | 0.0053 |
| Pooled biologics | 158 | 0.609 | 0.0271 | 0.658 | 0.0040 |

AUROC was calculated from averaged held-out predictions. BH $q$ values test overall combined-model predictability rather than incremental value. Drug strata compare inflammation groups. Source Data 14 contains raw-expression, SVM, reference, interval and fold results.

#### Supplementary Table S9 · Unsupervised patient structure and stability

| Space | Layer | k | Silhouette | Bootstrap ARI | Raw corrected ARI |
| --- | --- | --- | --- | --- | --- |
| Cellular | corrected | 2 | 0.394 | 0.711 | 0.317 |
| Cellular | raw | 2 | 0.445 | 0.677 | 0.317 |
| Molecular | corrected | 3 | 0.175 | 0.732 | 0.301 |
| Molecular | raw | 2 | 0.204 | 0.712 | 0.301 |

All fits include 244 patients. Bootstrap ARI repeats preprocessing, fitting and cluster-number selection. Raw–corrected ARI measures within-cohort agreement between expression layers rather than independent replication.

#### Supplementary Table S10 · Targeted cellular yield comparison

| Comparison | Full family significant / tested | Panel tested | Panel full BH | Panel targeted BH | Both layers targeted BH |
| --- | --- | --- | --- | --- | --- |
| UC diagnosis | 18 / 36 | 8 | 5 | 5 | 2 |
| CD diagnosis | 13 / 49 | 12 | 2 | 2 | 2 |
| UC inflammation | 0 / 36 | 8 | 0 | 0 | 0 |
| CD inflammation | 2 / 49 | 12 | 0 | 0 | 0 |
| Anti-TNF proxy | 0 / 36 | 8 | 0 | 0 | 0 |
| Vedolizumab proxy | 0 / 16 | 8 | 0 | 0 | 0 |
| Ustekinumab proxy | 13 / 36 | 8 | 4 | 4 | 3 |
| Pooled biologic proxy | 0 / 36 | 8 | 0 | 0 | 0 |

Counts refer to directed cell-cell routes in ambient-corrected expression. Full family reports all eligible routes. The next columns compare BH procedures among the same fixed panel members. Both layers requires targeted BH$\leq 0.05$ in raw and corrected data with matching direction. The full-family counts outside the panel remain unchanged. Treatment rows use inflammation-based proxies. No targeted cellular gains or losses occurred in corrected expression.

#### Supplementary Table S11 · Targeted molecular yield comparison

| Comparison | Full family significant / tested | Panel tested | Panel full BH | Panel targeted BH | Both layers targeted BH |
| --- | --- | --- | --- | --- | --- |
| UC diagnosis | 1945 / 5264 | 60 | 17 | 17 | 1 |
| CD diagnosis | 1787 / 7553 | 56 | 14 | 14 | 6 |
| UC inflammation | 3 / 5246 | 64 | 0 | 0 | 0 |
| CD inflammation | 768 / 7516 | 51 | 1 | 0 | 0 |
| Anti-TNF proxy | 20 / 5074 | 41 | 0 | 0 | 0 |
| Vedolizumab proxy | 39 / 2958 | 35 | 0 | 0 | 0 |
| Ustekinumab proxy | 174 / 5048 | 50 | 0 | 0 | 0 |
| Pooled biologic proxy | 293 / 5147 | 35 | 2 | 2 | 0 |

Counts refer to sender–receiver–ligand–receptor contexts in ambient-corrected expression. Panel full BH and panel targeted BH refer to the same eligible panel tests. Both layers requires same-direction targeted BH support in raw and corrected data. CD inflammation lost one panel discovery. No corrected molecular gains occurred. Counts of all full-family discoveries include contexts outside this panel and remain the primary results.

### Supplementary Table S12 · Key resources table

| Reagent or resource | Source | Identifier |
| --- | --- | --- |
| Accuspin tubes | Sigma-Aldrich | A2055 |
| Ficoll | GE Healthcare | 14-1440-03 |
| Recovery Cell Culture Freezing Medium | Gibco | 12648010 |
| Human Single-Cell Multiplexing Kit | BD Biosciences | 633781 |
| Rhapsody Cartridge | BD Biosciences | 633733 |
| Rhapsody WTA Amplification Kit | BD Biosciences | 633801 |
| Human reference genome | BD Rhapsody workflow | GRCh38-PhiX-gencodev29 |
| PBMC metadata and source count files | This study | Reconciled physical cell and authoritative patient identifiers |
| MultiNicheNet | Saeys laboratory | multinichenetr 2.1.0. Original scripts and scoring function hash retained in Source Data 9. |
| NicheNet human priors | Saeys laboratory | Exact filenames and SHA256 values in Source Data 20 Frozen_resource_identifiers.csv. |
| NicheNet | Saeys laboratory | nichenetr 2.2.1.1 |
| DecontX | celda package | celda 1.26.0 |
| Reference annotation | SingleR and celldex resources | Cached Monaco and Blueprint/ENCODE reference models |
| Seurat | Satija laboratory | 5.5.0 |
| R | R Foundation | 4.5.3 |
| DoRothEA A/B targets | Garcia-Alonso et al., OmniPath | Frozen high-confidence TF–target snapshot. Exact file SHA256 in Source Data 20. |
| Signed signaling prior | OmniPath | Frozen signed interactions, query and SHA256 retained. Exact file SHA256 in Source Data 20. |
| Consensus LR annotation | LIANA consensus resource | Frozen pair and complex-component annotations. Exact file SHA256 in Source Data 20. |
| Patient-level machine learning | scikit-learn, this study | scikit-learn 1.9.1, nested validation and clustering code, frozen source manifests |
| CollecTRI | Müller-Dott et al., OmniPath | Frozen signed regulon snapshot. Exact file SHA256 in Source Data 20. |
| Reactome | Reactome | Frozen pathway membership snapshot. Exact file SHA256 in Source Data 20. |
| Joint receiver and tensor models | This study | Source Data 12, protocol, split, code and fitted outputs |
| RNA cohort visualization | uwot, scran, irlba | uwot 0.2.4, scran 1.38.1, irlba 2.3.7, Source Data 9 UMAP addendum |
| SCVI–Harmony cohort visualization | Supplied SCVI_50 reduction, harmony and uwot | Harmony 2.0.5 and uwot 0.2.4. Fifty latent dimensions, Batch adjustment and seed 20261024. Source Data 9 SCVI–Harmony addendum. |
| Native DE and pseudobulk tools | Bioconductor | muscat 1.24 and edgeR 4.8.2. Per-run R session records in Source Data 9. |
| Direct clinical Python environment | Recorded analysis runtime | Python 3.12.14, numpy 2.5.3, pandas 3.0.6, scipy 1.18.1 and statsmodels 0.15.0. |
| Native downstream Python environment | Recorded analysis runtime | Python 3.12.14, numpy 2.5.4, pandas 2.3.3, scipy 1.18.1 and scikit-learn 1.9.1. |
| Complete-family therapy runtime | Recorded analysis runtime | Python 3.12.14, numpy 2.3.5 and pandas 3.0.1. SciPy patch version was not recorded in that runtime manifest. |
| Final analysis and family registry | This study | Source Data 20, Supplementary Tables S1, S13 and S14. Code available on GitHub. |

Catalog identifiers follow the source protocol. Computational resource snapshots, versions and hashes accompany the archives. Baseline-only genetic resources remain documented in the historical archive.

#### Supplementary Table S13 · Model specification registry

| Analysis | Outcome and predictor | Adjustment | Eligibility and scope |
| --- | --- | --- | --- |
| Direct cellular | Route score ~ clinical group | Age and sex. Diagnosis in drug strata. Drug class in pooled exposure. No composition terms. | ≥10 cells per endpoint, ≥20 patients, ≥5 per arm, full rank, ≥5 residual df. OLS/HC3. |
| Direct molecular | Exact context score ~ clinical group | Same direct adjustment as cellular space. Complete eligible contexts. | Same coverage and design rules. Both spaces tested separately. |
| Native MultiNicheNet | Patient/population summed counts ~ group | Age, sex, diagnosis in drug strata and drug class in pooled exposure. | edgeR through muscat. Both directions. Gene BH and custom joint evidence, not pair-level FDR. |
| Native downstream | Ranked receiver outcome ~ ranked route or context score | Age, sex, variable diagnosis/inflammation, 12 composition ratios and activation. Pooled adds drug. | 110 cellular comparison-routes and 631 molecular comparison-contexts. Native-selected follow-up. |
| Primary therapy downstream | Ranked receiver outcome ~ ranked molecular score | Age, sex, diagnosis, inflammation, 12 composition ratios and activation. Pooled adds drug. | All eligible direct molecular contexts, without direct BH or native selection. |
| TF quality models | Same TF coupling outcome and predictor | Original nuisance terms plus log(1+receiver cell number) and log(1+pseudobulk library size). | Separate quality-model BH. Required for the primary stringent TF tier. |
| Receiver clinical change | Standardized unranked receiver outcome ~ group | Age, sex and 12 composition ratios. Diagnosis in drug strata. Drug in pooled exposure. | Independent clinical contrast, not interaction–outcome coupling. New therapy signs: inflamed minus noninflamed. |
| Secondary therapy downstream | Same ranked molecular coupling outcomes | Replace 12 ratios with B/Monocyte, T/Monocyte and NK/Monocyte log ratios, with 0.5 pseudocount. Other terms retained. | Secondary after diagnostic review. Same family sizes and patient coverage. No new quality-model run. |
| Supervised models | Clinical label from interaction and covariate blocks | Age, sex, 12 composition ratios. Diagnosis in drug strata and drug in pooled exposure. | Training-only feature construction. Nested ridge primary. SVM and interaction-only descriptive. |
| Unsupervised models | Separate PCA/k-means by space and RNA layer | Residualize scores on age, sex and 12 composition ratios before clustering. | 244 patients. No clinical labels in fitting. Clinical associations tested afterward. |

Models operate on patient-level observations. Cellular routes and molecular contexts retain separate measurements and hypotheses. Every composition ratio is log[(category count+0.5)/(Monocyte count+0.5)]. The models do not include capture as a covariate. Direct clinical models do not adjust for composition. The full Methods define nonestimable-test handling and evidence tiers.

#### Supplementary Table S14 · BH family registry

| Analysis | Family boundary | Included hypotheses | Interpretation |
| --- | --- | --- | --- |
| Direct clinical | Comparison × space × RNA layer | 16 corrected primary and 16 raw families. All eligible routes or exact contexts. | Pretest eligibility failures excluded. Constant scores retained with $p=1$. |
| Native gene DE | Comparison × directional contrast | All tested genes across admitted populations. | Strict joint flags combine gene, activity and target criteria. They are not pair-level FDR. |
| Native downstream | Space × outcome class, across comparisons and both layers | TF resources enter together. Quality models separate. Cellular classes: TF, gene, module and enrichment. Molecular additionally includes programs. | Planned nonestimable rows contribute $p=1$ but display missing q. Native candidate selection remains uncorrected by downstream BH. |
| Primary therapy coupling | Comparison × outcome class × RNA layer | Complete molecular families. TF resources combined. Quality families separate. | No clinical-significance entry filter. Planned nonestimable hypotheses retained in multiplicity. |
| Receiver clinical tests | Declared clinical outcome class and branch | Separate from score–outcome coupling. Therapy branch separates comparison and layer. | Clinical TF/gene changes are not evidence of coupling to a particular interaction. |
| Secondary therapy coupling | Comparison × outcome class × RNA layer | 32 families: four comparisons × four classes × two layers. Original sizes retained. | Secondary estimates do not replace primary results. Their union is not one FDR-controlled set. |
| Therapy Reactome | Comparison, across eligible terms and association directions | Actual tested target background, terms of 5–500 genes, including zero overlap. | Exploratory enrichment after association testing. Not a new test of curated theme labels. |
| Supervised ridge | All comparisons × spaces × RNA layers | One family of 32 permutation tests. | Overall predictability. Not a test of incremental performance beyond covariates. |
| Cluster associations | All comparisons × spaces × RNA layers | One separate family of 32 label-permutation tests. | Post-clustering clinical association. No validated endotype inference. |
| Targeted panels | Comparison × space × RNA layer within fixed external panel | Secondary BH retains original direct effects and p values. | Does not replace full-family BH or select prediction features. |

Full-family BH with $q \leq 0.05$ remains primary. Families retain their original tested universes. Raw/corrected agreement and cross-resource agreement are stability annotations, not independent replication. Family sizes for the direct, native downstream and primary/secondary therapy branches are provided as machine-readable tables in Source Data 20. A family boundary is an analysis-specific multiplicity definition, not a claim of manuscript-wide error control.

### Historical analyses and provenance

Earlier analyses used different cohorts, feature definitions or testing families. Their archived outputs are distinct from the analyses reported here.

#### Clinical definition provenance

The investigators confirmed active inflammation as fecal calprotectin >150 μg/g together with partial Mayo score ≥2 for UC or Harvey–Bradshaw Index ≥5 for CD. These criteria were confirmed for Inflammation1 across UC/CD and for the biologic nonresponse state. The existing labels were not recalculated. The exact complementary noninflamed/responder rule and assessment interval relative to blood collection were not supplied.

#### Source Data 20 Methods and reproducibility registry

This addendum links the final analytical branches to their preserved inputs, scripts and complete outputs. Model_registry.csv and BH_family_registry.csv summarize estimands and family boundaries. Direct_first_three_family_sizes.csv and Direct_remaining_five_family_sizes.csv retain the original full-family direct summaries. Primary_therapy_BH_family_sizes.csv and Secondary_therapy_BH_family_sizes.csv retain the corresponding complete downstream family audits. Native_downstream_reported_family_sizes.csv records the native follow-up family counts reported by the completed analysis. These files are reporting summaries and do not recompute p or q values.

Cohort_characteristics.csv, Comparison_definitions.csv and Annotation_cell_counts.csv describe the analysis population. Reconstructed_fold_class_counts.csv reconstructs the recorded shuffled split rule for reporting and is checked against the original saved fold memberships. Frozen_resource_identifiers.csv records full SHA256 identifiers for the exact ligand–receptor, ligand–target, regulon, signaling, consensus and Reactome files. The source index retains original version-specific runtime records rather than asserting a single environment for every branch.

#### Original analysis archive index

Source Data 9 contains RNA-only annotations, cell eligibility, native MultiNicheNet results and the cohort UMAP. The original RNA UMAP and the SCVI–Harmony UMAP addenda record analysis-cell membership, coordinates, annotation counts, embedding settings and visualization code. The SCVI–Harmony addendum additionally provides latent-coordinate matching and duplicate-record checks. Source Data 10 contains native-selected downstream networks and evidence flags. Source Data 11 and 12 document earlier clinical and receiver models, retaining their original cohorts and panels. Source Data 13 contains the eight direct patient-level comparisons, complete BH families and native overlap. Source Data 14 contains prediction and clustering results, training-defined features, patient splits, recurrence, bootstrap stability and computational checks. Source Data 15 and its addendum provide figure tables, native-to-direct mappings, regulon and gene-network evidence, patient estimates, diagnostic overlap and display-selection records. Source Data 16 contains the secondary targeted-panel definitions, eligibility audits, complete raw/corrected tests and yield comparisons. Source Data 17 provides the earlier therapy figure tables, Supplementary Figure S8, patient examples, overlap memberships, jointly tested estimates and original significance flags. Source Data 18 contains complete direct-family therapy downstream tests, prior networks, BH families, evidence flags and the preceding main Figures 5 and 6 source tables. Source Data 19 contains the secondary three-ratio model, matched primary estimates, raw/corrected support, retention flags and the revised main Figures 5 and 6 source addendum. Complete patient matrices and scripts remain in the original archives. Supplementary Figures S1–S8 and S11 support primary analyses, while S9–S10 report secondary targeted panels. Previous manuscripts, methods and figure references are preserved separately. The current figure source-data addendum reproduces the displayed benchmark gains, matched cellular effect intervals, raw/corrected cluster memberships and three shared therapy contexts from these saved analyses.

#### Figure selection details

For figure integration, native TF rows were matched to direct tests by exact comparison, sender and receiver, with ligand and receptor additionally required in molecular space. An exact match is an evidence crosswalk, not a refitted downstream test. No BH values were recalculated on displayed rows. Figures distinguish measured score–outcome associations from prior TF–gene annotations. Five genes in the cellular MYC network in Supplementary Figure S11C additionally require paired route–gene support and membership in the same context’s RNA-processing enrichment foreground. Curated ligand–receptor themes are descriptive and are not reported as new pathway-enrichment tests (Source Data 15). Main Figure 2D selects six of ten paired-BH receiver genes from the exact CD-diagnosis HLA-DRA–CD53 B-to-NK context to display contrasting signs. The full ten-gene table is retained. This is a post hoc display selection, not a newly fitted program or a new testing family. Main Figure 3D retains monocyte-to-T E2F4 as a gray, nonstringent entry to distinguish incomplete resource support from an unavailable test. Solid undirected links denote measured score–TF associations. Dotted MYC–gene links denote positive curated DoRothEA priors. Heatmap colors and adjacent q values refer to route–gene association, not to a test of the prior TF–gene edge.

The figures address diagnosis, inflammatory activity and the study's operational biologic nonresponse comparisons. Main Figures 1 and 3 present cellular diagnosis and inflammation, with molecular results shown separately in main Figures 2 and 4. Main Figure 5 presents primary molecular profiles, biological themes and patient examples across four biologic exposure strata. Main Figure 6 presents receiver programs and adjusted HIF1A and SMAD3 associations, with ustekinumab clinical gene differences kept separate from coupling. Cellular therapy findings are shown in Supplementary Figure S11. Raw and corrected partial rank correlations are compared in a shared numeric heatmap for primary and secondary models. Patient plots show ranked, standardized scores and footprints residualized against the saved nuisance design. Display lines and partial correlations reproduce archived fits. All q values retain their original complete-family correction, and the three-ratio model is labeled secondary. Solid links represent measured score–outcome associations and dotted TF–gene links represent prior annotations. All six main and eleven supplementary figures use 174 × 195 mm pages. The PDFs contain vector elements and the SCVI–Harmony UMAP uses a raster layer. Source Data 18 contains complete primary downstream results, and Source Data 19 contains secondary results and current figure-source tables. Panel E of each of Figures 1–4 shows the saved ridge benchmark-gain intervals. Main Figure 3A displays the original UC and CD effect intervals for the two cellular routes, without a disease-by-inflammation test. Supplementary Figure S8B illustrates shared molecular contexts selected after complete-family testing. No BH values were recalculated for these displays.

#### Data access and reporting limits

The Gubatan Lab repository at https://github.com/GubatanLab/IBD-Circulating-Interactome provides analysis code, selected aggregate results and figure sources. The analysis snapshot is commit 5128e7a645ae02aa8aff5f18d0ead7611b3e828b. The revised figures and plotting code are in commit 97af74f3def5c1c542bdc5f4fb764a080abad335. The supplementary tables provided with this preprint correspond to the final manuscript. Source Data numbers refer to internal analysis archives. Participant-level data are not included in the code release. Public dataset accessions and consent-compatible access arrangements remain pending. The repository requires controlled inputs and historical dependencies for full statistical reruns. Recruitment dates, the exact noninflamed/responder rule, assessment timing relative to blood collection, individual anti-TNF agents, treatment duration, concomitant medication history and the original demultiplexing/doublet settings were not available in the analysis records. None was inferred from the results.

The supplied SCVI model was not retrained, and its upstream training settings remain unavailable. These limitations concern reporting and interpretation rather than changes to the preserved analyses.
